# MolDuet: Joint dual-target molecular generation with pocket-specific conformations

**DOI:** 10.64898/2026.12.10.772799

**Authors:** Zhongyu You, Rubo Wang, Xingyu Gao, Peilin Zhao

**Author notes:** These authors contributed equally to this work (Zhongyu You, Rubo Wang).

## Abstract

Compounds acting on two targets can block the compensatory pathways that single-target inhibition leaves open. Three-dimensional generative models can design ligands within individual protein pockets, but dual-target design additionally requires one chemical identity to adopt a potentially different conformation in each pocket. Existing methods either align the pockets, forcing one shared conformation, or model the two conformations separately but yield few valid, stereochemically consistent and geometrically valid molecules. We present MolDuet, a dual-target molecular generator that exchanges molecular context at intermediate decoder depths between two pocket-conditioned branches with separate coordinates. At equal sampling budgets on modelled target pairs, MolDuet raised stereochemical agreement between its two conformations from 12% with FuseDiff to 62%, increased the fraction of valid outputs with geometrically sound poses in both pockets from 7% to 85%, and roughly doubled docking-defined dual hits, each conformation fitting its cognate pocket better than the partner pocket, while 97.05% of attempts yielded valid, novel molecules of comparable drug-likeness. MolDuet thus delivers dual-target molecules that are simultaneously valid, stereochemically consistent, geometrically valid and docked favourably at both targets.

## Introduction

Compensatory pathway reactivation is a common route to resistance. MET amplification, for example, can restore downstream signalling during EGFR inhibition, and the EGFR/HER2 inhibitor lapatinib illustrates the therapeutic relevance of acting on more than one target.[1, 2] Such dual-target ligands have traditionally been built by linking or merging recognition features of known ligands,[3, 4] and generative models can now explore beyond these predefined combinations.[5] Equivariant three-dimensional generators[6] now include pocket-conditioned diffusion and flow models that design ligands directly inside protein pockets,[7–9] but dual-target design poses a constraint that single-target design does not: one molecule, with one chemical identity, must adopt a different conformation in each of two pockets.

Existing dual-target generators meet this constraint only in part. Methods that place the two pockets in a common frame, such as DualDiff and FusedBFN, reuse single-target generators but represent the molecule with one shared conformation.[10, 11] FuseDiff models a shared molecular graph with two target-specific conformations,[12] which meets the constraint in principle. In our equal-budget evaluation of its released model, however, only 43% of attempts were valid molecules, 12% of potentially stereogenic pairs were stereochemically consistent between the two poses, and 7% of valid outputs passed all geometric checks in both pockets. These defects may reflect the difficulty of learning chemistry and geometry jointly for two pockets from dual-target data.

Pretrained single-target generators, trained on large collections of protein–ligand complexes, already encode reliable chemistry and geometry;[13] initializing from one avoids pretraining from scratch. Whether two pocket-conditioned branches can exchange molecular context inside the network, while the coordinates of each pocket remain separate, and whether this exchange should occur at intermediate depths or only at the end of the decoder, has not been tested.

Here we present MolDuet, a dual-target molecular generator that couples two pocket-conditioned branches. MolDuet builds on a pretrained single-target model, which already encodes chemical and geometric priors from large protein–ligand collections, so the pretraining is not repeated. We introduce lightweight interaction adapters that exchange molecular context between the branches, keeping the two coordinate trajectories separate and the chemical identity shared, as Fig. 1 illustrates. On the DualPocket-Modelled panel of 100 modelled target pairs at equal sampling budgets, MolDuet raised stereochemical agreement between its two conformations from 12% to 62%, the share of valid outputs with geometrically valid poses in both pockets from 7% to 85%, and roughly doubled docking-defined dual hits. Candidates satisfying all requirements at once rose from 10 to 710. On the DualPocket-Experimental panel of ten target pairs built from experimental structures, including HAT1/TAS2R46 and TAS2R43/CSR1, generated molecules adapt to both pockets, adopting distinct torsions in each.

**Fig. 1.**
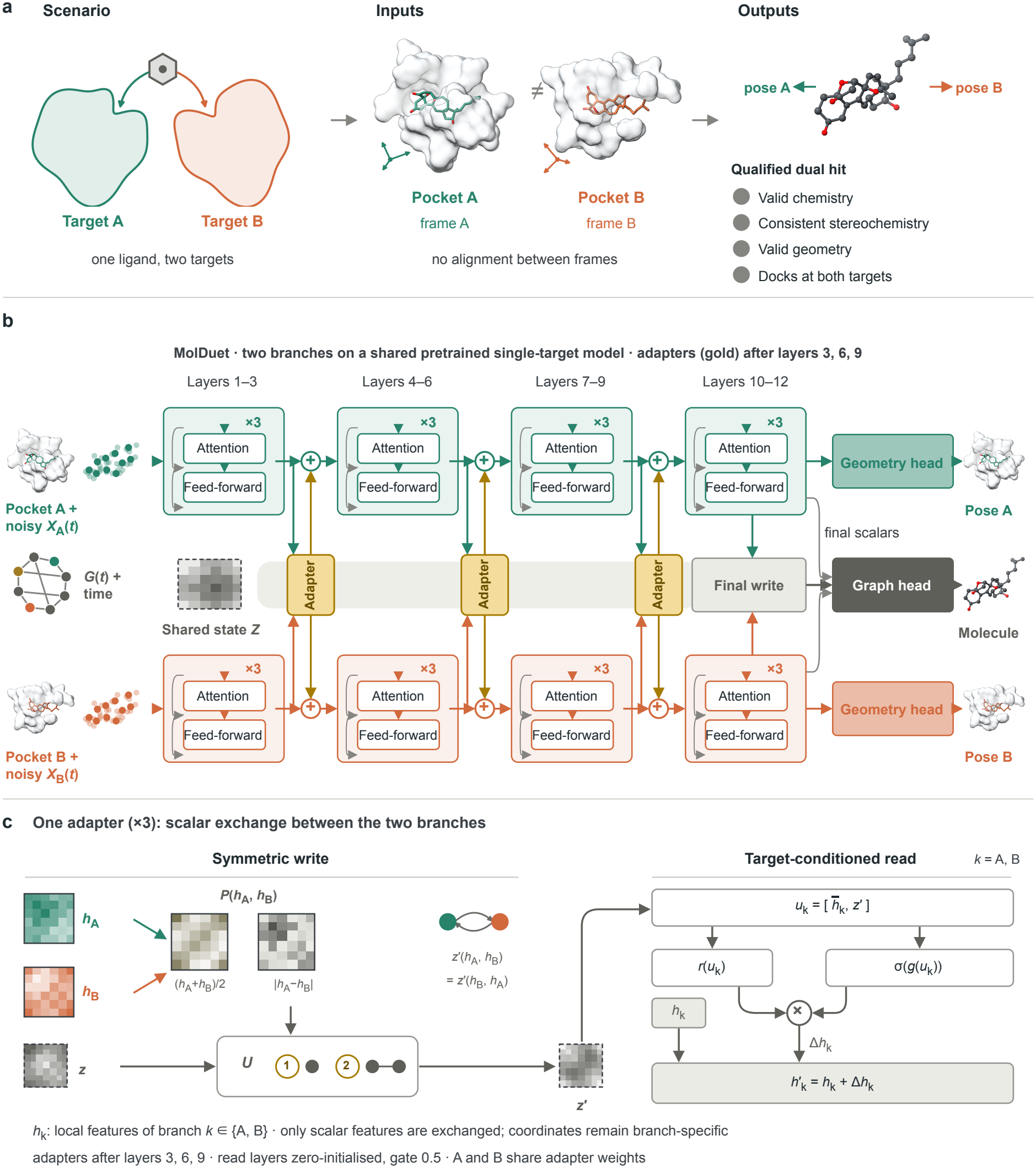
MolDuet couples two pocket-conditioned branches for dual-target molecular generation. a, Task. Scenario: one ligand is to act on two targets. Inputs: the two target pockets, each in its own coordinate frame (axis markers) and without alignment between the frames (pocket renders from a DP-E candidate, UNC119B/KLHDC2, Pair 05). Outputs: one molecule with a pose in each pocket; a qualified dual hit meets four requirements at once. b, Architecture. The pocket-A (green) and pocket-B (orange) branches pass through the same pretrained single-target model. A shared state Z (grey), initialized from the graph G(t) and time, is updated by an adapter (gold) after layers 3, 6 and 9: both branches write into it, and each reads it back and adds the result residually (circled plus). After layer 12, a final write and the final local scalars feed the graph head, which outputs the molecule, while each branch’s geometry head outputs its pose. c, One adapter in detail. Symmetric write: the local features of the two branches are pooled by their mean and absolute difference and, together with the previous state *z*, update the shared node and edge state through *U*, so swapping A and B leaves *z*^′^ unchanged. Target-conditioned read: each branch concatenates its layer-normalized features with *z*^′^, and a read MLP multiplied by a sigmoid gate returns a residual update. Only scalar features are exchanged; coordinates remain branch-specific. Point clouds and matrices are illustrative.

## Results

### MolDuet maintains one stereochemistry per molecule across two pockets

MolDuet couples two pocket-conditioned branches, both initialized from the same pre-trained single-target model, through adapters at intermediate decoder depths; the added adapters account for 7.85% of the backbone’s parameters, as shown in Fig. 1. We evaluated it on two panels of the DualPocket benchmark at equal attempt budgets. The DualPocket-Modelled panel, DP-M, comprises 100 target pairs involving 93 targets, each with at least one target in a sequence component disconnected from the specified training references. The DualPocket-Experimental panel, DP-E, comprises ten target pairs built from experimental holo structures and their reference ligands, with 320 attempts per method. Its endpoints passed the specified identity, sequence and pocket screens, and pairing was fixed independently of generated results. We compared MolDuet with FuseDiff, LaMGen[14] and DualDiff on both panels. DP-E additionally includes a Graph-GA search;[15] Graph-GA was run on DP-E only, so it appears in the DP-E hit-rate and property comparisons in Fig. 5a,b and Supplementary Fig. 7, but not in the DP-M panels of Figs. 2–4.

**Fig. 2.**
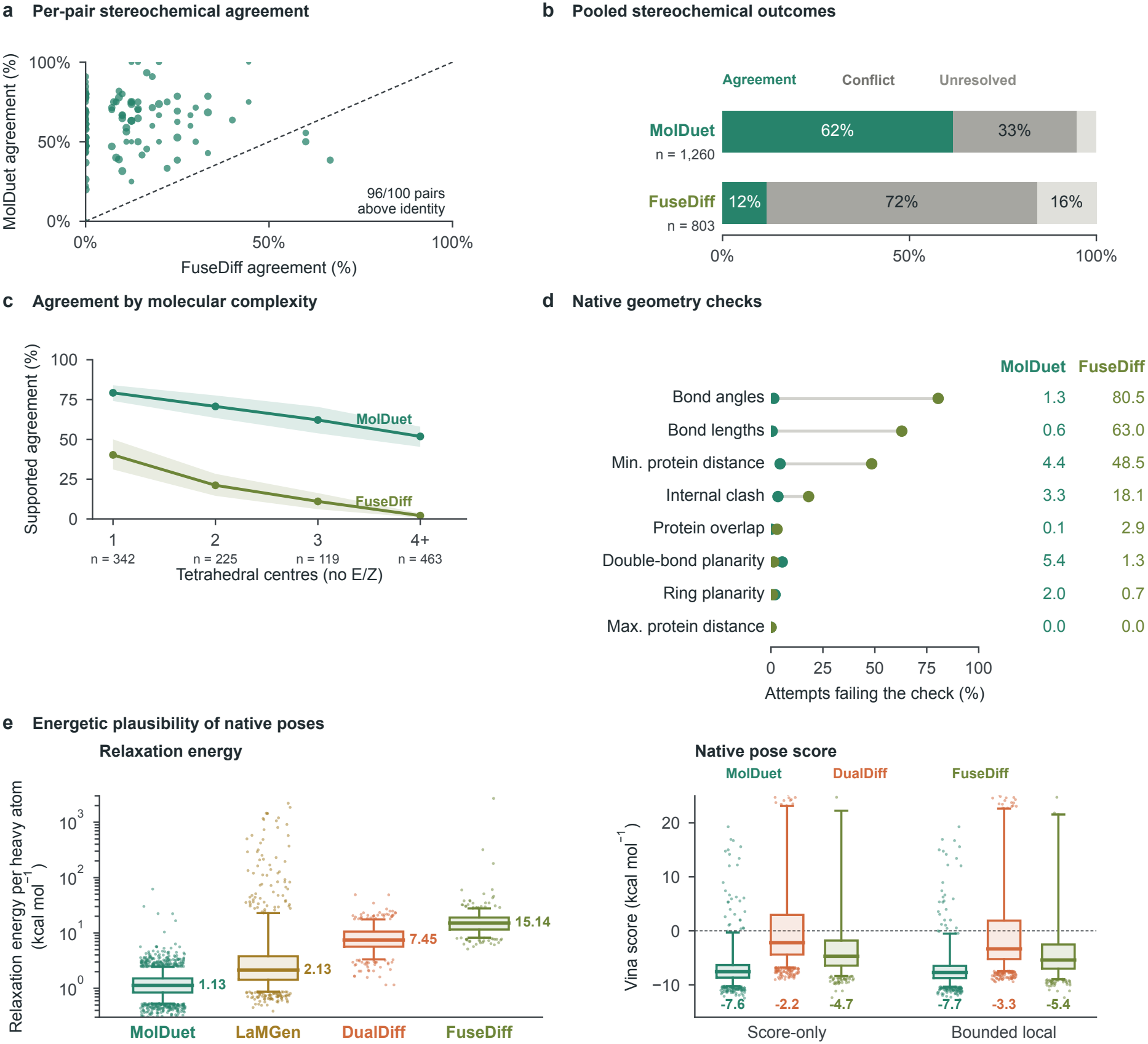
Stereochemical agreement and geometric quality of the two pocket-specific conformations. a, Supported stereochemical agreement per DP-M target pair, plotted as FuseDiff against MolDuet. Each point is one target pair, the dashed line is equality, and point size is proportional to the number of potentially stereogenic MolDuet attempts in that pair. MolDuet lies above the line in 96 of 100 pairs, one pair ties and three fall below. b, Composition of stereochemical outcomes among chemically valid, potentially stereogenic pairs (MolDuet, n = 1,260; FuseDiff, n = 803), split into supported agreement, supported conflict and unresolved; percentages are shares of n. c, Supported agreement by number of mapped tetrahedral centres among pairs without potential E/Z elements. Lines connect the observed stratum rates, bands show 95% bootstrap confidence intervals over target pairs, and n gives the MolDuet stratum size. d, Share of attempts failing each of the eight native-geometry checks on either pose, for MolDuet and FuseDiff. Each check uses the attempts assessable on both sides as its denominator; the columns at right list the two values (%). e, Energetic plausibility of retained DP-M conformers. Left, fixed-parameter MMFF94s local relaxation energy per heavy atom (logarithmic axis; MolDuet, n = 3,776; FuseDiff, 568; LaMGen, 1,670; DualDiff, 732), with medians labelled. Right, Vina score-only and bounded local-minimization scores of the native poses for MolDuet, DualDiff and FuseDiff; each group uses all successful finite paired scores, including positive values (MolDuet, n = 1,833 at both stages), and 343 values above +25 or below −16 kcal mol^−1^ are not displayed. Boxes show the median and interquartile range, whiskers the 5th and 95th percentiles, and points the values beyond the whiskers (all values for groups of at most 120); labels give medians. LaMGen contributes one free conformer per attempt, whereas the other methods contribute both receptor-frame conformers. Only FuseDiff generates two separate conformations and is therefore the only baseline in panels a–d.

**Fig. 3.**
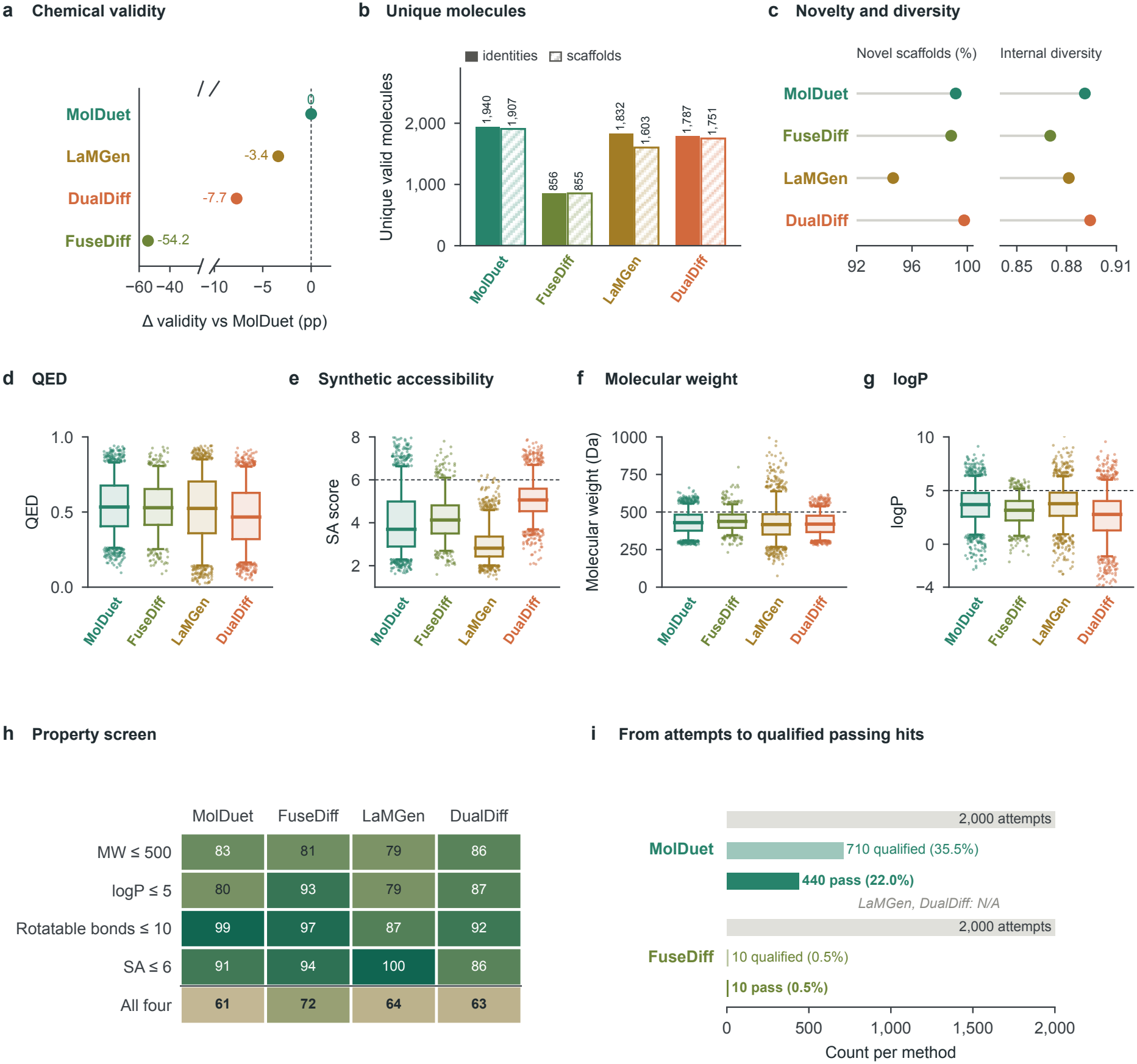
MolDuet designs valid, novel and drug-like molecules. a, Difference from MolDuet in the share of the 2,000 DP-M generation attempts per method that yielded chemically valid molecules (RDKit sanitization, one connected component, no radicals, and agreement with the prescribed atom count where one applies); MolDuet is the zero reference (97.05% valid), and the axis is broken between −20 and −10 percentage points. b, Unique valid molecular graphs (solid bars) and Bemis–Murcko scaffolds (hatched bars) among all chemically valid outputs; labels give the counts. c, Left, share of distinct scaffolds absent from the MolDuet paired-training ligand reference set; right, internal diversity, one minus the mean pairwise Morgan-fingerprint Tanimoto similarity over all valid attempts (radius 2, 2,048 bits, without chirality). d–g, Box plots of QED (higher is better), the synthetic-accessibility score (SA; lower is better), molecular weight and calculated logP among all chemically valid attempts (MolDuet, n = 1,941; FuseDiff, 856; LaMGen, 1,873; DualDiff, 1,787). Boxes show the median and interquartile range, whiskers the 5th and 95th percentiles, and points the values beyond the whiskers (all values for groups of at most 120). Dashed lines mark the screen thresholds (SA ≤ 6, MW ≤ 500, logP ≤ 5). Four molecular-weight and seven logP values outside the plotted range are not displayed. h, Share of chemically valid molecules passing each criterion of the property screen (MW ≤ 500, logP ≤ 5, at most ten rotatable bonds, SA ≤ 6) and all four together. i, Funnel counts from the same 2,000-attempt DP-M generation budget per method to qualified dual hits (deduplicated by target pair and complete molecular identity) and to those that also pass the property screen; grey gives all attempts, light gives qualified hits and solid gives passing hits, and labels give the counts and percentages of the 2,000 attempts. LaMGen and DualDiff are N/A because they generate a single conformer. Graph-GA was run on DP-E only and is therefore not included in these DP-M comparisons.

**Fig. 4.**
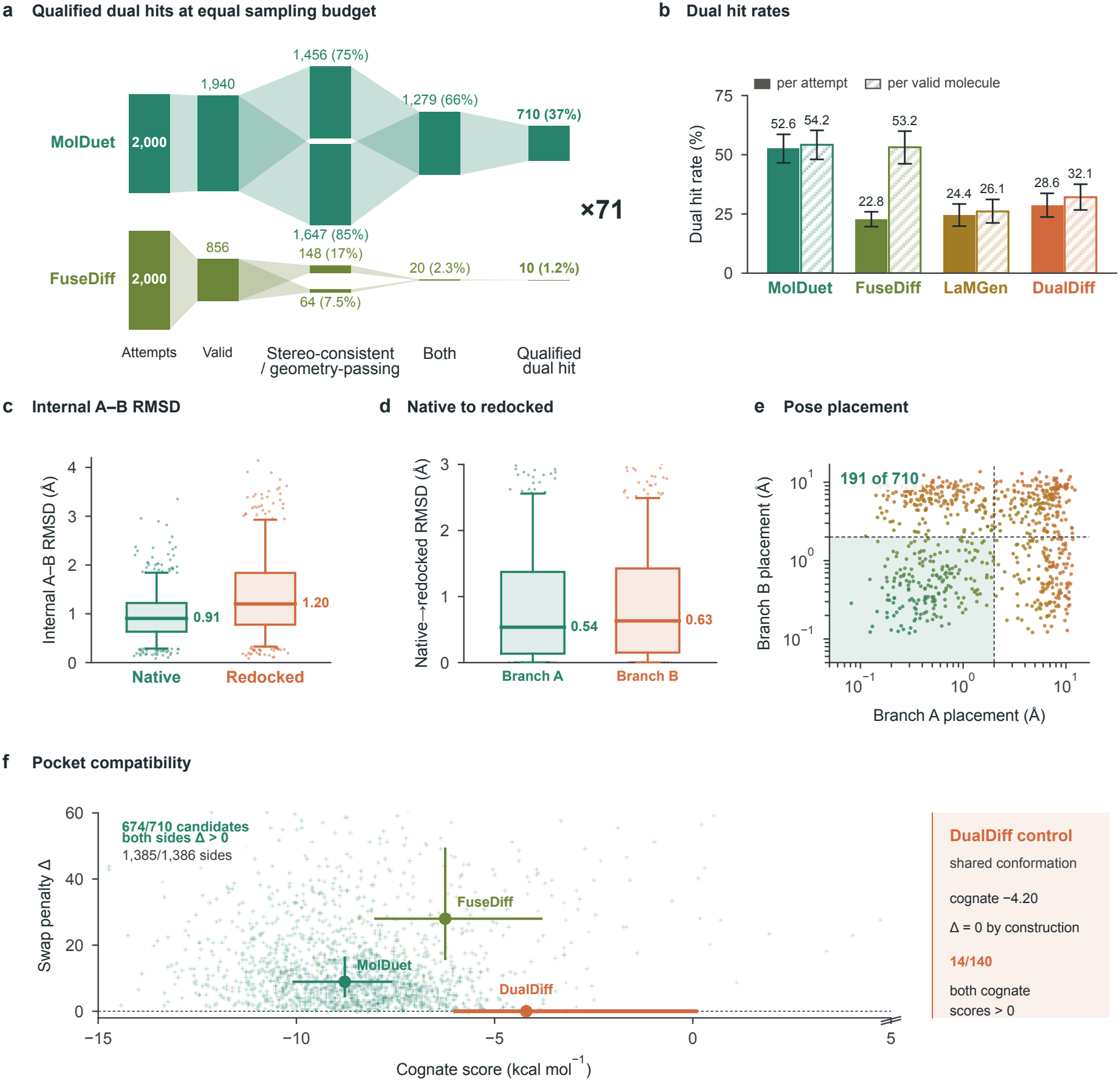
Qualified dual hits rise from 10 to 710 at equal sampling budget, and each conformation is more compatible with its own pocket. a, Funnel from the 2,000 DP-M attempts per method through chemical validity, stereochemical agreement, the eight geometry checks, their conjunction and dual-hit criteria; widths are proportional to counts, and labels give shares of valid candidates. Only FuseDiff yields comparable two-conformation pairs. b, Dual-hit rate per attempt (solid) and per valid molecule (hatched); error bars, 95% bootstrap intervals over target pairs. c, Internally aligned A–B heavy-atom RMSD, computed separately for the native and independently redocked conformations of the 710 qualified dual hits; labels give medians; three values above 4.2 Å are omitted. d, Native-to-redocked internal RMSD for branches A and B; 28 values above 3 Å are not displayed. e, Native-to-redocked placement RMSD of branch A against branch B in the unchanged receptor frame (logarithmic axes); shaded square, both within 2 Å. f, Pocket compatibility. Each point is one side of a candidate: the Vina score of the cognate conformation in its own pocket against the swap penalty Δ after replacing it with the partner conformation. Positive Δ means that the partner conformation scores worse. MolDuet (1,386 sides from 710 candidates) and FuseDiff (300 sides from 150 candidates) are shown as points with median and interquartile range; the cognate-score axis is truncated at 5 kcal mol^−1^ (13 FuseDiff sides beyond it), and Δ values outside −2 to 60 kcal mol^−1^ are clipped (80 above, four below). DualDiff (289 scored sides from 149 candidates) places one conformation in both pockets, so Δ = 0 by construction; only its median and interquartile cognate score are drawn on the zero line, and its callout gives the number of candidates with two scored sides whose cognate scores are both above zero. Fixed-correspondence A–B alignment RMSDs for the MolDuet and FuseDiff cohorts are summarized in Supplementary Table 2a.

**Fig. 5.**
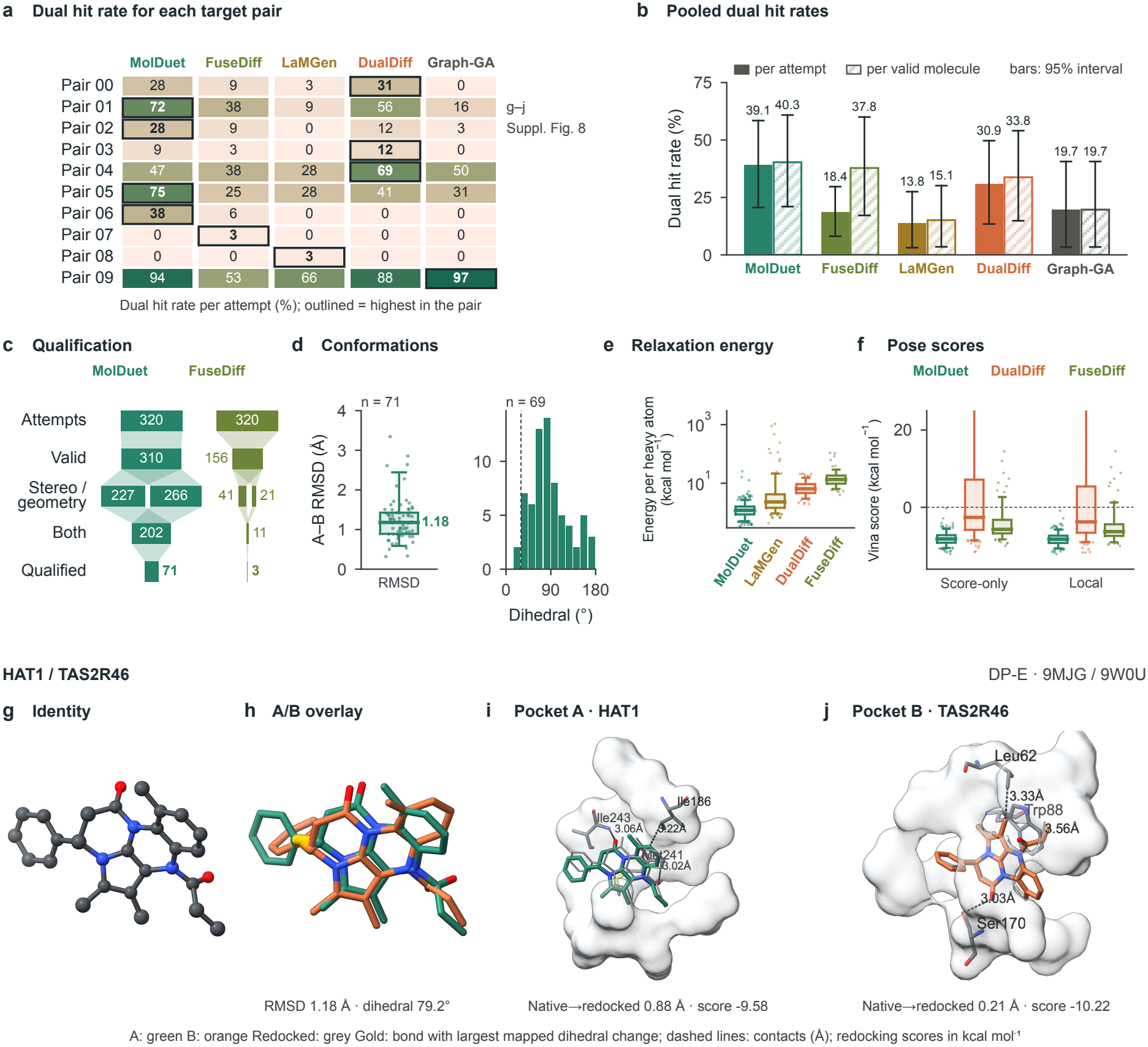
MolDuet transfers to experimentally derived pockets. a, Heat map of the dual-hit rate per attempt (%) for each DP-E target pair (32 attempts per pair); rows, benchmark pair IDs. Highest rates are outlined; case pairs are marked. b, Pooled hit rate per attempt (solid) and per valid molecule (hatched) over ten pairs; error bars, 95% bootstrap intervals over target pairs. For Graph-GA, the 320 selected outputs (32 per pair, from a 512-candidate search) serve as attempts. c, Funnel from 320 DP-E attempts to unique MolDuet and FuseDiff candidates: valid, stereochemically consistent and geometry passing (overlapping, side by side), their conjunction, and qualified dual hits. Widths are proportional to counts. d, Internal A–B heavy-atom RMSD box plot (n = 71 qualified dual hits) and histogram (15^◦^ bins) of the maximum mapped heavy-atom dihedral change (n = 69; dashed line, 30^◦^). e, Box plots of MMFF94s local relaxation energy per heavy atom (log, kcal mol^−1^) among retained conformers. f, Box plots of native-pose Vina score-only and bounded local-minimization scores for MolDuet, DualDiff and FuseDiff (finite scores including positive values; MolDuet, n = 304 at both stages); 53 values outside −16 to +25 kcal mol^−1^ are not displayed. g–j, Renderings of the DP-E HAT1/TAS2R46 case (PDB 9MJG/9W0U): ligand generated for pocket A (g); native conformations superimposed on heavy atoms (h; A green, B orange; gold, largest mapped dihedral change); each native conformation in its pocket (i, j). Pockets show receptor surface within 4 Å (translucent), contact residues as sticks, and the independently redocked pose in grey; dashed lines, geometric contacts with heavy-atom distances (Å). Graph-GA appears only in a and b; c–f require paired conformations or method-generated conformers.

We use four terms. A docking-defined dual hit, or dual hit for short, is a generation attempt in which both target-specific redocking scores are strictly more favourable than the respective reference-ligand scores. The hit rate per attempt divides dual hits by all generation attempts, and the hit rate per valid molecule divides them by the chemically valid attempts. A qualified dual hit is a dual hit whose two poses also have supported stereochemical agreement and pass all eight geometry checks in both pockets, counted once per target pair and complete molecular identity. It is the measure of a molecule that meets every requirement at once. The six sections below cover stereochemical agreement between the two poses, pose geometry and score, molecule quality, the yield of qualified dual hits, the pocket specificity of the two conformations, and the DP-E results.

A molecule designed for two targets is one compound, so its two poses must describe the same stereoisomer. We compare with FuseDiff, the one published baseline that generates two separate conformations. The advantage was consistent across target pairs, as Fig. 2a shows: MolDuet was higher in 96 pairs, tied in one and lower in three. When attempts are pooled, as in Fig. 2b, supported agreement among valid pairs with potentially stereogenic features was 777 of 1,260 attempts for MolDuet and 95 of 803 for FuseDiff, or 61.67% against 11.83%, about a five-fold increase. This stratum counts attempts, whereas the candidate counts in Fig. 4a count unique candidates. Among pairs without potential E/Z elements, MolDuet agreement declined with the number of mapped tetrahedral centres, from 79.2% for one centre to 51.8% for four or more, but remained above FuseDiff at every level, as shown in Fig. 2c. Supplementary Fig. 2a,b shows the ablation settings’ outcome composition and tetrahedral-centre agreement, and Supplementary Tables 1a–1c the counts, standardized rates and coordinate-bound sensitivity.

### MolDuet generates physically valid poses in both pockets

Both poses are the generated native coordinates, checked directly without docking-based refinement. Of 1,940 deduplicated valid MolDuet candidates, 1,647, or 84.9%, passed all eight geometry checks in both pockets, compared with 64 of the 856 FuseDiff candidates, or 7.5%, an eleven-fold difference in share, as summarized in Fig. 4a. It comes mainly from bond lengths and bond angles, which MolDuet failed in 11 and 26 of 1,941 attempts, or 0.57% and 1.34%, and FuseDiff in 539 and 689 of 856, or 63.0% and 80.5%; Fig. 2d and Supplementary Table 9a give the corresponding values for all eight checks. Categories overlap and are not added.

The generated poses also show relatively small local-relaxation energy decreases per heavy atom and favourable native-pose Vina scores. Among retained DP-M generated conformers, the median local-relaxation energy per heavy atom was 1.133 kcal mol^−1^ for MolDuet and 15.141 for FuseDiff, with LaMGen at 2.131 and DualDiff at 7.445, as plotted in Fig. 2e and reported in Supplementary Table 10a. LaMGen contributes one reconstructed free conformer per attempt, whereas the other methods contribute both receptor-frame conformers. For the native poses, the MolDuet Vina score-only median was −7.571 kcal mol^−1^ and the bounded-local median, after short local minimization, −7.694, each based on 1,833 scores, as shown in Fig. 2e and Supplementary Table 6a. The corresponding means, −3.940 and −4.085, are pulled upward by 91 positive scores, 4.96% of the total; without them the score-only mean is −7.539 for the remaining 1,742 scores, as Supplementary Table 4 reports. On DP-E the medians were −8.189 and −8.241 for 304 scores, as shown in Fig. 5f. MolDuet had the lowest mean and median at both stages on both panels among the three methods compared. Its native poses are therefore already in a reasonable energy and scoring range before any optimization.

The two requirements also hold together. The identity-consistent candidates numbered 1,456 for MolDuet and 148 for FuseDiff, the geometry-passing ones 1,647 and 64, and those meeting both 1,279 and 20, as Fig. 4a also shows. The gap is therefore larger for the combination than for either requirement alone.

### MolDuet designs valid, novel and drug-like molecules

As Fig. 3a shows, MolDuet produced chemically valid molecules in 1,941 of its 2,000 attempts, or 97.05%, compared with 42.80% for FuseDiff, 93.65% for LaMGen and 89.35% for DualDiff. The valid molecules were almost all distinct: 1,940 unique molecular graphs, 99.95% of the valid molecules, spanning 1,907 Bemis–Murcko scaffolds, compared with 856 identities and 855 scaffolds for FuseDiff, as Fig. 3b and Supplementary Table 8a show. All identities and 99.16% of scaffolds were absent from the paired-training ligand set, and the internal diversity of the valid molecules, one minus the mean pairwise Tanimoto similarity, was 0.891, against 0.870 for FuseDiff, 0.881 for LaMGen and 0.894 for DualDiff, as plotted in Fig. 3c and listed under all-valid-attempt diversity in Supplementary Table 8a. More valid outputs therefore did not come at the cost of narrower chemistry.

Drug-likeness was on a par with the baselines. Mean QED was 0.541 for MolDuet, 0.531 for FuseDiff, 0.519 for LaMGen and 0.475 for DualDiff, and the mean SA score, for which lower is better, was 3.995, against 4.221, 2.980 and 5.096, as shown in Fig. 3d,e. As shown in Fig. 3f & g, molecular weight and logP were similar across methods. Against the property screen, which requires MW ≤ 500, logP ≤ 5, at most ten rotatable bonds and SA ≤ 6, 61.4% of MolDuet’s valid molecules passed all four criteria, compared with 72.3% for FuseDiff, 63.5% for LaMGen and 63.3% for DualDiff; Fig. 3h breaks the pass rate down by criterion. MolDuet’s lower pass rate than FuseDiff came mainly from logP: 79.5% against 92.5%. In absolute numbers, MolDuet gave 1,191 passing molecules, against 619 for FuseDiff, 1,190 for LaMGen and 1,131 for DualDiff. Of the 2,000 attempts, MolDuet yielded 710 qualified dual hits, or 35.5%, and 440 of these, 22.0%, also passed the screen; FuseDiff yielded 10 and 10, each 0.5%, as shown in Fig. 3i. The molecules were therefore valid, novel and diverse, and their drug-likeness was comparable to that of the baselines, although not superior on every criterion; the conformation-level quality measures, geometry and relaxation energy, are reported in Fig. 2.

### MolDuet turns a handful of qualified dual hits into hundreds

Of 1,940 deduplicated valid DP-M MolDuet candidates, 1,456 had supported matching stereochemical identities, 1,647 passed all eight geometry checks in both native poses, 1,279 met both, and 710 were additionally dual hits, which makes them qualified dual hits. The corresponding FuseDiff counts were 856, 148, 64, 20 and 10, as shown in Fig. 4a and Supplementary Table 5a. At the same sampling budget, MolDuet thus produced about 71 times as many qualified dual hits.

Dual hits alone show a smaller gap. MolDuet generated 1,052 dual hits, compared with 455 for FuseDiff, 488 for LaMGen and 573 for DualDiff, corresponding to hit rates per attempt of 52.60%, 22.75%, 24.40% and 28.65%, as Fig. 4b shows. Relative to FuseDiff, the hit-rate difference was 29.85 percentage points, with a 95% paired target-pair bootstrap confidence interval of 24.60 to 35.00; relative to DualDiff it was 23.95 points, with an interval of 19.40 to 28.55.

As Fig. 4b also shows, the hit rate per valid molecule did not differ from that of FuseDiff: 54.20% against 53.15%, a difference of 1.05 points with an interval of −5.34 to 7.29. Among valid outputs with two accepted redocking scores, the mean MaxVina, the less favourable of the two scores, was −8.551 kcal mol^−1^ for MolDuet and −8.499 for FuseDiff, as shown in Supplementary Fig. 9c and Supplementary Table 7. The advantage therefore comes mainly from the number of usable outputs, 1,941 against 856, and not from a higher chance that a valid molecule is a hit, as the attempt outcomes in Supplementary Fig. 9a show. Generation is also faster, as Supplementary Fig. 9b and Supplementary Table 3 show: on one RTX 4090, MolDuet needed 1.51 s per attempt against 232.25 s for FuseDiff and 16.62 s for DualDiff, while LaMGen needed 0.27 s.

To test the design choices, we removed or replaced one component at a time under the same paired data and training schedule, as described in the Supplementary Methods. On DP-M, the Write-only, Unadapted and No-pooling variants yielded 979, 552 and 893 dual hits against 1,052 for MolDuet, and Write-only and No-pooling retained 325 and 602 qualified dual hits against 710, as shown in Supplementary Fig. 6 and Supplementary Table 5a. Replacing the intermediate adapters with end-only fusion, the End-fusion variant, lowered the hit rate per attempt from 52.60% to 41.90%, a difference of 10.70 percentage points with a 95% paired bootstrap confidence interval of 7.40 to 14.05. The hit rate per valid molecule was almost unchanged, at 54.20% against 53.21%, a difference of 0.99 points with an interval of −2.69 to 4.72. Qualified dual hits fell from 710 to 269, a 2.64-fold decrease with a 95% confidence interval of 2.25 to 3.16.

The deficit of End-fusion extended to every requirement. Geometry-qualified and jointly qualified candidates fell from 1,647 and 1,279 to 617 and 465, the valid pool covered 1,559 rather than 1,907 scaffolds, and property-qualified high-affinity joint candidates fell from 440 to 208, as reported in Supplementary Tables 5 and 8–10. All 997 identity-qualified End-fusion attempts were unique within target pairs, whereas the 1,457 for MolDuet gave 1,456 pair-deduplicated candidates. MolDuet also had a better mean MaxVina than End-fusion, and lower raw-pose and bounded-local score medians on both panels and lower means on DP-E, as shown in Supplementary Table 6. SimpleFusion, which averages features layer by layer on the frozen backbone, yielded 798 DP-M and 98 DP-E dual hits against 1,052 and 125, and its mean MaxVina, −8.236 and −8.551 kcal mol^−1^ on DP-M and DP-E, was less favourable than the MolDuet values of −8.551 and −9.101. Together, these comparisons indicate complementary contributions from shared information, feedback between the two branches and paired adaptation, with intermediate placement of that feedback adding usable candidates beyond the pretrained backbone alone.

### MolDuet gives one identity two pocket-specific conformations

Stereochemical agreement is trivial if both poses are the same conformation, as in DualDiff, which maps one internal conformation into both pockets, and in SimpleFusion, the frozen pretrained backbone with layerwise feature averaging described in the Supplementary Methods. The preceding sections would then reflect copying rather than coordination, so we compared the two conformations of each qualified dual hit. As Fig. 4c shows for all 710 DP-M qualified dual hits, the symmetry-corrected internal heavy-atom root-mean-square deviation, RMSD, between the two native conformations had a median of 0.91 Å and an interquartile range of 0.63–1.22 Å, and 589 candidates, 82.96%, exceeded 0.5 Å. Among 644 candidates with an assessable non-ring rotatable bond, 552, or 85.71%, had a maximum mapped heavy-atom dihedral change greater than 30°. The two conformations of a qualified dual hit are therefore not identical, and for most candidates they differ in at least one torsion; the A–B RMSD increased with the number of eligible rotatable bonds, with Spearman *ρ* = 0.59 across the 710 candidates.

Being different is not the same as being adapted to the pocket. To test whether the two conformations are interchangeable, we rigidly superimposed the partner conformation on the cognate pose using all heavy atoms and rescored it in the same, unchanged receptor with Vina score-only evaluation, without docking search or minimization, as detailed in the Supplementary Methods. Thirty-four of the 1,420 sides, or 2.4%, had a positive cognate score, for which a worsening cannot be interpreted, and were excluded; the remaining 1,386 sides covered all 710 candidates. The swap penalty Δ, the swapped minus the cognate score, was positive for 1,385 of these sides, or 99.9%, and for both sides of 674 candidates, or 94.9%; Fig. 4f shows the penalties, with a median of 8.93 kcal mol^−1^ and a pair-bootstrap 95% confidence interval of 7.44 to 10.99. For 276 candidates, or 38.9%, both swapped scores were themselves positive, so the partner conformation was not merely less favourable than the cognate one but did not receive a favourable Vina score in that pocket. All 91 target pairs had a positive median Δ, and a sign test gave *P* = 4.0 ×10^−28^. The penalty scaled with the conformational change, with Spearman *ρ* = 0.84, at a median of 10.00 kcal mol^−1^ per Å of A–B RMSD, as expected if the pocket fit is carried by the conformational difference. On the independent DP-E panel, both sides were positive for all 71 qualified dual hits, with a median Δ of 13.81 kcal mol^−1^.

Two controls separated pocket-specific adaptation from conformational difference. DualDiff maps one internal conformation into both pockets, so its swap penalty is zero by construction. Its cognate scores were much less favourable than those of MolDuet: the median was −4.20 kcal mol^−1^ over its 289 scored sides, against −8.72 over the 1,420 MolDuet sides, and 25.3% of its sides scored above zero, against 2.4% of the MolDuet sides. Both cognate scores were positive for 14 of the 140 candidates with two scored sides. The zero penalty of DualDiff is therefore a property of its architecture rather than evidence of pocket fit, as its summary in Fig. 4f shows. FuseDiff generated two conformations and had a larger median penalty of 28.00 kcal mol^−1^, with both sides positive in 145 of 150 candidates. Its cognate poses scored worse, with a median of −6.25 kcal mol^−1^. In the pocket-swap cohorts, the median A–B heavy-atom RMSD after Kabsch alignment under the fixed atom correspondence was 2.19 Å for FuseDiff and 0.92 Å for MolDuet (Supplementary Table 2a). At matched fixed-correspondence A–B RMSD the swap penalties of MolDuet and FuseDiff were comparable, as the matched comparison in the Supplementary Methods shows, so the lower absolute penalty of MolDuet mainly reflects its smaller conformational changes rather than a uniquely better fit per unit change. Including the 34 excluded sides did not change the estimate: both sides were positive in 704 of 710 candidates and the median Δ was 8.98 kcal mol^−1^. These comparisons indicate that each MolDuet conformation is more compatible with its own pocket than with the partner pocket, rather than the two being an arbitrary pair of distinct geometries.

Native-to-redocked internal RMSD medians were 0.54 and 0.63 Å for the two DP-M branches, as Fig. 4d shows, and native and redocked A–B conformational differences were correlated, with Spearman *ρ* = 0.667 and a pair-bootstrap 95% confidence interval of 0.570 to 0.751; the DP-E analogue is shown in Supplementary Fig. 3c. In the unchanged receptor frame, however, only 191 of the 710 candidates, or 26.9%, retained both poses within 2 Å of their redocked counterparts, as Fig. 4e and Supplementary Table 2 show. This measures pose placement, which is distinct from internal conformational adaptation, but it limits what the generated placements can support.

### MolDuet transfers to experimentally derived pockets

On DP-E, MolDuet produced 125 dual hits in 320 attempts, compared with 59 for FuseDiff, 44 for LaMGen, 99 for DualDiff and 63 for the 320 selected Graph-GA outputs. Hit rates per attempt were 39.06%, 18.44%, 13.75%, 30.94% and 19.69%, and hit rates per valid molecule were 40.32%, 37.82%, 15.12%, 33.79% and 19.69%, as shown in Fig. 5a, b. MolDuet produced 71 qualified dual hits against 3 for FuseDiff, as the funnel in Fig. 5c shows, and 310 valid outputs against 156 for FuseDiff, 291 for LaMGen and 293 for DualDiff. Graph-GA needed a CPU search of 128.50 s per selected output.

With ten pairs and 320 attempts per method, the confidence intervals are wide. The hit-rate difference to FuseDiff was 20.63 percentage points, with a 95% confidence interval of 10.31 to 31.25 that excludes zero. The difference per valid molecule was 2.50 points, with an interval of −7.08 to 11.32, as on DP-M. We therefore read the pair-level results in Fig. 5a as the primary evidence. Per pair, MolDuet had the highest hit rate in 4 of 10 pairs, Pairs 01, 02, 05 and 06, and produced no dual hit in two, Pairs 07 and 08, with 0 of 32 attempts each, so the pooled advantage is uneven across targets.

The 71 DP-E qualified dual hits had a median native A–B internal RMSD of 1.18 Å, as Fig. 5d shows, and 69 had an assessable dihedral change. Across all retained DP-E generated conformers, the median local-relaxation energy per heavy atom was 1.188 kcal mol^−1^, against 13.395 for FuseDiff, 2.303 for LaMGen and 6.439 for DualDiff, as shown in Fig. 5e.

Two DP-E candidates illustrate how a shared molecular identity accommodates distinct experimentally determined pockets, as shown in Fig. 5g–j, Supplementary Fig. 8 and Supplementary Fig. 4. They were chosen by predefined criteria, pose retention and complementary conformational change, among the 71 candidates, so they serve as mechanistic illustrations and do not support general conclusions. For the HAT1/TAS2R46 pair, with PDB entries 9MJG and 9W0U, the two generated conformations differ by an internal heavy-atom RMSD of 1.18 Å and a maximum mapped heavy-atom dihedral change of 79.2°. The HAT1 pose places carbonyl groups 3.02 and 3.06 Å from the backbone nitrogen atoms of Met241 and Ile243, whereas the TAS2R46 pose exhibits a polar contact with Ser170 at 3.03 Å and C···C contacts with Leu62 and Trp88. The generated poses remain close to their independently redocked counterparts: receptor-frame RMSDs are 0.88 and 0.21 Å. Raw, bounded-local and redocking scores for the weaker target are −9.13, −9.13 and −9.58 kcal mol^−1^, respectively.

The TAS2R43/CSR1 case, with PDB entries 9OXB and 7WWD, shows a localized conformational change across heterogeneous pockets. The trifluoroethoxy substituent shows a maximum dihedral change of 159.9° around its C–O bond, while the two complete conformations have an internal RMSD of 1.03 Å. The TAS2R43 pose forms polar contacts with Asn176 and Thr180, whereas the CSR1 pose presents an angle-qualified putative hydrogen bond to the Asn235 backbone oxygen and a polar contact with Asp237. Native-to-redocked receptor-frame RMSDs are 0.64 and 0.46 Å; raw, bounded-local and redocking scores for the weaker target are −11.26, −11.38 and −11.70 kcal mol^−1^. This human-receptor/yeast-protein pair illustrates geometrical transfer across different pocket environments.

## Discussion

Dual-target design requires one chemical identity to adopt a different conformation in each of two pockets. Pocket-alignment methods impose a single conformation, and FuseDiff, which models two, produced few molecules that were at once valid, stereochemically consistent and geometrically valid at an equal sampling budget. MolDuet addresses this gap by keeping the two coordinate trajectories separate while coupling the branches that generate them. At the same budget it produced 710 qualified dual hits where FuseDiff produced 10. The advantage lay in the number of usable molecules rather than in their individual potency: among chemically valid outputs the dual-hit rate was essentially unchanged, at 54.20% against 53.15%, so the gain came from a larger pool of molecules that were simultaneously valid, stereochemically consistent and geometrically valid in both pockets.

Two components account for this gain. MolDuet starts from a pretrained single-target model, so it inherits chemical and geometric priors learned from large protein–ligand collections without repeating that pretraining. The unadapted backbone alone reached 552 dual hits, against 1,052 for MolDuet, which suggests that the pretrained priors supply much of the per-molecule quality but not the coupling between pockets. The interaction adapters supply that coupling. At intermediate decoder depths they exchange molecular context while the coordinates of each pocket remain branch-specific, and the added modules amount to 7.85% of the backbone parameters. Under a matched backbone, paired data and training schedule, moving the exchange to the end of the decoder in End-fusion lowered qualified dual hits from 710 to 269, and removing read feedback in Write-only or target pooling in No-pooling gave 325 and 602. The two conformations of qualified hits were also measurably distinct, with a median internal RMSD of 0.91 Å and a mapped dihedral change above 30° in 85.71% of candidates with an assessable bond, so their stereochemical agreement did not arise from a single shared conformation. This difference was pocket-specific rather than arbitrary: swapping the partner conformation into the cognate pocket cost a median of 8.93 kcal mol^−1^, and both sides were penalized in 674 of 710 candidates, whereas the single shared conformation of DualDiff has no swap penalty by construction and scored a median of −4.20 kcal mol^−1^, against −8.72 for MolDuet.

Several limitations qualify these conclusions. First, the evidence is computational. The DP-E targets derive from experimental structures, but the generated molecules were not synthesized or assayed, and redocking scores are a surrogate for binding affinity; testing a shortlist in biochemical assays, after free-energy perturbation or another rescoring step, would be the next stage. The pocket-swap comparison likewise used rigid score-only rescoring, so it measures conformational compatibility rather than affinity. Second, internal conformational adaptation and receptor-frame pose placement are distinct properties. Only 26.9% of qualified DP-M candidates kept both poses within 2 Å of their redocked counterparts, so the generated placements remain candidate binding hypotheses rather than predictions, and receptor flexibility and induced fit were not modelled. Third, the DP-E panel is small and uneven: with ten pairs the confidence intervals are wide, MolDuet had the highest hit rate in four pairs and produced no dual hit in two, so the pooled advantage should not be read as uniform across targets. Fourth, all results come from one backbone and one training run per variant, so run-to-run variation is not characterized and transfer to other backbones remains untested; repeating the protocol with additional seeds and backbones would establish how far the gains generalize.

These constraints do not weaken the design principle. The interaction adapters act on node and edge features and on separate coordinate predictions, and they are not tied to flow matching, so other compatible pretrained three-dimensional generators could be coupled in the same way. Extending the approach from two pockets to three or more, and combining it with explicit selectivity objectives, would connect it to multi-target drug design and polypharmacology more broadly.

## Methods

This section describes the datasets, the model and its symmetries, and training and sampling. The Supplementary Methods give compared-method settings, evaluation metrics, qualification rules and statistics, and Supplementary Table 11 lists LaMGen’s sequence inputs.

### Dataset construction

Paired supervision was constructed from the prepared, high-confidence modelled BindingNet High structural data associated with the FLOWR.ROOT release.[16] Eligible records had a Ki, Kd or IC50 value reported in nM with an ‘=’ qualifier and pActivity ≥6. Molecules were required to contain 20–50 heavy atoms, form one connected component, use supported elements, have formal charges between −3 and +3, and have compatible specified and coordinate-derived stereochemistry. Radical and isotope-labelled records were excluded. We retained prepared microstates and did not perform tautomer normalization or new heavy-atom geometry optimization. A paired record required the same parent identity, prepared microstate and common atom map at two different targets.

The training pool contained 12,779 paired records from 4,721 parent identities, 11,382 distinct structural endpoints and 332 targets. Both training phases sampled only this paired pool. Each global batch selected parent identities uniformly without replacement and then one pair uniformly within each selected identity. A cleaned validation pool contained 206 pairs after excluding chemical-group overlap with the published SPINDR TRAIN chemical-group registry.[9] Prepared training and validation partitions had no overlap under the audited canonical stereo and non-stereo SMILES, scaffold, parent-identity and connectivity groupings.

DualPocket-Modelled (DP-M) comprised 100 distinct target pairs involving 93 targets and 101 receptor–reference-ligand conditions curated from the released DualDiff dataset[10]. The source collection was derived from synergistic drug combinations and includes experimental complexes and computationally assembled complexes using PDB or AlphaFold DB receptor structures; P2Rank pocket prediction and AutoDock Vina pose construction were used where required. We retained structurally qualified conditions containing 20–50 ligand heavy atoms and 140–660 protein heavy atoms in 7-Å pockets without missing residues. Target pairs represented in the union of the prepared native TRAIN and official FuseDiff TRAIN sets were excluded. Each retained pair contained at least one target belonging to a sequence component disconnected from those training references. One fixed structural condition was retained per pair using a deterministic coverage-prioritizing procedure. Sequence thresholds, selection criteria and structural provenance are detailed in the Supplementary Information.

DualPocket-Experimental (DP-E) comprised ten disjoint target pairs assembled from 20 experimentally characterized protein–ligand complexes.[17] The panel contains 15 X-ray crystal structures and five cryo-EM structures, with reported resolutions of 1.45–3.00 Å. Canonical target identities, full-length and experimental-construct sequences, and the retained 7-Å pockets were screened against the specified training references. The retained endpoints were placed in a fixed deterministic order and paired adjacently before generation or docking. Each endpoint retained its deposited noncovalently bound ligand as the source of the computational reference. Target identities, source organisms, structures, reference-ligand instances and primary sources are listed in Supplementary Table 12.

### Model architecture

We model *p_θ_*(*G, X_A_, X_B_* | *P_A_, P_B_, N*), where *G* contains the atom types, formal charges and undirected bond categories for *N* indexed atoms. The coordinate arrays *X_A_* and *X_B_* lie in the frames of pockets *P_A_* and *P_B_*, respectively. Both branches use one shared pretrained single-target model as the backbone; we selected FLOWR.ROOT for all experiments reported here, and its flow-based structural representation follows the FLOWR and SemlaFlow lineage.[9, 18, 19] The same indexed graph is supplied to both branches. Feature widths, the categorical vocabulary and initialization dimensions are listed in Supplementary Table 13.

The interaction adapters operate on molecular node and edge features and separate coordinate predictions. These roles are not tied to flow matching: a compatible single-target generator can supply the local representations, while the adapter’s shared state and symmetric exchange organize the two contexts. Adapters are inserted at intermediate decoder depths, with a final write after the last layer; the evaluated depths are listed in Supplementary Table 13.

MolDuet adds a small set of parameters relative to the pretrained backbone (Supplementary Table 13). After initial optimization of these added modules, subsequent joint fine-tuning updates them with the top three decoder layers and the decoder’s final normalization, coordinate and chemical readout, and bond-refinement modules. Recorded wall time, GPU-hours and peak memory for both training phases are given in Supplementary Fig. 5.

The shared state is initialized from the common graph for each forward evaluation. Node and edge initializers combine their respective node and edge features with sinusoidal time features and endpoint summaries (Supplementary Table 13). Edge tensors are symmetrized, and padding and self-edges are masked. This state is carried across decoder depth, not between successive sampler evaluations.

At decoder depth *d*, let *k* ∈ {*A, B*} index the pocket and *i, j* index ligand atoms. The branch supplies atom coordinates *x_ki_*, node features *h_ki_* and edge features *e_kij_*. Bars denote layer-normalized features, and square brackets denote concatenation. The learned write maps 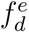 and 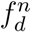 produce edge and node messages *m^e^* and *m^n^*. The edge map uses a radial basis expansion *ψ* of the interatomic distance; sym averages the two edge orientations. The node map averages incident edge messages over the other valid ligand atoms, denoted by ⟨·⟩*_j_*_≠_ *_i_*. The two messages are

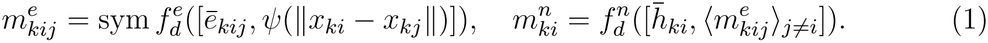

The pooling operator *P* (*u, v*) = [(*u* + *v*)*/*2, |*u* − *v*|] combines the two pocket messages through their mean and elementwise absolute difference. The shared state contains a feature *z_i_* for each node and *z_ij_* for each edge. The learned maps 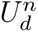 and 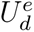 update these features in that order. Primes denote updated features and LN denotes layer normalization. The edge update also receives the sum and absolute difference of its updated endpoint features.

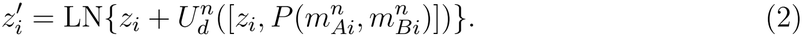

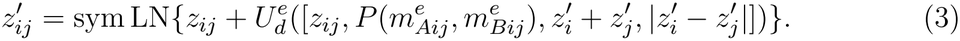

Each branch reads the updated shared features alongside its own normalized features. Let *u_ki_* and *v_kij_* denote these concatenated inputs for a node and an edge. The learned maps 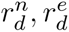 produce residual vectors, while 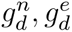 each produce one scalar per input. The logistic sigmoid *σ* turns each scalar into a gate. For valid nodes and distinct valid atom pairs, the updates are

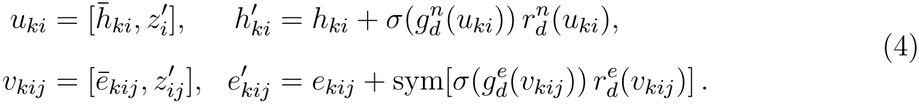

The edge read symmetrizes the gated increment over its two orientations before adding it to the local edge feature. Read outputs are initialized to zero. The two branches share the write and read parameters at each depth (Supplementary Table 13). The hooks modify scalar features; native geometric channels and coordinates are updated by subsequent backbone layers. Adapter-based transfer supplies the general design motivation,[20] while our optimization schedule also updates selected pretrained parameters.

The final write after decoder layer 12 produces shared features 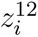 and 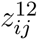. The common head uses the learned fusion maps *F_n_, F_e_* to combine these features with symmetric summaries of the final local node and refined edge features. This gives the common node representation 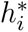 and edge representation 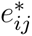:

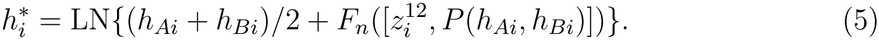

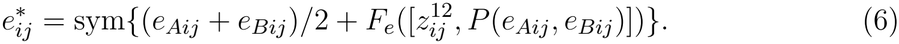

Linear heads produce atom, charge and bond logits; output-layer initialization is given in Supplementary Table 13. Auxiliary local heads supply chemistry supervision. Sampling uses a single shared categorical draw at each update, whereas each branch predicts its own coordinates. The shared graph fixes indexed connectivity; stereochemical agreement of the resulting conformations is assessed independently.

Stereochemical coordination arises from the exchange of pocket-conditioned context. Although intraligand distances are reflection-invariant, ligand–pocket geometry can distinguish a ligand reflected within a fixed chiral environment. Intermediate write–read feedback transmits these contextual features before subsequent coordinate predictions. Paired coordinate supervision supplies orientation information, while the shared atom matching maintains correspondence. The Supplementary Methods give the fixed-pocket distance argument, cross-branch Jacobian and coordinate reflection diagnostic.

### Pocket frames, correlated prior and symmetry

We use row-coordinate arrays for pockets and ligands. For a pocket *P* with *M* valid atoms, let *c*(*P*) be its atom centroid, written as a column vector, and *y_j_* = *p_j_* − *c*(*P*). Select *i* as the unique maximizer of ‖*y_j_*‖^2^, set *e*_1_ = *y_i_/ ‖y_i_*‖, and define 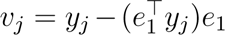. Select *ℓ* as the unique maximizer of ‖*v_j_ ‖*^2^ and set *e*_2_ = *v_ℓ_/ ‖v_ℓ_ ‖*. The right-handed basis, canonicalization and inverse map are

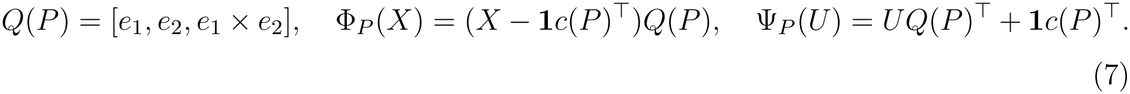

Here, the all-ones vector has the row count of its coordinate array. Padding is excluded from frame construction. Admitted pockets contain at least three valid atoms. For each of the two anchor selections, applied respectively to ‖*y_j_*‖^2^ and ‖*v_j_* ‖^2^, the largest value must exceed the second-largest by more than 10^−7^ max(largest value, 1). The largest squared perpendicular distance must also be at least 10^−10^, in squared input-coordinate units. Ambiguous or collinear cases are rejected. Only proper rotations are considered; the cross-product construction preserves handedness.

Proposition 1 (frame equivariance). Let *R* ∈ SO(3), *b* ∈ R^3^ and *P* ^′^ = *PR*^⊤^ + **1***b*^⊤^. On the admitted domain, the frame transforms as

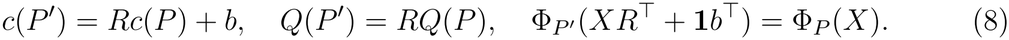

Proof. Centring gives 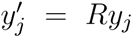. Orthogonality preserves all anchor norms, their ordering and the admission gaps, so both selected atom identities remain the same. The perpendicular residual obeys 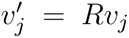; consequently 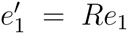 and 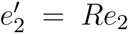. For det *R* = 1, (*Re*_1_) × (*Re*_2_) = *R*(*e*_1_ × *e*_2_), giving *Q*(*P* ^′^) = *RQ*(*P*). Substitution into the canonicalization map proves the last equality. The inverse therefore obeys Ψ_*P*′_(*U*) = Ψ*_P_* (*U*)*R*^⊤^ + **1***b*^⊤^. Unique geometric selection also makes *c* and *Q* independent of the ordering of pocket atoms. Each branch uses this construction separately, without estimating a rigid fit between pockets.

Fix the ligand atom count *N* and let *H_N_* = *I_N_* − **11**^⊤^*/N*. Draw independent standard Gaussian arrays *Z*_1_*, Z*_2_ ∈ R*^N^*^×3^ and centre them as *ɛ_r_* = *H_N_ Z_r_*. With *ρ* = 0.95 in the evaluated model, the implemented coordinate prior is

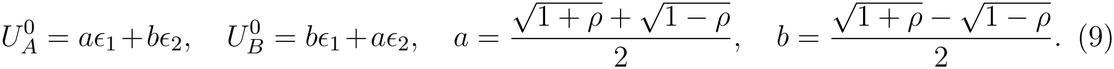

Proposition 2 (marginals and conformational freedom). Let vec*_r_* stack each atom’s three coordinates consecutively and Σ*_c_* = *H_N_* ⊗ *I*_3_. For 0 ≤ *ρ <* 1, the joint Gaussian prior has diagonal covariance blocks Σ*_c_* and off-diagonal blocks *ρ*Σ*_c_*. In particular,

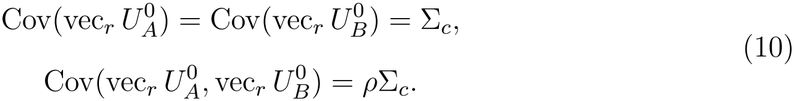

Proof. The coefficients satisfy *a*^2^ + *b*^2^ = 1 and 2*ab* = *ρ*. Independence of *ɛ*_1_ and *ɛ*_2_ therefore gives the stated covariance blocks and unchanged centred Gaussian marginals. Define 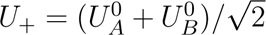 and 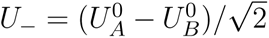. Their cross-covariance is zero, so these jointly Gaussian modes are independent, with

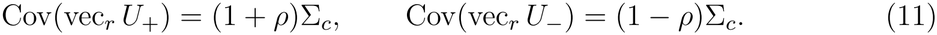

On the centred subspace *ℋ_N_* = {*U* : **1**^⊤^*U* = 0}, *H_N_* acts as the identity. The joint covariance on *ℋ_N_* × *ℋ_N_* is therefore positive definite, with eigenvalues 1 + *ρ* and 1 − *ρ*, each repeated 3(*N* − 1) times. At *ρ* = 0.95 these are 1.95 and 0.05: correlation favours common variation while retaining all difference directions. In the ambient space, the six zero eigenvalues are exactly the two removed centres of mass. This statement concerns the sampling prior; supervised assignment during training is described separately below.

The location of this correlation matters. Let *Q_A_* and *Q_B_* be the two pocket bases and let the external-frame centred priors be 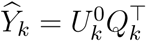. Their cross-covariance is

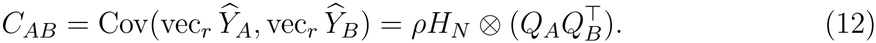

Under independent rotations *R_A_* and *R_B_*, this becomes 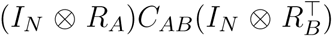, exactly the covariance transformation required for two separately rotating outputs. Translations are carried by the two pocket centres. Thus correlation is tied to the deterministic local bases and transforms consistently with them. A fixed cross-covariance *ρH_N_* ⊗ *I*_3_ in an external coordinate system would generally fail this independent-rotation property when *ρ ≠* 0.

Proposition 3 (symmetry of shared communication). Exchanging *A* and *B* leaves the shared state and common chemical logits unchanged and exchanges the local feature outputs. The added initializer, write/read modules and common head also commute with any common permutation Π of ligand atoms, acting on node arrays as Π*h* and on edge arrays as Π*e*Π^⊤^, with coordinates and masks permuted consistently.

Proof. The initializer sees only the common graph and time. A shared local write map exchanges its two messages under target exchange, whereas *P* (*u, v*) = [(*u* + *v*)*/*2, |*u* − *v*|] is unchanged. Induction over decoder depth therefore leaves every shared-state update unchanged. The same read map and gate applied to each branch’s own features and this common state exchange their outputs. The final symmetric fusion gives the same chemical logits. For atom relabelling, feature-wise MLPs and layer normalization commute with Π; distances and edge tensors transform on both atom axes; masked neighbour means, endpoint sums/absolute differences and edge symmetrization commute with the corresponding permutations. Composition proves the claim. Consequently, these modules preserve atom-permutation equivariance of the native branch map, without requiring identical local features or equal conformations.

Let *S_θ_*(*P*; *ξ*) return (*G, X_A_, X_B_*) at a fixed *N*, where *P* = (*P_A_, P_B_*) and *ξ* contains the canonical prior and all categorical random draws. For *g* = ((*R_A_, b_A_*), (*R_B_, b_B_*)), write *gP* for independent pocket transformations and Γ*_g_* for the action that leaves *G* unchanged and maps *X_k_* to 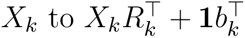. Let *τ* exchange the two pockets, branch priors and corresponding output poses while leaving common chemical random draws unchanged. For Π, permute all ligand-indexed prior fields and node/undirected-edge random draws together; pockets are unchanged.

Proposition 4 (sampler equivariance). Consider two pockets that meet the frame criteria above. Each branch first expresses its pocket in local coordinates, then computes and caches the pocket features. Both branches use the same inference rules. In exact arithmetic, independently rotating or translating the pockets transforms their respective output poses in the same way. Exchanging the pockets and their branch-specific random inputs exchanges the two poses. Both operations preserve the generated graph:

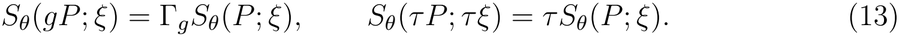

If the native branch map and native categorical transition kernel commute with ligand relabelling, the common-permutation relation is also preserved:

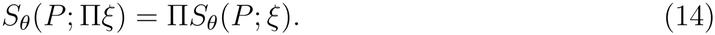

Proof. Proposition 1 makes the canonical pocket inputs identical under *g*. With the same canonical prior and random draws, all subsequent computations, cached encodings and self-conditioning tensors are identical. The final inverse maps then yield Γ*_g_*. This argument does not require rotational equivariance of the internal canonical-coordinate network. For *τ*, Proposition 2 makes the prior exchangeable; Proposition 3 and shared native parameters exchange the predicted coordinates while keeping common chemical probabilities unchanged. Self-conditioning copies these predictions and respects the same action. Each Euler coordinate update applies the same rule separately to the two branches. The sole categorical update is a function of the shared graph, shared probabilities and shared random draws, so copying its result from the first branch to the second introduces no target preference. Induction through all 100 updates, the final endpoint prediction and coordinate restoration proves the second relation.

For Π, the same induction uses Proposition 3 and the stated native equivariance. One categorical variate is associated with each unordered bond, so relabelling transports the variate with its bond even if its upper-triangular storage position changes. Support restriction, masking and final per-variable argmax commute with relabelling; symmetric bond probabilities make final bond symmetrization consistent. The prior and categorical noise laws are invariant under *τ* and Π, hence the pathwise relations imply the corresponding identities for the conditional output distributions. Pathwise comparison requires the stated coupling of random variables; resetting an integer seed alone need not realize the required branch or atom permutation. Frame decisions and discrete draws are interpreted in exact arithmetic, with numerical discrepancies checked separately.

Numerical verification used the deployed frame, prior, initializer, adapter and common-head implementations. Tests covered independent proper rotations and translations, pocket exchange, common atom permutations and mixed-size padding, with nonzero read and fusion weights. The observed discrepancies were consistent with floating-point precision; analytic covariance identities and spectra were also verified. Test configurations, error bounds and source audits are provided in the reproducibility materials.

### Training and sampling

During training, a shared Hungarian permutation[21] minimized the average squared alignment cost to the two target conformations and was applied to all prior fields. Time sampling, interpolation, coordinate noise, self-conditioning and validation settings are listed in Supplementary Table 13.

The objective combined the common graph loss, the average of the two local geometric losses and auxiliary local chemistry losses:

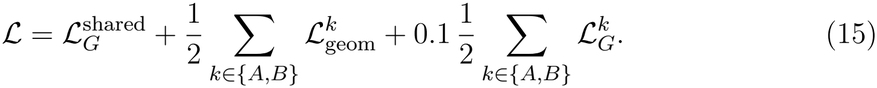

Loss weights are listed in Supplementary Table 13. Coordinate supervision acts on the paired three-dimensional structures in their respective pocket frames; the shared permutation preserves atom correspondence across them. Stereo coordination is learned through this paired geometric and chemical supervision, without an additional chirality-specific loss (Supplementary Methods).

Initial optimization updated the added modules. Subsequent joint fine-tuning selectively updated them together with decoder layers 10–12 and the native decoder’s final normalization, coordinate and chemical readout, and bond-refinement modules (Supplementary Fig. 1c). The fine-tuning phase initialized from the exponential moving average (EMA) of the initial optimization and used a lower learning rate for pretrained parameters. Both phases used AdamW,[22] gradient clipping, warm-up followed by cosine learning-rate decay, and EMA. The final EMA defined the evaluated model. Step counts and complete optimization settings, random seeds and validation schedules are given in Supplementary Table 13 and the reproducibility materials.

MolDuet and its trained variants used Euler updates followed by a final endpoint prediction; the number of updates is given in Supplementary Table 13. The two branches shared categorical samples while retaining separate coordinate trajectories. Generated structures received no valence repair or native-pose relaxation before evaluation. Each method received the same formal attempt budget; model-specific generation settings are retained in the reproducibility materials.

## Data availability

The reused data were obtained from their original sources. The training and validation pairs derive from the prepared, high-confidence modelled BindingNet High structural data of the FLOWR.ROOT release,[9, 16] available at https://doi.org/10.5281/zenodo.20069589, and the underlying high-confidence subset of BindingNet v2 is released at https://doi.org/10.5281/zenodo.11218329. The validation pairs were screened against the published SPINDR TRAIN chemical-group registry,[9] and the SPINDR dataset is available at https://doi.org/10.5281/zenodo.15257565. The target pairs of both panels were screened against the official FuseDiff training set,[12] released with the FuseDiff code at https://github.com/SYSUWuJL/FuseDiff. The DualPocket-Modelled panel derives from the released DualDiff dataset[10] at https://huggingface.co/datasets/zhouxiangxin/DualDiff, and the DualPocket-Experimental panel from the Protein Data Bank[17] at https://www.rcsb.org, with the entries listed in Supplementary Table 12. The initial pool of Graph-GA is the ZINC_first_1000.smi file distributed with Jensen’s implementation[15] at https://github.com/jensengroup/GB_GA.

## Code availability

The MolDuet code is available at https://github.com/gradient-1024/MolDuet.

## Author contributions

R.W. and P.Z. conceived the study. Z.Y. developed the code and trained the models. Z.Y. and R.W. conducted the benchmark evaluations and analyses, wrote the manuscript and prepared the figures. All authors read and contributed to the manuscript.

## Supplementary Information

**Supplementary Fig. 1.**
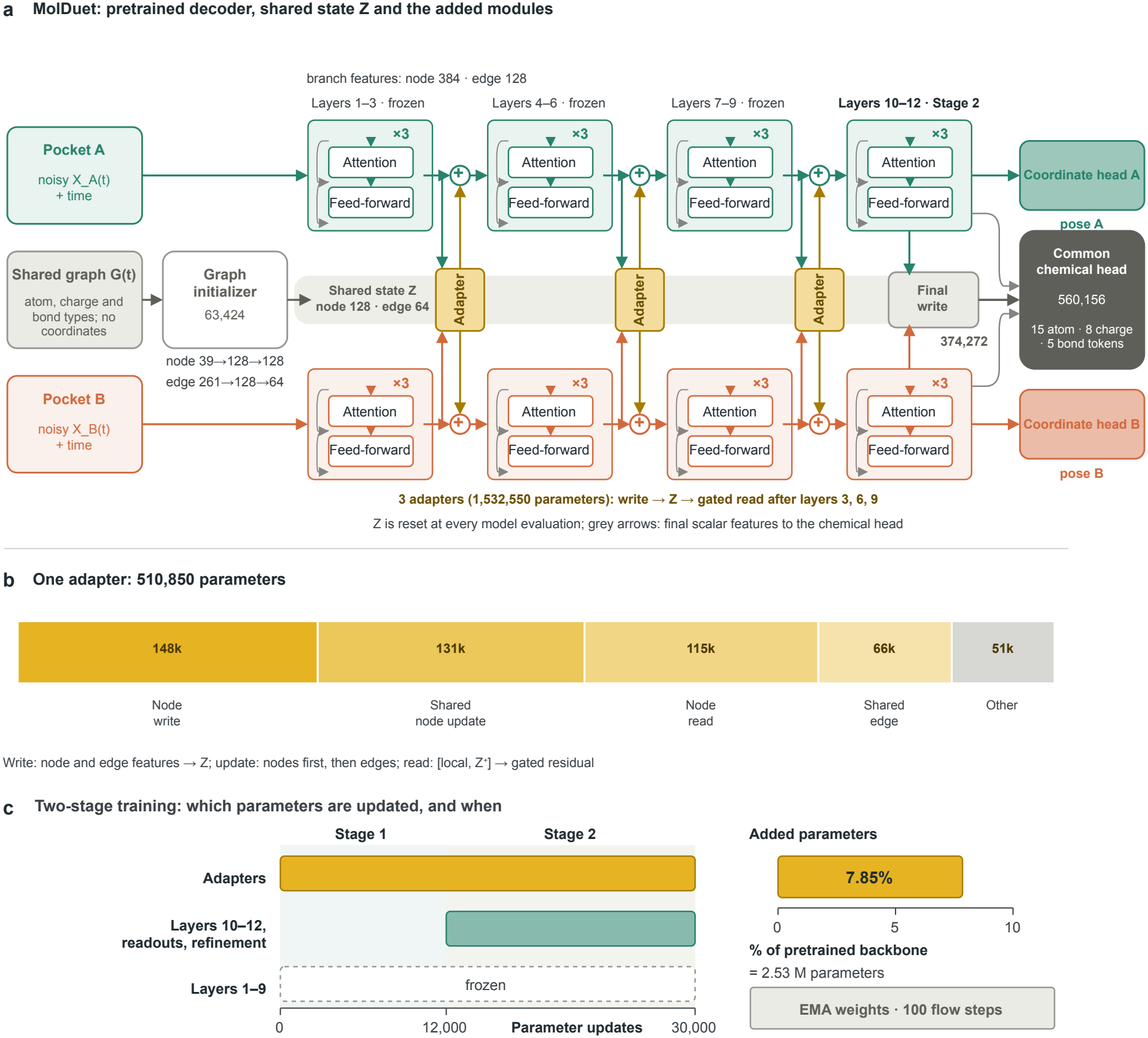
Detailed architecture, parameter counts and training schedule of MolDuet. a, Complete model. Two pocket-conditioned branches (A, green; B, orange) share the weights of a pretrained single-target model (12 decoder layers in four groups; branch features of width 384 for nodes and 128 for edges) and exchange scalar information only through the shared state Z (node width 128, edge width 64), which is initialized from the common categorical graph by the graph initializer (node 39 → 128 → 128, edge 261 → 128 → 64) and reset at every model evaluation. Three adapters after layers 3, 6 and 9 write both branches into Z and return a gated residual read to each branch; layer 12 only writes Z (final write). Z and the final local scalar features feed the common chemical head (15 atom, 8 charge and 5 bond tokens), and each branch keeps its own coordinate head; no coordinates are shared. Numbers give learned scalar parameters of each added module (target-shared weights counted once). b, Decomposition of one adapter (510,850 parameters) into node write, shared-node update, node read, shared-edge update and the remaining modules (edge write and read, normalizations and gates). A and B share adapter weights at each depth; different depths have separate parameters, read outputs start at zero and gates at 0.5. c, Two-stage training schedule over 30,000 parameter updates. The interaction adapters are trained throughout. In the initial optimization (12,000 updates) only these modules are updated. In the subsequent joint fine-tuning (18,000 updates) decoder layers 10–12 together with the final normalization, coordinate and chemical readouts and bond-refinement modules are also updated, and layers 1–9 stay frozen. The added modules total 2,530,402 parameters (2.53 M), 7.85% of the pretrained backbone; joint fine-tuning updates further pretrained parameters, so its trainable total is larger. Sampling uses the exponential moving average (EMA) weights and 100 flow steps. The expanded architecture in Supplementary Fig. 1 complements Fig. 1. It resolves the insertion depths, shared prediction heads and coordinate masks used in the evaluated FLOWR.ROOT implementation.

## Supplementary Methods | Compared methods, evaluation and analyses

These sections give the compared-method settings, evaluation metrics, qualification rules and statistical procedures used in the main text. Dataset, model and training details remain in the main Methods.

### Compared methods and attempt budgets

The nine neural generative settings received equal attempt budgets: 2,000 per model on DP-M and 320 on DP-E, distributed equally across target pairs. Groups shared pair-specific receptors, reference endpoints and matched redocking seeds. MolDuet, the four ablation variants, SimpleFusion and DualDiff used the ceiling of the mean reference heavy-atom count for each pair (21–43 on DP-M; 22–38 on DP-E). FuseDiff used its pocket-size prior on DP-M (17–57 generated heavy atoms) and the same reference-count rule on DP-E. LaMGen determines atom count through its generated SMILES. Graph-GA evaluates 320 selected DP-E outputs after a 512-candidate search per pair. Generation and selection settings are detailed below. Attempt identifiers were checked for uniqueness before aggregation.

FuseDiff used its released checkpoint and official sampling configuration to jointly generate a shared molecular graph and separate conformations in the two pocket frames.[12] It used the pocket-size prior on DP-M and the reference-count rule on DP-E specified above. On DP-M, FuseDiff’s upstream pocket-size statistic, the median of the ten largest pairwise pocket-atom distances, is evaluated on four identical coordinate copies per pocket and therefore equals that pocket’s maximum pairwise distance. Each side independently samples an atom-count bin; the requested count is ⌈(*N_A_* +*N_B_*)*/*2⌉, and the first and second batches of ten DP-M attempts use size seeds 8100000+*p* and 8200000+*p* for pair index *p*.

LaMGen used its released dual-target checkpoint and tokenizer, conditioned on ESM-C 6B[23] representations of the two protein sequences.[14] Long DP-M sequences used fixed contiguous domain intervals (Supplementary Table 11). Complete sequence-input, sampling and conformer-reconstruction settings are given under “LaMGen baseline settings on DP-M and DP-E”.

DualDiff used the authors’ official code and pretrained TargetDiff checkpoint[7], with the repository’s anchor-selection procedure and the paper’s mean of the two coordinate increments.[10] Twenty anchor candidates per pair were evaluated, and the minimum-MaxVina anchor defined the saved A-to-B alignment. Formal sampling used 1,000 diffusion steps. Anchor candidates were separate from the 2,000 DP-M and 320 DP-E formal attempts. SimpleFusion used the same saved anchors and transforms.

Graph-GA optimized molecular graphs on DP-E through crossover and mutation, minimizing max(*E_A_, E_B_*) + 10(1 − QED), where QED is the quantitative estimate of drug-likeness.[15] It received 512 newly evaluated identities per pair, and the 320 selected outputs entered independent final evaluation with separate embedding and redocking seeds. The initial pool, tie-breaking and selection rules are given under “Graph-GA baseline settings on DP-E”.

External baselines retain their released training histories: DualDiff reprograms a pretrained TargetDiff model without paired retraining, whereas the FuseDiff publication reports 58,058 high-confidence BindingNet v2 dual-target tuples.[10, 12] LaMGen likewise used its released pretrained checkpoint.[14] The End-fusion contrast is therefore used to isolate the contribution of intermediate adaptation under matched backbone and paired supervision; external comparisons assess the complete released modelling approaches.

The write-only variant zeroed node and edge read increments at the three intermediate adapters while retaining writes, shared-state updates and the common graph head. The unadapted control used the original pretrained FLOWR.ROOT without adaptation, with the same 100-step categorical-support wrapper. Even-numbered replicates conditioned on pocket A and odd-numbered replicates on B; one generated ligand was subsequently evaluated against both targets. Paired generated-pose endpoints are not applicable to Unadapted.

The no-pooling variant zeroed both mean and absolute-difference target-pooling channels at ten node/edge sites across the intermediate modules, final write and common head. Algebraically inactive modules and zero-input columns were pruned by deterministic projection from the full initialization. Active biases, shared-state residuals, local mean residuals, gates and within-graph endpoint features were retained. The write-only and no-pooling variants used the same paired data and optimization schedule as MolDuet.

The end-fusion variant replaced intermediate adapters and shared latent updates with end-only fusion. Symmetric means and absolute differences of final node and refined edge features entered residual fusion MLPs and a common atom, charge and bond head; coordinate predictions remained branch-specific. End-fusion used the same pretrained checkpoint, paired data, training seeds, loss, correlated prior, 12,000 + 18,000 update schedule, selective decoder-tail fine-tuning and final EMA selection as MolDuet. The added head capacity was approximately matched to the full adaptation modules, with no intermediate write–read exchange. The effective global batch and update counts were matched.

SimpleFusion used the original frozen FLOWR.ROOT checkpoint without new trainable parameters. After native attention and feedforward operations at each of twelve decoder layers, it averaged ligand scalar features, equivariant features and internal edge features before coordinate projection and geometry refresh. Pocket encodings and ligand–pocket contact features remained branch-specific. One shared prior, categorical draw and internal coordinate trajectory were used for 100 updates and a final prediction. The exact saved DualDiff anchor alignment described above was reused; aligned pockets shared one canonical frame, and the output conformer was mapped back into each original pocket frame. Thus, the two reported poses share their internal conformation. SimpleFusion tests direct layerwise cooperation on the frozen original backbone, whereas End-fusion controls paired training as well as the backbone.

### Evaluation metrics

The primary redocking endpoint used AutoDock Vina with a common receptor-specific search box and search budget.[24, 25] The eight neural settings supplied their generated conformers to the respective receptors as described under “Redocking input preparation”. Graph-GA used ETKDGv3[26] embedding and MMFF94s[27] preparation of each selected identity. LaMGen reconstructed a conformer from its generated SMILES and torsion tokens, followed by OpenBabel[28] and AutoDockTools[29] ligand preparation. Each prepared side underwent an independent full redocking search, and its lowest signed energy was retained. Native-pose scoring or local refinement did not gate or replace redocking. All redocking searches used AutoDock Vina 1.2.7 with a 20 Å cubic box, exhaustiveness 8, nine poses and one CPU per call, and Meeko 0.5.1 for ligand preparation. Further preparation and search parameters are retained in the reproducibility materials.

For two successful redocking searches, MaxVina = max(*E*_A_, *E*_B_); lower signed values are favourable. Accepted dual redocking results require chemical validity, two finite scores and MaxVina ≤ 20 kcal mol^−1^. Results above this upper bound and attempts lacking either score count as redocking failures. This criterion is applied to all methods and reference ligands. Conditional means summarize the accepted results, including values between zero and the upper bound. Supplementary Table 7 gives sensitivity at upper bounds of 10 and 50 kcal mol^−1^. A dual hit requires accepted dual redocking together with *E*_A_ < *R*_A_ and *E*_B_ < *R*_B_. Let *H* be the number of dual hits, *N* the number of scheduled generation attempts, and *N_V_* the number of chemically valid attempts. We report both hit rate per attempt = 100*H/N* % and hit rate per valid molecule = 100*H/N_V_* %. The former measures hit yield per generation budget; the latter measures hit frequency within the chemically valid output. *N* is 2,000 on DP-M and 320 on DP-E. Both rates retain attempt multiplicity and share the same numerator; chemically valid redocking failures remain in *N_V_*. Both panels have a scored reference for each target-specific endpoint. Supplementary Fig. 9a reports outcome counts over the full budget. For Graph-GA, *N* is the 320 final evaluation slots and *N_V_* is the chemically valid selected output; its search budget is specified under “Graph-GA baseline settings on DP-E”.

For direct pose evaluation, Vina 1.2.7 independently rescored the unchanged native PDBQT (AutoDock ligand file) inputs. Bounded local refinement used up to 20 successive optimize(max_steps = 1) updates with a fixed receptor. An update was retained only when its serialized score decreased by more than 0.0005 kcal mol^−1^ and its heavy atoms remained within 1 Å RMSD and 2 Å maximum displacement of the original pose in the receptor frame. On a rejected update, the last accepted pose was retained; if none was accepted, the raw pose and score were retained. At each stage, MaxVina was computed only when both target-specific scores were available. These additional endpoints were evaluated independently of the primary redocking search.

For raw-pose and bounded-local scoring, MaxVina is likewise the larger of the two target-specific scores. For these two pose-scoring stages, within each model and panel we calculate the arithmetic mean, median and count over all successful finite dual scores, including positive, zero and negative values. No cross-stage intersection or deduplication is applied. Supplementary Table 4 separately reports the non-positive subset at each stage.

For pocket-swap scoring, the partner conformation of each qualified dual hit was rigidly superimposed on the cognate conformation using all heavy atoms and the fixed atom correspondence (Kabsch); the resulting A–B alignment RMSD is summarized in Supplementary Table 2a. The transformed ligand was rescored in the cognate receptor with AutoDock Vina 1.1.2 in score-only mode, one CPU per call. On a cross-check set, total scores for the same poses differed from Vina 1.2.7 by at most 0.006 kcal mol^−1^. Score-only evaluation recomputes the Vina scoring terms for the supplied pose; no docking search, minimization or local refinement was performed, so the score reflects the fitted conformation in the unchanged pocket. The swap penalty is Δ = *E*_swapped_−*E*_cognate_, where positive values mean that the partner conformation fits the cognate pocket worse. MolDuet sides with a positive cognate score (34 of 1,420, 2.4%) were excluded from the paired comparison because a worsening cannot be interpreted from an already unfavourable pose; including them, both sides were positive for 704 of 710 candidates and the median Δ was 8.98 kcal mol^−1^ (95% confidence interval, 7.56–11.07). FuseDiff was evaluated with the same protocol but not filtered, because it serves as a control. DualDiff was not scored a second time: the two native poses of each candidate are one heavy-atom conformation (Kabsch RMSD at most 0.001 Å over the 150 control candidates), so the superimposed partner conformation is the cognate conformation and Δ is zero by construction; its cognate scores are the per-side raw-pose scores from which the raw-pose MaxVina values of Supplementary Table 6a are formed, and 11 of its 300 control sides have no score because the pose lies outside the scoring box. Confidence intervals for median Δ used 10,000 bootstrap resamples of target pairs (seed 7), and the sign test used the median Δ of each target pair. For the matched fixed-correspondence A–B RMSD comparison, median Δ in the 1–1.5 Å and 1.5–2 Å bins was 14.45 and 28.47 kcal mol^−1^ for MolDuet (418 and 152 sides) and 16.87 and 18.24 kcal mol^−1^ for FuseDiff (30 and 72 sides), so the ordering reversed between bins. A same-molecule ETKDGv3 null (ten conformers per side, ten sides) was underpowered: random conformers had a median alignment RMSD of 2.00 Å (range 0.24–3.79), so the partner conformation could be compared at a similar alignment RMSD on only two sides, and the null was therefore not used to support the conclusions.

Chemical validity required RDKit[30] sanitization, one connected component and no radicals. For samplers with a prescribed atom count, agreement with that count was also required; paired outputs required compatible molecular graphs. Molecular properties used all chemically valid source molecules, with branch A representing native paired outputs. The property screen required molecular weight (MW) ≤ 500, logP ≤ 5, at most ten rotatable bonds and synthetic accessibility (SA) score ≤ 6 (Fig. 3h).

For native dual-conformation outputs, stereochemical evidence was assessed at potential tetrahedral and E/Z units of the two generated conformations, using complete molecular-graph atom mappings, coordinate-derived orientations and compatible labels. Outcomes are supported agreement (S), supported conflict (D) or unresolved (U). Stereochemical labels are assigned from copies of the unchanged native coordinates using RDKit 2024.03.4: sanitization, removal of existing stereo tags, `AssignStereochemistryFrom3D` and `AssignStereochemistry`. `FindPotentialStereo` identifies the potential units. All complete molecular-graph atom mappings preserve element, formal charge, isotope, aromaticity, total hydrogen count, radical count and every bond. Mapping enumeration uses a 1,048,576-match cap; a comparison is evaluated only when enumeration is complete. Tetrahedral labels are compared with neighbour-permutation parity, and E/Z labels with bond direction and substituent-reference changes accounted for. Coordinate comparisons use the same mapping: signed tetrahedral determinants and the relative directions of the two substituents projected perpendicular to the double-bond axis.

#### Local geometric support

A tetrahedral unit has three or four explicit neighbours. For centre-relative vectors *v_i_*, every three-neighbour determinant *d* = det(*v_i_, v_j_, v_k_*) must satisfy |*d*| *>* 0.1 Å^3^ and agree with the assigned orientation after accounting for neighbour order. With four neighbours, the four determinants must have alternating signs, placing the centre inside their tetrahedron. Pairwise handedness uses three vectors relative to the centre for three neighbours, or relative to the fourth neighbour for four neighbours. For a non-cumulated E/Z double bond *u*–*v*, every explicit substituent pair *i, k* defines *a* = *x_i_* − *x_u_*, *b* = *x_k_* − *x_v_*, *c* = *x_v_* − *x_u_* and *q* = (*a* × *c*) · (*b* × *c*). Its sign must agree with the E/Z label after accounting for the reference substituents. Both double-bond atoms and all directly attached explicit heavy-atom neighbours must have a maximum absolute distance ≤ 0.25 Å from their least-squares fitted plane. The fit requires at least four distinct atoms, a heavy-atom substituent at each end and a nondegenerate bond axis. For the centred *n* × 3 coordinate matrix *Y*, let *τ* = 64*ɛ*_mach_ max(*n,* 3) max(1*, ‖Y‖_F_*) in float64 arithmetic. The ordered singular values must satisfy *s*_2_ *> τ* and *s*_2_ − *s*_3_ *> τ*, and the bond-axis length must exceed *τ*, ensuring a unique fitted normal.

Each conflict witness requires agreement between the label comparison and the mapped coordinate comparison. D takes precedence when every complete mapping has at least one supported conflict. S requires complete supported assignments, the same canonical isomeric identity, and agreement between label and coordinate comparisons across the mapping set. The remaining potential-stereo pairs are U. S, D and U are mutually exclusive among valid pairs with detected potential tetrahedral or E/Z stereochemistry, and their percentages use this potential-stereo denominator. Unsupported stereo classes, including cumulated double-bond systems, preclude S; a supported conflict in another unit can still establish D. These rules retain the separate no-detected-potential-stereo category and unsupported-only cases of Supplementary Table 1a.

#### Analytic coordinate sensitivity

We bound the displacement of each atom by ‖Δ*x_i_ ‖*_2_ ≤ *δ*, using *δ* = 0, 0.001 and 0.01 Å. Graph labels and native-coordinate planarity tests remain fixed; the bound tests the stability of orientation signs. Put *ɛ* = 2*δ*. For any three centre-relative vectors, the determinant error is bounded by

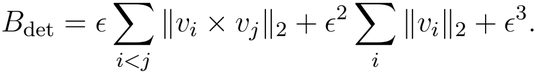

The tetrahedral sign is certified when |*d*| *> B*_det_, in addition to the native geometric requirements above. For the E/Z test, let *α* = *a* × *c* and *β* = *b* × *c*. The corresponding bounds are

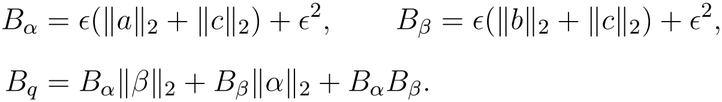

Each substituent-pair sign requires |*q*| *> B_q_*. For each *δ*, these bounds are evaluated on the unchanged native coordinates to identify stereochemical units with certified orientation signs. The retained evidence is then used to classify potential-stereo pairs as S, D or U according to the mapping rules above (Supplementary Table 1c).

#### Standardization

Agreement rates are also compared after descriptive standardization over common strata of tetrahedral-unit count (0, 1, 2, 3, ≥ 4) crossed with E/Z-feature presence, with fixed pooled weights. Unit counts use the mapped union of supported units under complete molecular-graph mappings, minimizing the (total, tetrahedral, E/Z) count vector lexicographically across mappings. Standardized differences condition on all positive-weight strata being represented in both compared models; missing-stratum sensitivity envelopes are reported alongside them in Supplementary Table 1b.

Native geometry was assessed by eight checks based on PoseBusters: bond lengths, bond angles, internal clashes, aromatic- and double-bond planarity, and three protein–ligand proximity or overlap checks.[31] The preprocessing sequence, assessability rules and all thresholds are given under “Native-pose geometry checks”.

### Qualification and chemical-space analyses

Fig. 4a and Supplementary Table 5 define four predicates after chemical validity: supported common identity (I), all eight geometry checks passing on both native poses (G), their same-attempt conjunction (Q), and Q with a dual hit (J). Identity qualification includes S and eligible pairs without detected potential stereochemistry. For I, Q and J, candidates are deduplicated by target pair and common complete identity after applying the predicate. G uses the ordered pair of recorded native identities, including partial or different assignments. The deduplicated count of J is the number of qualified dual hits. Full predicates and all-group counts appear in Supplementary Table 5.

Chemical-space summaries use all chemically valid source molecules. A molecular graph retains connectivity, formal charges and isotopes while omitting stereo labels; no tautomer or protonation normalization is applied. Panel-wide deduplication takes the lowest attempt identifier as representative. Molecular-property summaries are attempt-weighted; deduplicated summaries are identified separately. Scaffold counts use stereo-agnostic Bemis–Murcko frameworks, with an explicit acyclic category.[32] Morgan fingerprints (radius 2; 2,048 bits; chirality disabled) define Tanimoto similarity *T_ij_*.[33] Novelty is the share of distinct scaffolds (or molecular graphs) absent from the paired-training ligand reference set (Fig. 3c and Supplementary Table 8). Internal diversity in Fig. 3c, Supplementary Fig. 7f and the all-valid-attempt column of Supplementary Table 8a is 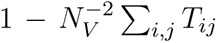 over all *N_V_* chemically valid attempts, including self-pairs and repeated identities. Supplementary Tables 8a and 8c also report diversity over distinct molecular graphs, using the mean off-diagonal similarity. SA uses the fragment/complexity score.[34] Qualified scaffold counts apply Q or J, and property-qualified candidates also apply the specified property screen. Generated-conformer intramolecular relaxation measures the MMFF94s energy decrease from hydrogen-only to all-atom local minimization per heavy atom; its retention criteria and the evaluated conformer populations are given under “Generated-conformer intramolecular relaxation energy” and in Supplementary Table 10. LaMGen contributes its single reconstructed free conformer; Graph-GA supplies molecular identities for evaluator-side conformer preparation.

Paired stereochemical and joint endpoints are defined for MolDuet, FuseDiff, Write-only, No-pooling and End-fusion, which natively generate separate conformations for the two pockets. Qualified dual hit rates state whether their denominator is all attempts or chemically valid attempts. As defined above, the reported count of qualified dual hits is the number of distinct complete isomeric identities among qualifying attempts within each target pair, summed across pairs. Repeated identities across different pairs remain separate pair-specific candidates. Scaffold–target-pair counts use the same within-pair

aggregation; Supplementary Table 8 additionally reports panel-wide distinct qualified scaffolds. DualDiff and SimpleFusion produce one internal conformer mapped to two frames, and Unadapted produces a single conformation; these three settings are evaluated in the generation and docking comparison without paired stereochemical or derived joint endpoints. Endpoints were computed from 21,200 evaluation records: 20,880 scheduled neural generation attempts and 320 Graph-GA selected outputs. LaMGen contributes chemical validity, redocking, molecular-property and generated-conformer relaxation-energy endpoints. Paired-native stereochemical agreement and the qualified dual hit endpoint derived from it are N/A for LaMGen and Graph-GA.

### Stereochemical coordination

The shared Hungarian permutation gives both branches the same atom correspondence; it does not itself choose a stereoisomer. The coordinate target is a paired three-dimensional structure in a fixed pocket frame. Let M be an orthogonal reflection, det(*M*) = −1, of the ligand. Internal ligand distances D are invariant to M. Even if a contextual scalar representation f is invariant under a joint reflection of ligand X and pocket P, its invariance does not extend to reflecting the ligand alone while holding the pocket fixed:

A constructive argument uses four labelled pocket atoms p_0_,…,p_3_ that are affinely independent. For a ligand atom x, subtracting its squared distance to p_0_ from the other squared distances gives

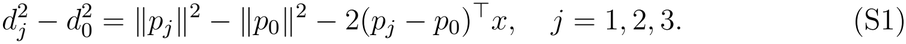

The three vectors p_j_−p_0_ span R^3^, so these equations determine x uniquely in the fixed pocket frame. A distinct reflected position cannot preserve all four distances. Applied to a ligand, cross-distances to a fixed, nondegenerate pocket can therefore resolve orientations that intraligand distances alone identify only up to reflection. The actual decoder computes context-dependent messages from ligand and pocket representations, which supply the adapter’s node and edge inputs.

The deployed FLOWR.ROOT checkpoint enables distance and cross-product features. The cross-product channel uses vector norms, ‖a × b‖, rather than a signed triple product. These norms are invariant under joint reflection. Their role is geometric representation; orientation information relative to a fixed pocket follows from the contextual conditioning described above. Consequently, the coordinate and ligand–pocket terms provide orientation-sensitive supervision without an extra chirality-label objective.

A coordinate diagnostic used the first S-classified MolDuet output containing a tetrahedral centre in each available target pair (109 pairs across DP-M and DP-E). Reflecting each ligand preserved internal distances to a maximum absolute error of 8.88e-16 Å; jointly reflecting the pocket preserved cross-distances to 1.78e-14 Å. Reflecting only the ligand changed ligand–pocket cross-distances by a median RMS amount of 2.24 Å. This directly verifies the geometric distinction in Eq. S1 on the project’s actual structures.

At a communication depth, collect the native node and edge features of each branch into *H_A_* and *H_B_*. Absorb symmetric pooling and shared node/edge updates into *U*, and the gated read into *R_A_*. At differentiable states, with the preceding shared state and *H_A_* held fixed,

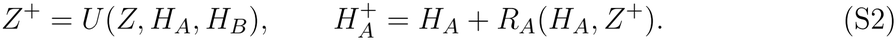

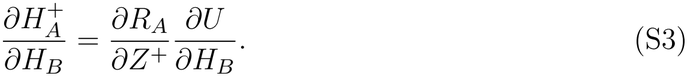

When the composed Jacobian in Eq. S3 is nonzero, branch-B context can change the intermediate representation used by branch A’s subsequent geometric layers. The same relation holds with A and B exchanged. Separate Euler updates therefore preserve branch-specific coordinate trajectories while allowing the learned vector fields to be coupled. The mean/absolute-difference pooling preserves target-exchange symmetry, and the branch-local residual read allows each pocket to retain its own conformational response. Intermediate exchange lets the orientation-sensitive supervision shape coordinated representations across the two contexts, and correlated initialization provides an additional common starting condition.

### Statistics

We resampled whole target pairs with replacement, sharing the sampled pair indices across models in 20,000 draws with seed 20261017. Percentile 95% intervals were computed for pooled yields, conditional MaxVina means and paired differences. All-attempt and conditional analyses use all 100 DP-M target pairs or all ten DP-E pairs, retaining the corresponding denominator within each resample.

Qualified-dual-hit ratios, structural medians and Spearman correlations used 20,000 whole-pair bootstrap draws (seed 20261017). Structural analyses retain all qualifying candidates from each resampled target pair.

Box plots show the median and interquartile range, with whiskers at the 5th and 95th percentiles; unless a caption states otherwise, points show the values beyond the whiskers, or all values for groups of at most 120.

### Stereochemical outcomes

Fig. 2b and Supplementary Fig. 2a plot the S, D and U compositions for MolDuet, FuseDiff and the three ablation settings with separate conformations, and Supplementary Table 1a lists the counts for both panels.

**Supplementary Fig. 2.**
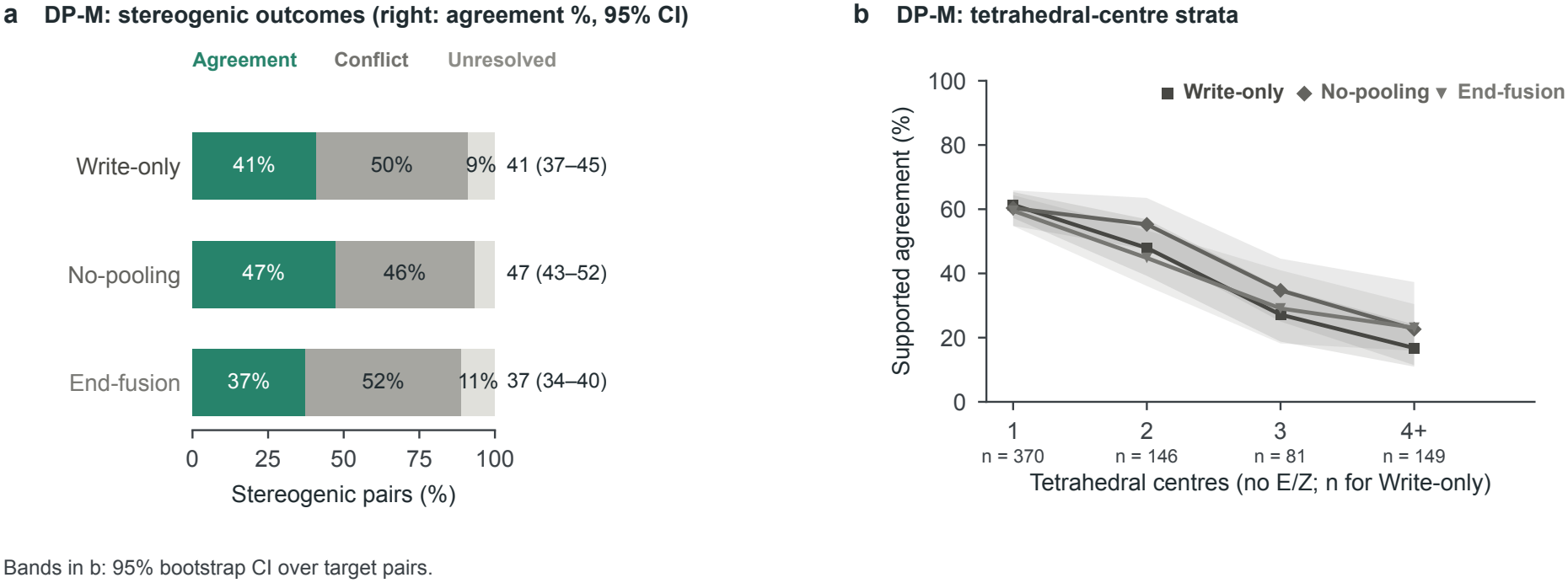
DP-M stereochemical outcomes for the ablation settings. a, S/D/U composition among chemically valid, potentially stereogenic pairs on DP-M for the three ablation settings. The right column gives the supported-agreement rate (S; percentage points, 95% bootstrap CI over target pairs). S requires supported agreement across every potential element; D requires a supported conflicting element under every admissible complete mapping; remaining pairs are U. b, Supported agreement on DP-M for the three ablation settings, stratified by mapped tetrahedral-centre count among pairs without potential E/Z elements. Lines connect the observed stratum rates, bands show 95% bootstrap CIs over target pairs, and the counts under the axis are the Write-only strata sizes.

**Supplementary Table 1a.**
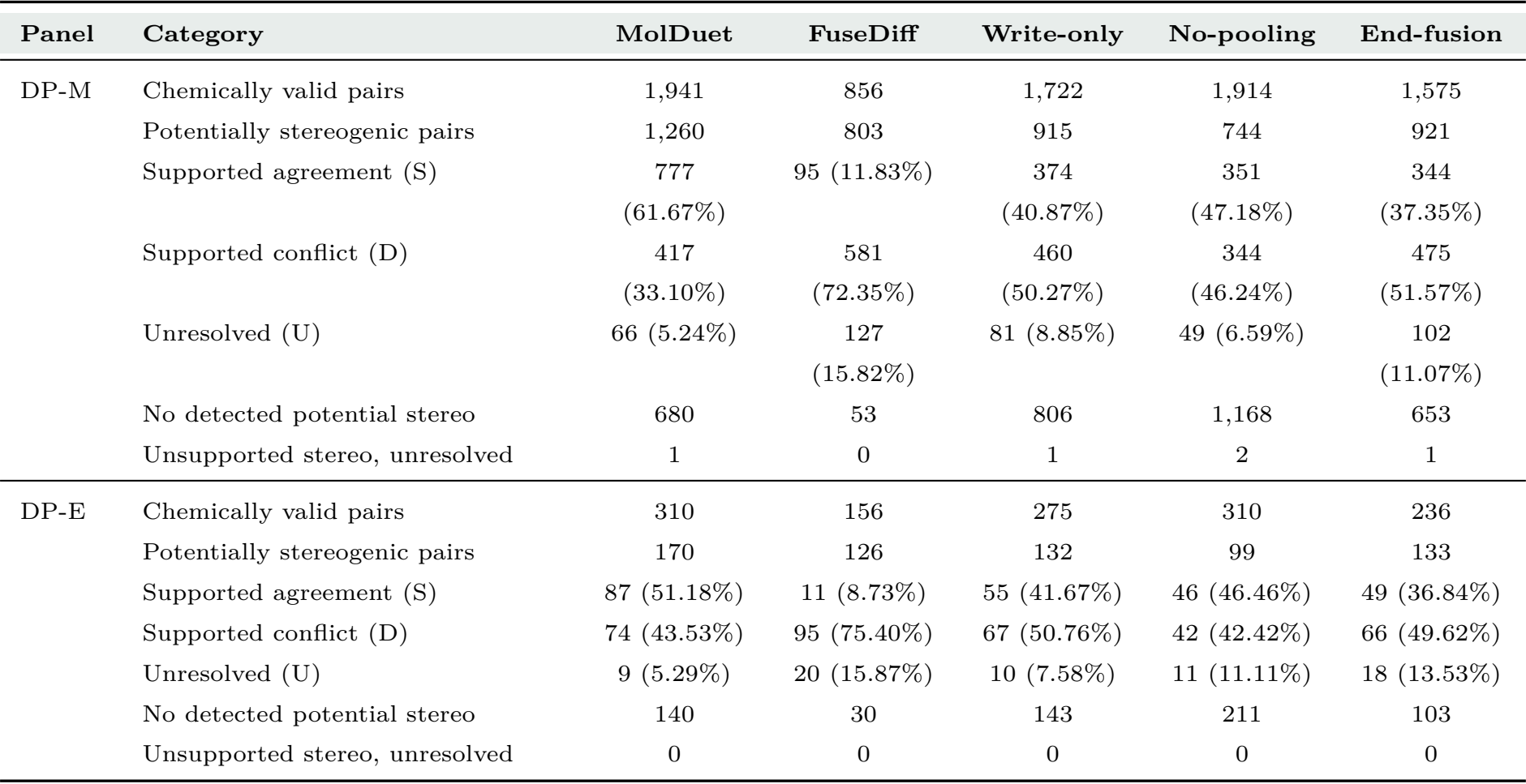
Stereochemical evidence among chemically valid native pairs. Each cell gives a count and, for S, D and U, the percentage of the panel’s chemically valid pairs with detected potential stereochemistry.

| **Panel** | **Category** | **MolDuet** | **FuseDiff** | **Write-only** | **No-pooling** | **End-fusion** |
|---|---|---|---|---|---|---|
| DP-M | Chemically valid pairs | 1,941 | 856 | 1,722 | 1,914 | 1,575 |
|  | Potentially stereogenic pairs | 1,260 | 803 | 915 | 744 | 921 |
|  | Supported agreement (S) | 777 (61.67%) | 95 (11.83%) | 374 (40.87%) | 351 (47.18%) | 344 (37.35%) |
|  | Supported conflict (D) | 417 (33.10%) | 581 (72.35%) | 460 (50.27%) | 344 (46.24%) | 475 (51.57%) |
|  | Unresolved (U) | 66 (5.24%) | 127 (15.82%) | 81 (8.85%) | 49 (6.59%) | 102 (11.07%) |
|  | No detected potential stereo | 680 | 53 | 806 | 1,168 | 653 |
|  | Unsupported stereo, unresolved | 1 | 0 | 1 | 2 | 1 |
| DP-E | Chemically valid pairs | 310 | 156 | 275 | 310 | 236 |
|  | Potentially stereogenic pairs | 170 | 126 | 132 | 99 | 133 |
|  | Supported agreement (S) | 87 (51.18%) | 11 (8.73%) | 55 (41.67%) | 46 (46.46%) | 49 (36.84%) |
|  | Supported conflict (D) | 74 (43.53%) | 95 (75.40%) | 67 (50.76%) | 42 (42.42%) | 66 (49.62%) |
|  | Unresolved (U) | 9 (5.29%) | 20 (15.87%) | 10 (7.58%) | 11 (11.11%) | 18 (13.53%) |
|  | No detected potential stereo | 140 | 30 | 143 | 211 | 103 |
|  | Unsupported stereo, unresolved | 0 | 0 | 0 | 0 | 0 |

Supplementary Table 1b compares the agreement rates after descriptive standardization over tetrahedral-centre count and E/Z presence; MolDuet’s DP-M agreement remains higher than that of End-fusion, Write-only and No-pooling under it.

**Supplementary Table 1b.** Standardization over common DP-M stereochemical strata.

| **Comparator** | **MolDuet (%)** | **Comparator (%)** | **Common n (MolDuet / control)** |
|---|---|---|---|
| FuseDiff | 60.32 | 16.34 | 1260 / 798 |
| Write-only | 62.30 | 37.57 | 1260 / 914 |
| No-pooling | 63.59 | 42.04 | 1260 / 736 |
| End-fusion | 60.95 | 36.84 | 1260 / 919 |

Strata, weights and unit counts follow “Evaluation metrics”. Standardized S-rate differences, MolDuet minus comparator, are given in percentage points (conditional 95% CI; missing-stratum sensitivity envelope; resamples with missing strata): FuseDiff: 43.99 (39.34–48.36; 39.28–48.39; 1,288/20,000); Write-only: 24.73 (20.42–28.98; 20.42–28.99; 90/20,000); No-pooling: 21.55 (16.48–26.24; 15.85–26.22; 1,906/20,000); End-fusion: 24.10 (20.00–28.35; 20.00–28.35; 47/20,000). Intervals use paired resamples containing observations for both models in every positive-weight stratum. For the sensitivity envelope, missing-stratum rates range over [0,1]; the 2.5th percentile of the resulting difference lower bounds and 97.5th percentile of its upper bounds describe missing-stratum uncertainty.

Supplementary Table 1c gives the S, D and U counts of Supplementary Table 1a at the three coordinate bounds.

**Supplementary Table 1c.** Coordinate-sensitivity classification. Each entry gives S / D / U counts; *N* is the fixed number of chemically valid pairs with detected potential tetrahedral or E/Z stereochemistry.

| **Panel** | **Model** | *N* | *δ* = 0 Å | 0.001 Å | 0.01 Å |
|---|---|---|---|---|---|
| DP-M | MolDuet | 1260 | 777 / 417 / 66 | 777 / 417 / 66 | 777 / 416 / 67 |
| DP-M | FuseDiff | 803 | 95 / 581 / 127 | 95 / 581 / 127 | 90 / 576 / 137 |
| DP-M | Write-only | 915 | 374 / 460 / 81 | 374 / 460 / 81 | 373 / 460 / 82 |
| DP-M | No-pooling | 744 | 351 / 344 / 49 | 351 / 344 / 49 | 351 / 344 / 49 |
| DP-M | End-fusion | 921 | 344 / 475 / 102 | 344 / 475 / 102 | 340 / 473 / 108 |
| DP-E | MolDuet | 170 | 87 / 74 / 9 | 87 / 74 / 9 | 87 / 74 / 9 |
| DP-E | FuseDiff | 126 | 11 / 95 / 20 | 11 / 95 / 20 | 11 / 94 / 21 |
| DP-E | Write-only | 132 | 55 / 67 / 10 | 55 / 67 / 10 | 55 / 67 / 10 |
| DP-E | No-pooling | 99 | 46 / 42 / 11 | 46 / 42 / 11 | 46 / 42 / 11 |
| DP-E | End-fusion | 133 | 49 / 66 / 18 | 49 / 66 / 18 | 49 / 66 / 18 |

All classifications are unchanged at 0.001 Å. At 0.01 Å, MolDuet retains all 777 DP-M and 87 DP-E S classifications; its S rates remain 61.67% and 51.18%. Across all five methods, 18 DP-M and one DP-E classifications move from S or D to U. The ordering of S rates is unchanged on both panels.

### Structural comparisons and case selection

The structural cohort comprised all MolDuet and End-fusion qualified dual hit candidates: 710/71 and 269/28 candidates in DP-M/DP-E. Molecule binaries are the original generated structures. Redocked coordinates were obtained by full redocking of the native conformers. The explicit original-to-PDBQT atom index maps recover the same heavy atoms from the first Vina MODEL. Native inputs match the original binary coordinates within PDBQT rounding (maximum 0.0005 Å per coordinate).

**Supplementary Table 2.** Complete qualified dual hit conformational cohorts. Values are medians unless counts or percentages are shown.

| **Metric** | **MolDuet DP-M** | **MolDuet DP-E** | **End-fusion DP-M** | **End-fusion DP-E** |
|---|---|---|---|---|
| Candidates | 710 | 71 | 269 | 28 |
| Eligible dihedral candidates | 644 | 69 | 249 | 27 |
| Native A–B RMSD (Å) | 0.91 | 1.18 | 1.21 | 1.11 |
| Redocked A–B RMSD (Å) | 1.20 | 1.56 | 1.53 | 1.66 |
| Native→redocked internal A (Å) | 0.54 | 0.92 | 1.02 | 1.40 |
| Native→redocked internal B (Å) | 0.63 | 0.70 | 1.25 | 1.43 |
| Native→redocked fixed frame A (Å) | 1.70 | 4.85 | 4.63 | 6.54 |
| Native→redocked fixed frame B (Å) | 2.32 | 1.41 | 5.40 | 1.91 |
| Maximum mapped dihedral change (°) | 69.23 | 82.05 | 107.47 | 102.10 |
| Both fixed-frame RMSDs ≤ 2 Å | 191/710 (26.90%) | 19/71 (26.76%) | 25/269 (9.29%) | 3/28 (10.71%) |

For the conformational cohorts in Supplementary Table 2, internal RMSD minimizes over proper rotations, translations and complete stereochemistry-preserving heavy-atom graph correspondences, with the same map criteria as the stereochemical comparisons above. Receptor-frame RMSD uses the same admissible maps with the receptor coordinates fixed. Correspondence enumeration is exhaustive below a 100,001-match limit; reaching that limit makes the comparison unavailable.

Mapped heavy-atom dihedral changes use RDKit’s frozen `Lipinski.RotatableBondSmarts`. For each eligible bond, every pair of explicit heavy-atom neighbours defines a dihedral. The bond value is the largest absolute circular difference over these endpoint pairs, in [0°,180°]. Among complete maps within 10^−7^ Å of the minimum proper-rotation RMSD, the descending vector of bond values is minimized lexicographically. One global map is used for all bonds. Each bond contributes once to the molecular mean; the molecular maximum is the maximum mapped heavy-atom dihedral change. A molecule without eligible bonds or with an undefined required dihedral has no dihedral statistic. The event *>* 30° is summarized among eligible candidates.

**Supplementary Table 2a.** Fixed-correspondence A–B RMSD in the DP-M pocket-swap cohorts.

| **Model** | **Candidates n** | **Median A–B alignment RMSD (Å)** |
|---|---|---|
| MolDuet | 710 | 0.92 |
| FuseDiff | 150 | 2.19 |

RMSD is calculated over all heavy atoms of the two native conformations used for pocket-swap scoring, minimizing over proper rigid rotations and translations while retaining their fixed atom correspondence. Each candidate contributes one value. The MolDuet cohort comprises its 710 qualified dual hits; the FuseDiff cohort comprises 150 control candidates. The table summarizes the candidate cohorts used in Fig. 4f.

The two DP-E cases in Fig. 5, Supplementary Fig. 4 and Supplementary Fig. 8 were selected from all 71 MolDuet qualified dual hit candidates. Among the 19 candidates retaining both native poses within 2 Å of the redocked pose in the fixed receptor frames, the first case was chosen as the one whose native A–B internal RMSD was closest to the cohort median; the second was chosen, from a different target pair, for the largest maximum mapped heavy-atom dihedral change. Identifiers resolved ties. The selected pairs are HAT1/TAS2R46 (PDB 9MJG/9W0U) and TAS2R43/CSR1 (PDB 9OXB/7WWD). Both use experimental holo structures. The latter combines a human receptor and a yeast protein and illustrates geometric adaptation across heterogeneous pockets. Population summaries retain the complete cohort independently of case selection; selection records are in Source Data.

Case views are orthographic projections of actual coordinates. Native heavy atoms are unchanged; thin redocking overlays remain in the original receptor frame. Putative hydrogen bonds from a ligand donor to a receptor acceptor require donor–acceptor distance ≤ 3.5 Å, hydrogen–acceptor distance ≤ 2.6 Å and donor–hydrogen–acceptor angle ≥ 120°. Ligand hydrogens are added for annotation. Typed donor/acceptor contacts within 3.5 Å without accepted directional hydrogen geometry, including receptor-donor contacts, are labelled polar contacts. Carbon–carbon proximity denotes ligand–receptor C···C distances ≤ 4.0 Å. Up to three distinct residues are labelled, prioritizing putative hydrogen bonds, polar contacts and carbon–carbon proximity, then increasing distance within each class. All detected contacts are retained.

**Supplementary Fig. 3.**
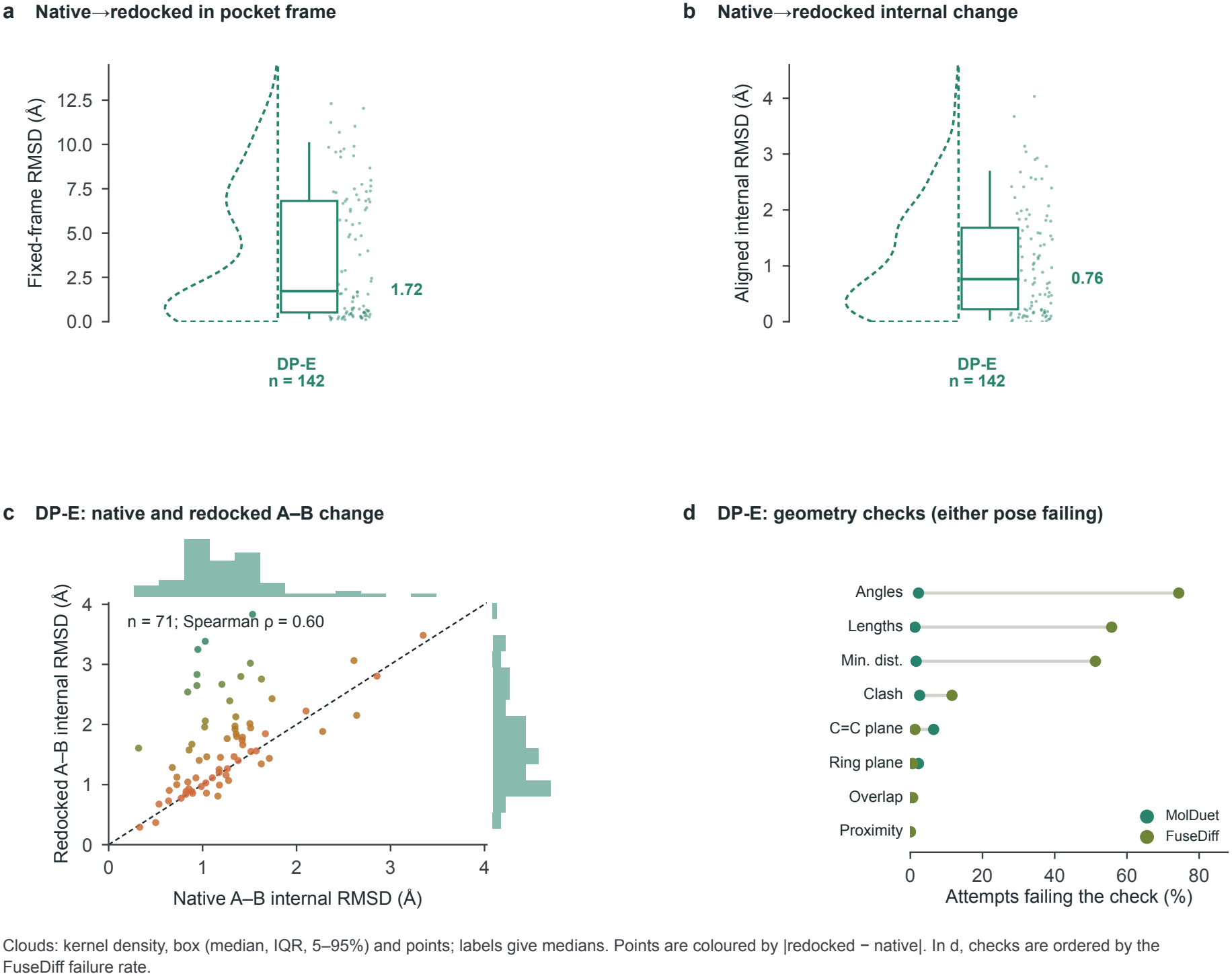
Native-to-redocked conformational changes and native geometry checks on DP-E. a,b, Native-to-redocked RMSD for each side in the receptor frame (a) or after internal alignment (b). c, Native versus redocked A–B internal RMSD for DP-E, with the descriptive Spearman correlation. d, Percentage of assessable DP-E MolDuet and FuseDiff attempts failing each geometry check on either native pose (Angles, bond angles; Lengths, bond lengths; Min. dist., minimum receptor distance; Clash, internal steric clash; C=C plane, double-bond planarity; Ring plane, aromatic-ring planarity; Overlap, receptor volume overlap; Proximity, pocket proximity), ordered by the FuseDiff failure rate. The cohort in a–c comprises 71 DP-E pair-specific, identity-deduplicated qualified dual hit candidates; panels a and b include two sides per candidate. Panel d uses all DP-E attempts (MolDuet 310, FuseDiff 156) and, for each check, the attempts with assessable values on both sides as its denominator. In a and b each cloud shows a kernel-density estimate, a box (median, interquartile range, 5th–95th percentiles) and the observed points (all values up to 110, otherwise a random subset of 110); labels give medians. In c, points are DP-E candidates coloured by |redocked − native| with marginal histograms. In d, bond length, angle and internal-clash checks use a sanitized molecular copy with stereo labels assigned from the retained 3D coordinates; aromatic and double-bond planarity require the maximum absolute distance from a fitted plane to be at most 0.25 Å, and supported potential E/Z elements receive individual planarity checks.

### Representative DP-E binding conformations

**Supplementary Fig. 4.**
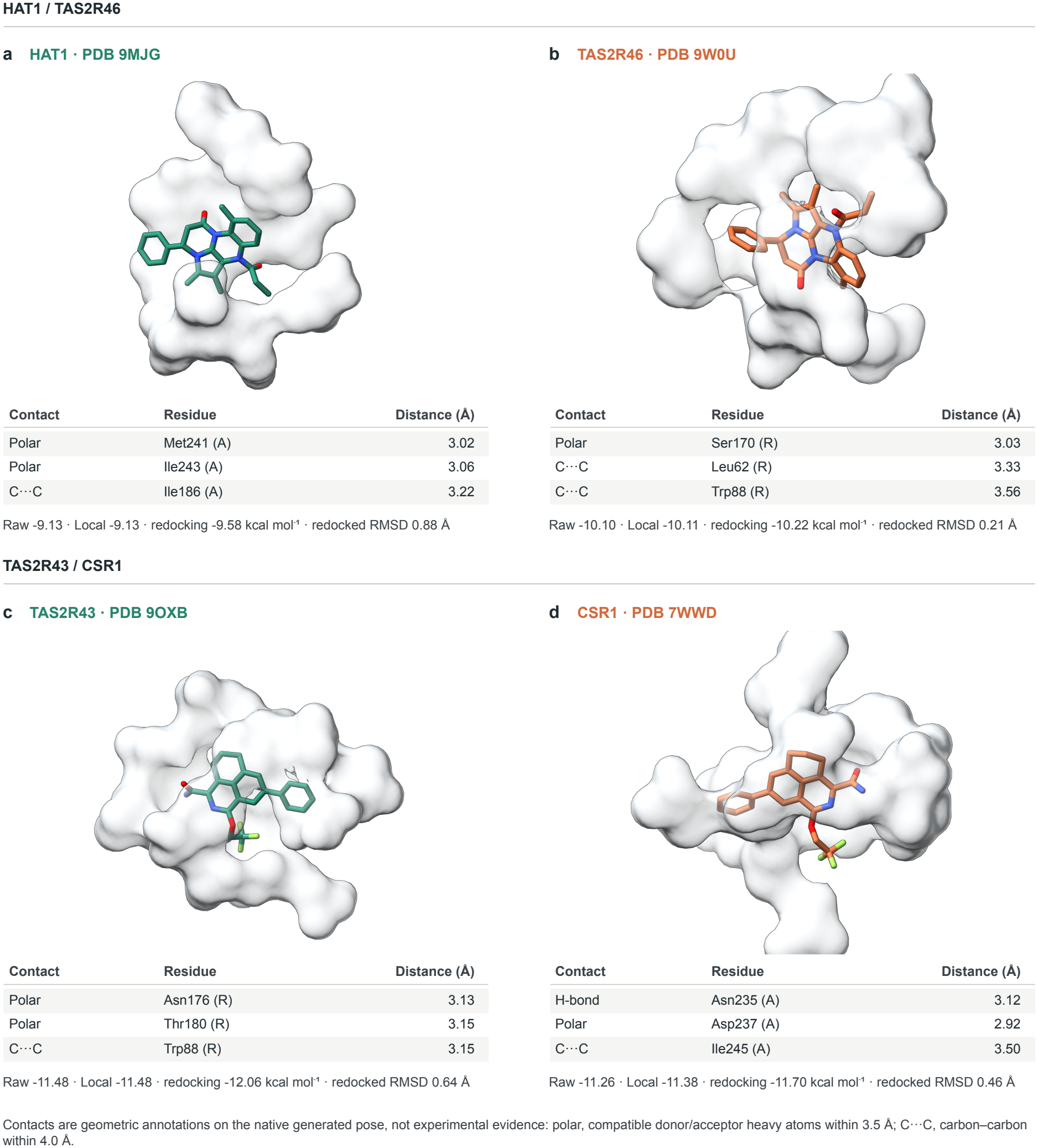
Pocket contacts in the DP-E cases. a,b, HAT1/TAS2R46 (PDB 9MJG/9W0U). c,d, TAS2R43/CSR1 (PDB 9OXB/7WWD). Each panel shows the native ligand in its receptor frame with a cutaway van der Waals pocket envelope; the table lists the displayed contacts on the native generated pose, with the receptor residue (chain) and heavy-atom distance. Polar contacts are compatible donor/acceptor heavy-atom pairs within 3.5 Å (including the receptor-donor direction); H-bond is an angle-qualified putative hydrogen bond from ligand donor to receptor acceptor (constructed hydrogen–acceptor distance ≤2.6 Å, donor–hydrogen–acceptor angle ≥120^◦^); C· · · C is a carbon–carbon proximity within 4.0 Å, not a hydrophobic assignment. The contacts are geometric annotations, not experimental interaction evidence. Below each table: native score-only, local-minimization and redocking scores (kcal mol^−1^) and the receptor-frame native-to-redocked RMSD.

#### Computational cost

Batch sizes are calibrated to target the highest generation throughput of each of the four models on a single RTX 4090 GPU. Complete generation calls are timed synchronously with models and conditioning inputs resident on one preselected target pair per panel; total measured generation time is divided by the total number of generation attempts. Supplementary Table 3 reports the measured per-attempt times for the four models. Graph-GA uses 24 CPU workers for the search; its 41,118.74 s total search time corresponds to 128.50 s per selected candidate across 320 candidates. Supplementary Fig. 5 records the training costs separately: the logged wall time and allocated GPU-hours of the two MolDuet training stages, and the peak per-worker memory of MolDuet and the matched-schedule End-fusion comparator.

**Supplementary Fig. 5.**
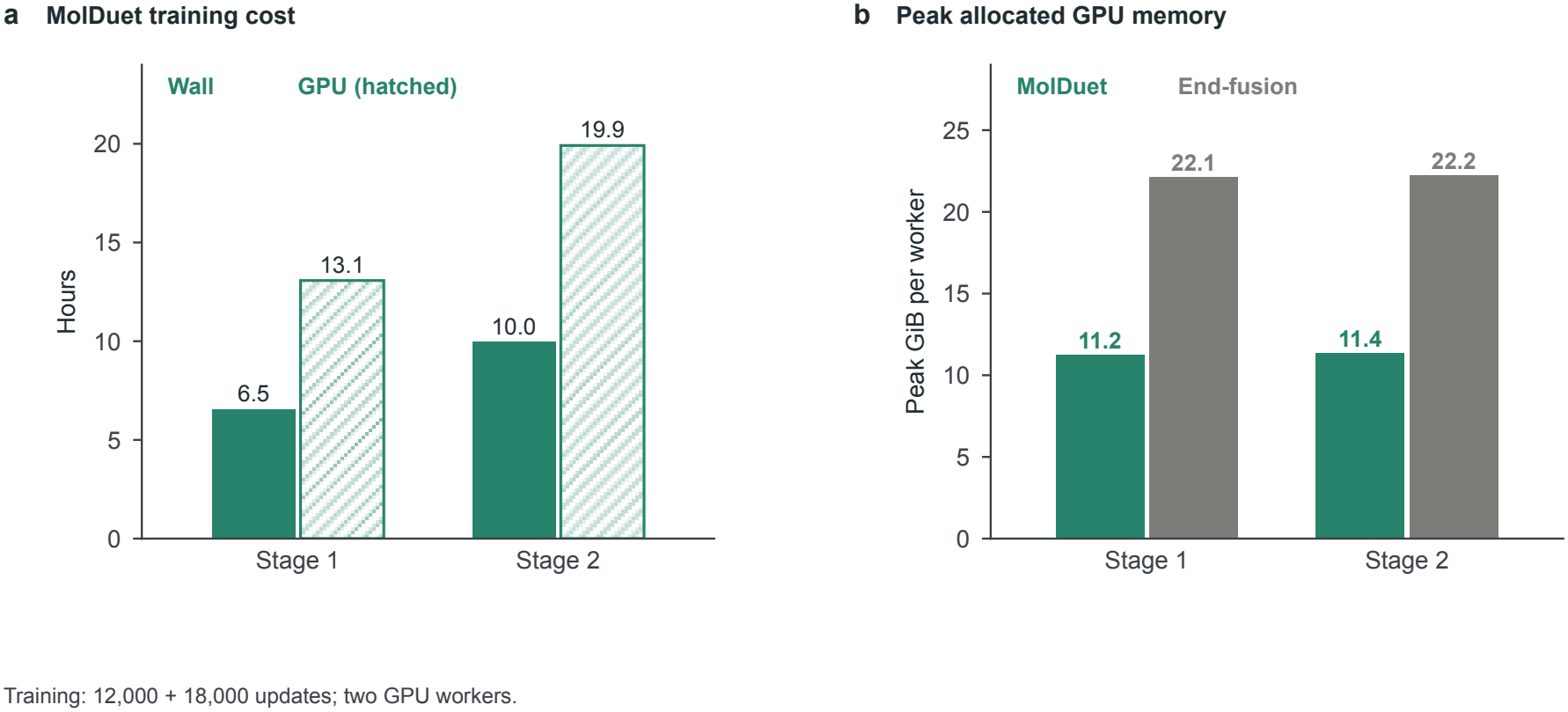
Recorded computational costs. a, Logged wall time (solid) and allocated GPU-hours (hatched) for MolDuet initial optimization and joint fine-tuning. b, Peak per-worker allocated memory for MolDuet and the matched-schedule End-fusion comparator, using two GPU workers for 12,000 and 18,000 updates. Wall time includes scheduled validation, checkpointing and monitoring.

**Supplementary Table 3.**
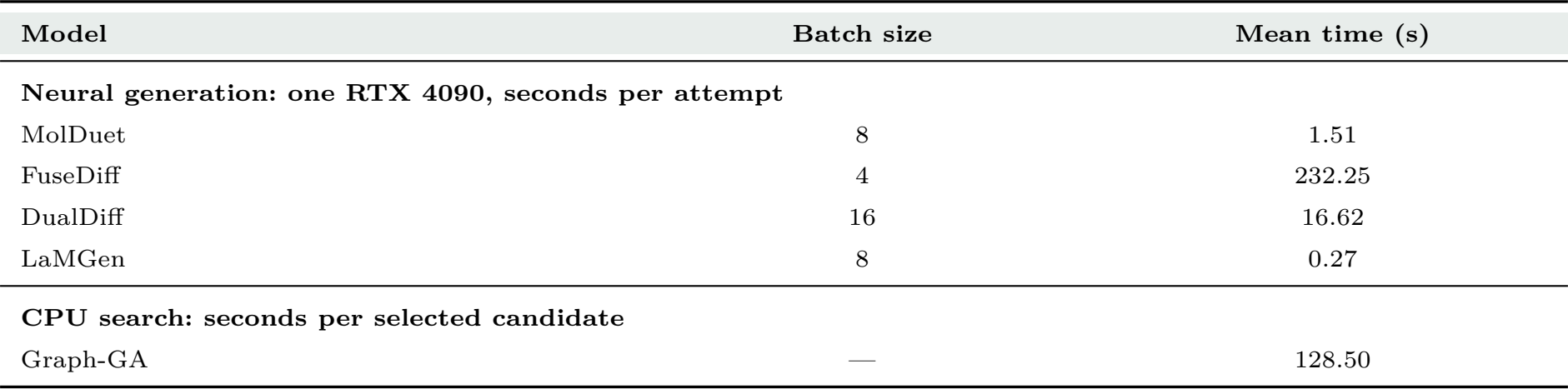
Generation and search costs.

Neural generation is timed with synchronized complete generation calls after the model and conditioning inputs are resident on one RTX 4090. All four models use PyTorch 2.5.1 and float32 with TF32 disabled. Each tested size receives one complete warmup generation call followed by two pilot batches; observed peak reserved memory must not exceed 90% of device capacity. For each model, the smallest admissible tested size attaining at least 95% of the best calibration throughput is selected. The batch is halved if required to fit either selected input; both inputs are measured at the resulting common batch size. The timing scope includes the full sampling trajectory and excludes model loading, conditioning preprocessing, molecular reconstruction, redocking and file export. Graph-GA elapsed time runs from the first initial-population proposal to completion of final candidate selection for the target pairs, including the 128 initial and 384 evolved evaluations per pair, search redocking scoring and selection. Target pairs run sequentially with 24 parallel CPU workers within each pair. Its total search time is divided by 320 selected candidates; independent final redocking evaluation, initial input preparation and resource-queue time are excluded.

### Complete performance and ablation comparisons

#### Three-stage pose-score evaluation

**Supplementary Table 4.** Non-positive raw-pose, bounded-local and redocking scores. Values are means (n), in kcal mol^−1^.

| **Model / panel** | **Raw-pose mean (n)** | **Bounded-local mean (n)** | **Redocking mean (n)** |
|---|---|---|---|
| MolDuet / DP-M | -7.539 (1,742) | -7.660 (1,745) | -8.567 (1,938) |
| FuseDiff / DP-M | -5.196 (685) | -5.652 (700) | -8.583 (850) |
| DualDiff / DP-M | -3.888 (1,040) | -4.484 (1,143) | -7.998 (1,731) |
| LaMGen / DP-M | — | — | -7.491 (1,813) |
| Write-only / DP-M | -7.142 (1,415) | -7.266 (1,422) | -8.553 (1,720) |
| Unadapted / DP-M | — | — | -7.705 (1,835) |
| No-pooling / DP-M | -7.081 (1,562) | -7.198 (1,565) | -8.361 (1,902) |
| End-fusion / DP-M | -7.031 (1,374) | -7.162 (1,379) | -8.488 (1,574) |
| SimpleFusion / DP-M | -5.830 (1,524) | -6.331 (1,540) | -8.256 (1,897) |
| MolDuet / DP-E | -8.157 (304) | -8.252 (304) | -9.101 (310) |
| FuseDiff / DP-E | -5.489 (141) | -6.046 (146) | -8.842 (156) |
| DualDiff / DP-E | -5.423 (161) | -5.765 (174) | -8.495 (290) |
| LaMGen / DP-E | — | — | -7.552 (289) |
| Graph-GA / DP-E | — | — | -8.247 (320) |
| Write-only / DP-E | -7.660 (245) | -7.754 (245) | -9.032 (275) |
| Unadapted / DP-E | — | — | -8.327 (311) |
| No-pooling / DP-E | -7.456 (272) | -7.529 (272) | -8.835 (310) |
| End-fusion / DP-E | -7.465 (222) | -7.576 (222) | -8.941 (236) |
| SimpleFusion / DP-E | -5.909 (263) | -6.357 (267) | -8.551 (307) |

Each target side independently includes successful finite MaxVina scores ≤ 0. Parentheses report the number of attempts meeting this criterion for that side. Zero is included.

In this table, MaxVina is the less favourable of the two target scores. Raw-pose scoring uses the generated heavy-atom coordinates; bounded-local scoring follows Supplementary Table 6; redocking scores come from full Vina redocking. Means and sample counts are calculated separately for each side under the stated inclusion rule. Supplementary Table 5 reports hit rate per attempt over all generation attempts and hit rate per valid molecule over chemically valid attempts, using the same dual hit count. Means over all successful scores, including positive values, are given for raw-pose and bounded-local scoring in Supplementary Table 6 and for redocking in Supplementary Table 5. Supplementary Table 7 reports threshold sensitivity.

#### Redocking input preparation

The input routes are specified by method. MolDuet, Write-only, No-pooling and End-fusion decode the predicted atom, charge and bond categories with their generated A/B

coordinates; FuseDiff uses its official atom-and-bond reconstruction with the two generated coordinate sets. DualDiff reconstructs the graph from its predicted atom classes and coordinates using the official reconstruction routine and the evaluator’s tetravalent-nitrogen charge rule. Its single internal conformer is mapped to the two receptor frames using the saved rigid transform. SimpleFusion uses its decoded FLOWR.ROOT conformer in those same two frames. Unadapted uses the original decoded conformer from its selected source pocket for both receptor searches. Recorded decoder stereochemical assignments are retained for redocking preparation.

For these eight settings, RDKit hydrogen addition preserves decoded heavy-atom coordinates, followed by Meeko 0.5.1[35] preparation with rigid macrocycles; input conformers undergo neither embedding nor force-field minimization. The LaMGen and Graph-GA input routes and all redocking parameters follow the Supplementary Methods. Per-side redocking seeds and receptor coordinates are specified in the released evaluation inputs.

#### Generation performance and component comparisons

Supplementary Tables 5 and 6 compare the baselines and component ablations on their applicable endpoints, and Supplementary Fig. 6 shows the dual hit comparison for MolDuet, FuseDiff, LaMGen, DualDiff and SimpleFusion. Variant definitions, atom-count rules and anchor handling follow “Compared methods and attempt budgets”, and the predicates follow “Qualification and chemical-space analyses”. In panel ii of Supplementary Table 5, valid outputs require chemically valid molecules on both native sides and are deduplicated with a molecular-graph key within each target pair; a strict dual hit applies I and a dual hit within one attempt, and criterion (d) is the qualified dual hit.

**Supplementary Table 5a.**
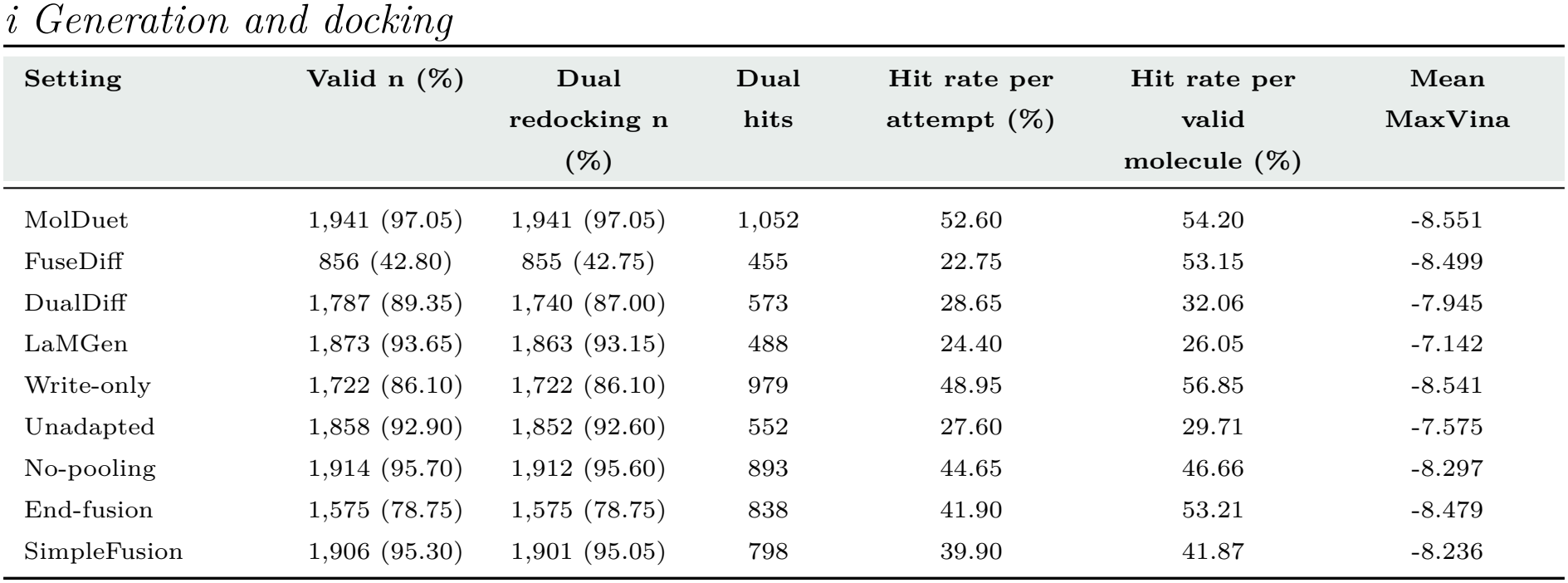
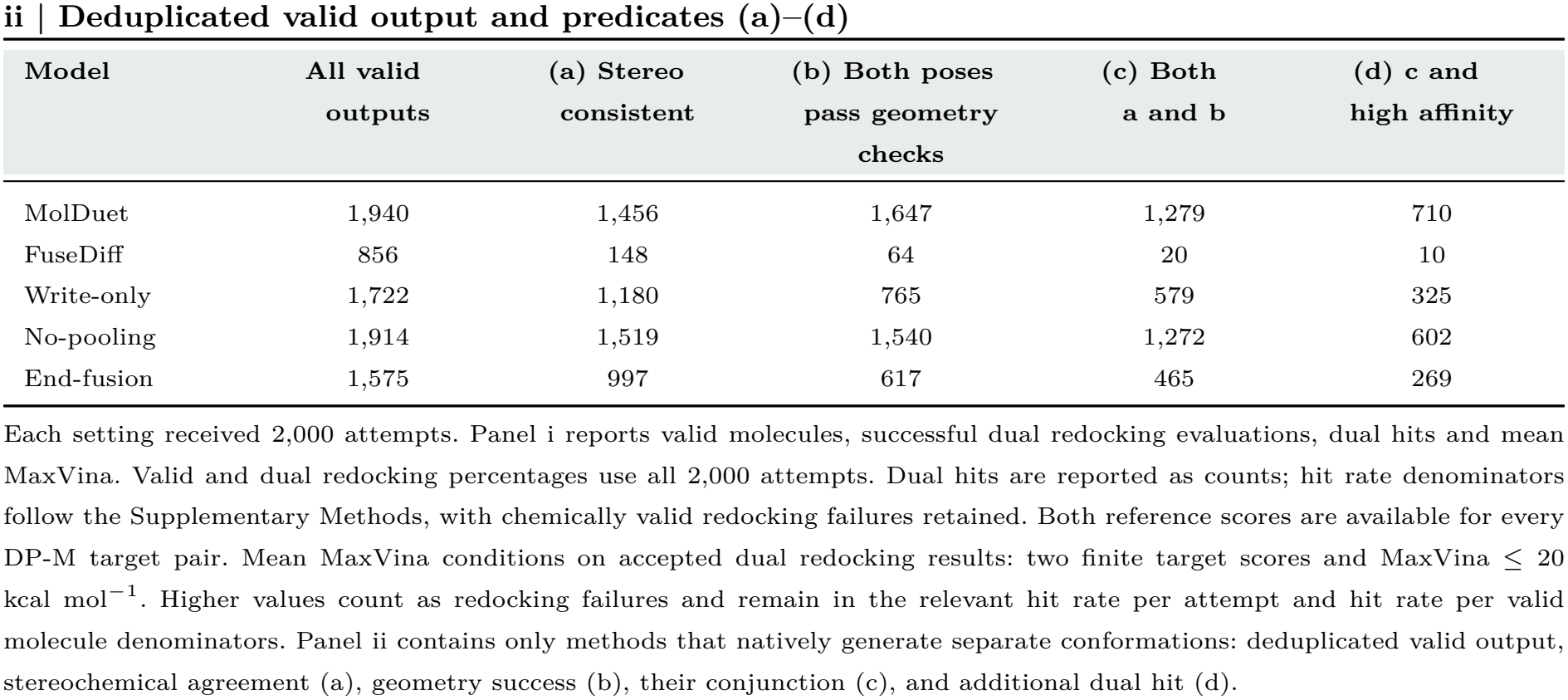
Complete DP-M comparison.

| **Setting** | **Valid n (%)** | **Dual redocking n (%)** | **Dual hits** | **Hit rate per attempt (%)** | **Hit rate per valid molecule (%)** | **Mean MaxVina** |
|---|---|---|---|---|---|---|
| MolDuet | 1,941 (97.05) | 1,941 (97.05) | 1,052 | 52.60 | 54.20 | -8.551 |
| FuseDiff | 856 (42.80) | 855 (42.75) | 455 | 22.75 | 53.15 | -8.499 |
| DualDiff | 1,787 (89.35) | 1,740 (87.00) | 573 | 28.65 | 32.06 | -7.945 |
| LaMGen | 1,873 (93.65) | 1,863 (93.15) | 488 | 24.40 | 26.05 | -7.142 |
| Write-only | 1,722 (86.10) | 1,722 (86.10) | 979 | 48.95 | 56.85 | -8.541 |
| Unadapted | 1,858 (92.90) | 1,852 (92.60) | 552 | 27.60 | 29.71 | -7.575 |
| No-pooling | 1,914 (95.70) | 1,912 (95.60) | 893 | 44.65 | 46.66 | -8.297 |
| End-fusion | 1,575 (78.75) | 1,575 (78.75) | 838 | 41.90 | 53.21 | -8.479 |
| SimpleFusion | 1,906 (95.30) | 1,901 (95.05) | 798 | 39.90 | 41.87 | -8.236 |
| **Model** | **All valid outputs** | **(a) Stereo consistent** | **(b) Both poses pass geometry checks** | **(c) Both a and b** | **(d) c and high affinity** |  |
| MolDuet | 1,940 | 1,456 | 1,647 | 1,279 | 710 |  |
| FuseDiff | 856 | 148 | 64 | 20 | 10 |  |
| Write-only | 1,722 | 1,180 | 765 | 579 | 325 |  |
| No-pooling | 1,914 | 1,519 | 1,540 | 1,272 | 602 |  |
| End-fusion | 1,575 | 997 | 617 | 465 | 269 |  |

Each setting received 2,000 attempts. Panel i reports valid molecules, successful dual redocking evaluations, dual hits and mean MaxVina. Valid and dual redocking percentages use all 2,000 attempts. Dual hits are reported as counts; hit rate denominators follow the Supplementary Methods, with chemically valid redocking failures retained. Both reference scores are available for every DP-M target pair. Mean MaxVina conditions on accepted dual redocking results: two finite target scores and MaxVina ≤ 20 kcal mol<sup>−1</sup>. Higher values count as redocking failures and remain in the relevant hit rate per attempt and hit rate per valid molecule denominators. Panel ii contains only methods that natively generate separate conformations: deduplicated valid output, stereochemical agreement (a), geometry success (b), their conjunction (c), and additional dual hit (d).

**Supplementary Table 5b.** Complete DP-E comparison.

| *i Generation and docking* |  |  |  |  |  |  |
| **Setting** | **Valid n (%)** | **Dual redocking n (%)** | **Dual hits** | **Hit rate per attempt (%)** | **Hit rate per valid molecule (%)** | **Mean MaxVina** |
|---|---|---|---|---|---|---|
| MolDuet | 310 (96.88) | 310 (96.88) | 125 | 39.06 | 40.32 | -9.101 |
| FuseDiff | 156 (48.75) | 156 (48.75) | 59 | 18.44 | 37.82 | -8.842 |
| DualDiff | 293 (91.56) | 290 (90.63) | 99 | 30.94 | 33.79 | -8.495 |
| LaMGen | 291 (90.94) | 290 (90.63) | 44 | 13.75 | 15.12 | -7.524 |
| Graph-GA | 320 (100.00) | 320 (100.00) | 63 | 19.69 | 19.69 | -8.247 |
| Write-only | 275 (85.94) | 275 (85.94) | 119 | 37.19 | 43.27 | -9.032 |
| Unadapted | 312 (97.50) | 311 (97.19) | 90 | 28.13 | 28.85 | -8.327 |
| No-pooling | 310 (96.88) | 310 (96.88) | 117 | 36.56 | 37.74 | -8.835 |
| End-fusion | 236 (73.75) | 236 (73.75) | 100 | 31.25 | 42.37 | -8.941 |
| SimpleFusion | 310 (96.88) | 307 (95.94) | 98 | 30.63 | 31.61 | -8.551 |
| **ii \| Deduplicated valid output and predicates (a)–(d)** |  |  |  |  |  |  |
| **Model** | **All valid outputs** | **(a) Stereo consistent** | **(b) Both poses pass geometry checks** | **(c) Both a and b** | **(d) c and high affinity** |  |
| MolDuet | 310 | 227 | 266 | 202 | 71 |  |
| FuseDiff | 156 | 41 | 21 | 11 | 3 |  |
| Write-only | 275 | 198 | 111 | 86 | 38 |  |
| No-pooling | 310 | 257 | 254 | 218 | 80 |  |
| End-fusion | 236 | 152 | 89 | 62 | 28 |  |

Each neural setting received 320 generation attempts; Graph-GA contributes 320 final selected slots. All DP-E references are complete. Panel definitions and metric applicability are identical to Supplementary Table 5a. MaxVina is the less favourable signed redocking score, max(*E<sub>A</sub>*, *E<sub>B</sub>*), in kcal mol<sup>−1</sup>; lower is better. The number of qualified dual hits is obtained by deduplicating complete supported common identities within each target pair and summing the resulting counts across pairs. Hit rate per attempt and hit rate per valid molecule follow the definitions under “Evaluation metrics”.

**Supplementary Table 6a.** All successful raw-pose and bounded-local scores on DP-M.

| **Setting** | **Raw-pose score** | **Bounded-local score** |
|  | **Mean / median / n** | **Mean / median / n** |
|---|---|---|
| MolDuet | -3.940 / -7.571 / 1,833 | -4.085 / -7.694 / 1,833 |
| FuseDiff | 0.982 / -4.697 / 838 | 0.378 / -5.395 / 838 |
| DualDiff | 1.558 / -2.208 / 1,646 | 0.535 / -3.343 / 1,646 |
| LaMGen | — | — |
| Write-only | -3.274 / -7.064 / 1,530 | -3.446 / -7.172 / 1,530 |
| Unadapted | — | — |
| No-pooling | -3.580 / -7.040 / 1,665 | -3.737 / -7.148 / 1,665 |
| End-fusion | -3.989 / -6.995 / 1,460 | -4.190 / -7.117 / 1,460 |
| SimpleFusion | -3.575 / -5.757 / 1,674 | -4.167 / -6.370 / 1,674 |

**Supplementary Table 6b.** All successful raw-pose and bounded-local scores on DP-E.

| **Setting** | **Raw-pose score** | **Bounded-local score** |
|  | **Mean / median / n** | **Mean / median / n** |
|---|---|---|
| MolDuet | -8.157 / -8.189 / 304 | -8.252 / -8.241 / 304 |
| FuseDiff | -4.499 / -5.701 / 156 | -5.270 / -6.286 / 156 |
| DualDiff | 2.932 / -2.608 / 279 | 2.004 / -3.772 / 279 |
| LaMGen | — | — |
| Graph-GA | — | — |
| Write-only | -7.572 / -7.677 / 246 | -7.665 / -7.755 / 246 |
| Unadapted | — | — |
| No-pooling | -7.456 / -7.441 / 272 | -7.529 / -7.546 / 272 |
| End-fusion | -7.355 / -7.324 / 224 | -7.466 / -7.364 / 224 |
| SimpleFusion | -5.108 / -5.725 / 292 | -5.620 / -6.391 / 292 |

Each entry gives mean / median / n. Scores are in kcal mol<sup>−1</sup>. Within each model, dataset and stage, all successful finite dual MaxVina scores enter the mean, median and sample count, including positive, zero and negative values. Raw-pose and bounded-local cohorts are summarized independently. Counts refer to scored attempts, not unique molecules or dual hits. Unadapted has one native pocket pose, so dual raw/local scores are not applicable (—). LaMGen generates a free conformer and Graph-GA selects molecular identities; receptor-frame native raw/local scores are also not applicable (—) for these methods. DualDiff and SimpleFusion evaluate their shared internal conformer after mapping into each pocket.
Raw-pose scoring preserves the original heavy-atom coordinates. Bounded-local refinement and its acceptance criteria follow “Evaluation metrics”; if no update is accepted, the raw pose is retained.

**Supplementary Fig. 6.**
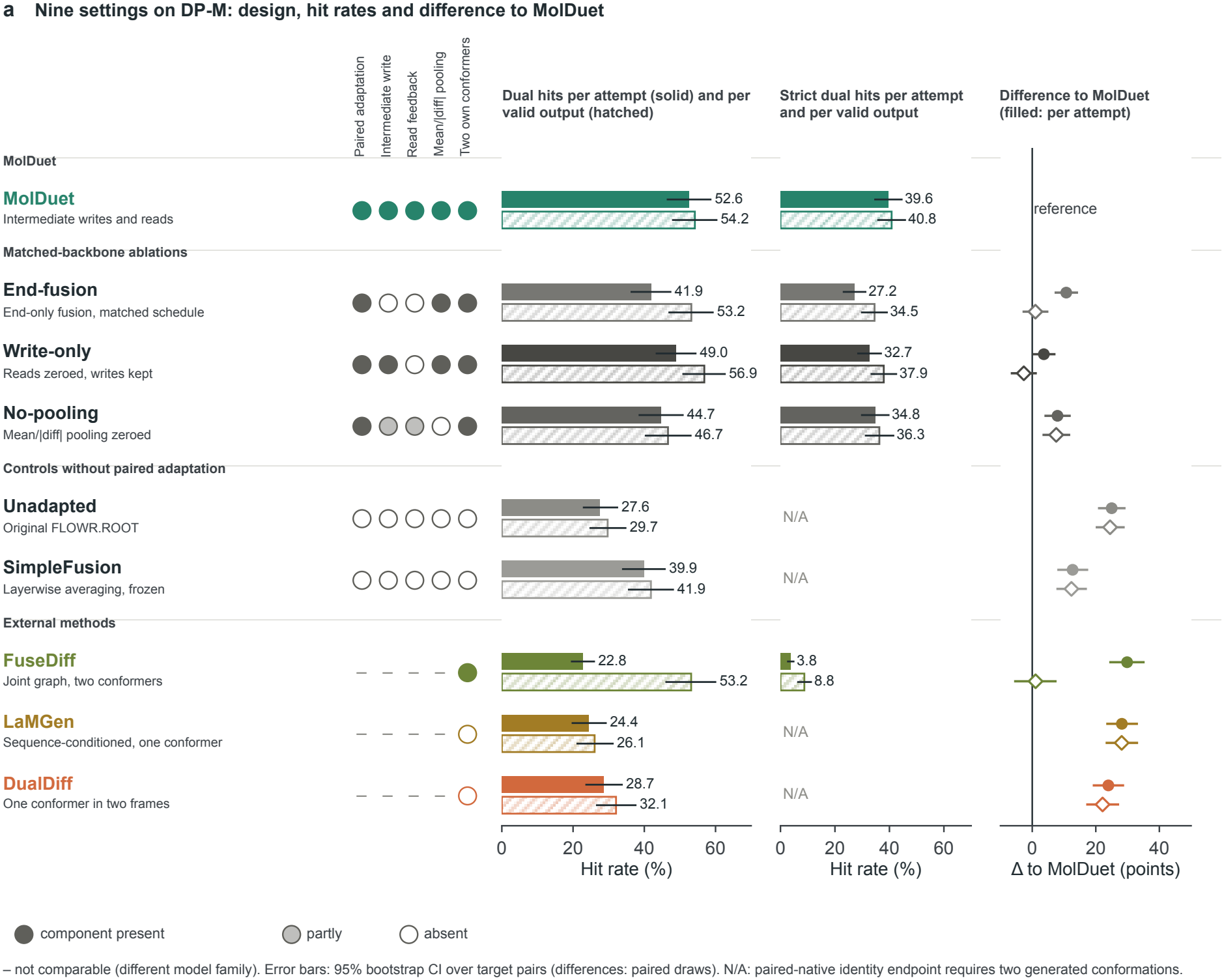
Nine-setting DP-M comparison. Rows are the nine DP-M settings, grouped into MolDuet, matched-backbone ablations (End-fusion, Write-only, No-pooling), controls without paired adaptation (Unadapted, SimpleFusion) and external methods (FuseDiff, LaMGen, DualDiff). Design matrix (left): filled circle, component present; light circle, present in part; open circle, absent; dash, not comparable across model families. End-fusion replaces intermediate adapters with end-only fusion; Write-only zeroes the node and edge read increments while keeping writes; No-pooling zeroes the mean and absolute-difference target-pooling channels; Unadapted is the unadapted single-target FLOWR.ROOT; SimpleFusion averages features layerwise on the frozen backbone and shares one internal conformation across the two frames; LaMGen generates one free conformer and DualDiff one internal conformer represented in two receptor frames. Bars show the hit rate per attempt (solid; denominator, all 2,000 generation attempts) and per valid molecule (hatched; denominator, chemically valid attempts) for the dual hit endpoint and for strict dual hit, which requires the same attempt to achieve a dual hit and supported common native identity. The numerator is identical for the two denominator variants of each endpoint. Error bars are percentile 95% intervals from 20,000 whole-target-pair bootstrap draws over 100 pairs (seed 20261017). Supported common identity comprises stereochemically supported agreement or a fully matched identity with no detected potential stereo elements and no unsupported stereo class; the paired-native identity endpoint is N/A for settings that do not generate two conformations. Right, MolDuet minus each comparator for hit rate per attempt (filled) and per valid molecule (open), in percentage points with 95% intervals from the same bootstrap draws (each setting uses its own successful-score cohort); positive values favour MolDuet.

Supplementary Table 7 reports the accepted dual redocking counts and mean MaxVina at upper bounds of 10, 20 and 50 kcal mol^−1^, applied uniformly across methods. Dual hit counts and both hit rates are identical across the three bounds for every method, and all 220 target-specific reference endpoints meet each bound.

**Supplementary Table 7.** Mean MaxVina and accepted dual redocking counts under three upper bounds.

| **Method** | ≤ 10 | ≤ 20 **(primary)** | ≤ 50 |
|---|---|---|---|
| **DP-M** |  |  |  |
| MolDuet | -8.551 (1,941) | -8.551 (1,941) | -8.551 (1,941) |
| FuseDiff | -8.521 (854) | -8.499 (855) | -8.457 (856) |
| DualDiff | -7.945 (1,740) | -7.945 (1,740) | -7.945 (1,740) |
| LaMGen | -7.257 (1,853) | -7.142 (1,863) | -7.047 (1,867) |
| Write-only | -8.541 (1,722) | -8.541 (1,722) | -8.541 (1,722) |
| Unadapted | -7.589 (1,851) | -7.575 (1,852) | -7.552 (1,853) |
| No-pooling | -8.307 (1,911) | -8.297 (1,912) | -8.297 (1,912) |
| End-fusion | -8.479 (1,575) | -8.479 (1,575) | -8.479 (1,575) |
| SimpleFusion | -8.236 (1,901) | -8.236 (1,901) | -8.236 (1,901) |
| **DP-E** |  |  |  |
| MolDuet | -9.101 (310) | -9.101 (310) | -9.101 (310) |
| FuseDiff | -8.842 (156) | -8.842 (156) | -8.842 (156) |
| DualDiff | -8.495 (290) | -8.495 (290) | -8.495 (290) |
| LaMGen | -7.524 (290) | -7.524 (290) | -7.524 (290) |
| Graph-GA | -8.247 (320) | -8.247 (320) | -8.247 (320) |
| Write-only | -9.032 (275) | -9.032 (275) | -9.032 (275) |
| Unadapted | -8.327 (311) | -8.327 (311) | -8.327 (311) |
| No-pooling | -8.835 (310) | -8.835 (310) | -8.835 (310) |
| End-fusion | -8.941 (236) | -8.941 (236) | -8.941 (236) |
| SimpleFusion | -8.551 (307) | -8.551 (307) | -8.551 (307) |

Values are mean MaxVina (accepted dual redocking count). Scores and bounds are in kcal mol<sup>−1</sup>. Each method uses the same fixed generation outputs and target reference scores at all three bounds; molecular validity and both dual hit denominators are unchanged. Molecular-property and paired-native identity/geometry populations are defined independently of this redocking acceptance rule. Graph-GA is evaluated only on DP-E. Source Data retain the full per-attempt scores.

#### Chemical-space and native-geometry analysis

**Supplementary Fig. 7.**
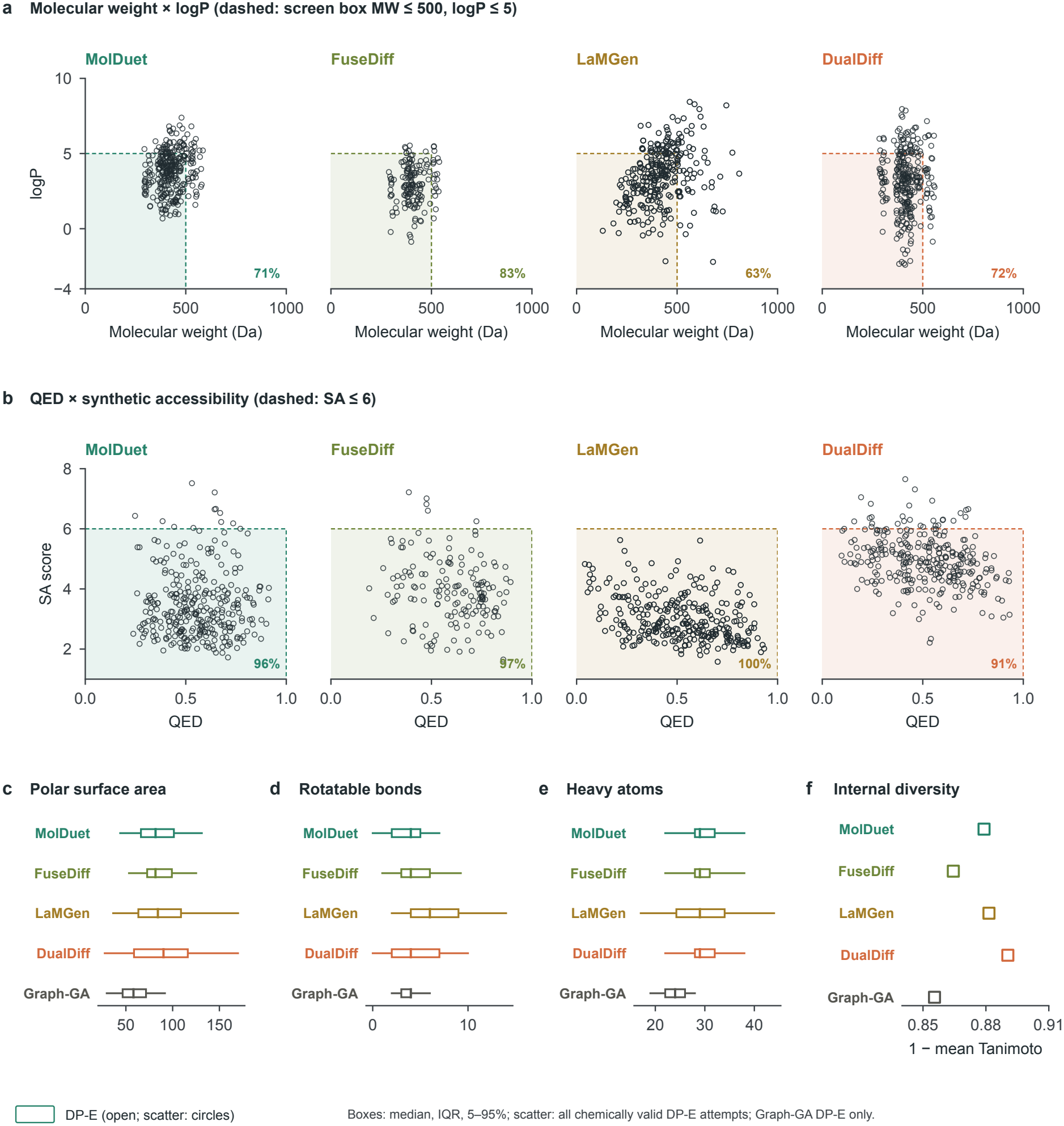
Chemical-property distributions on DP-E. a, Molecular weight against calculated logP for all chemically valid attempts (open circles); the dashed box marks the property-screen region (MW ≤ 500, logP ≤ 5) and the label gives the share of attempts inside it. b, QED against the raw synthetic-accessibility score (SA; lower is better); the dashed line marks SA ≤ 6 and the label gives the share below it. c–e, Topological polar surface area, rotatable-bond count and heavy-atom count; boxes show the median and interquartile range and whiskers the 5th–95th percentiles (open). Each attempt contributes the generated molecular graph once; paired-native methods use branch A, and Graph-GA contributes its 320 selected DP-E candidates. f, Internal diversity on the same all-valid attempt population, one minus the mean over all ordered pairs of Morgan-fingerprint Tanimoto similarities (radius 2, 2,048 bits, without chirality), including self-pairs and retaining duplicate multiplicities (open squares). The horizontal axis in f spans 0.84–0.91.

##### Chemical-space coverage and molecular properties

The molecular pool contains all chemically valid original molecular objects; retention in the pool is independent of redocking success, geometry and stereo completeness. V counts valid attempts (Supplementary Table 5) and K distinct molecular graphs across the panel. Supplementary Fig. 7a–e shows the DP-E property distributions that correspond to Fig. 3 and Supplementary Table 8 on DP-M, and Supplementary Fig. 7f the all-valid-attempt diversity summary. SA uses the recorded molecular object’s potential and assigned stereo information. The property predicate P follows “Evaluation metrics”, and the property column (d) of Supplementary Table 8 applies P and J within one attempt. Graph-GA contributes only the DP-E selected-candidate population.

**Supplementary Table 8a.**
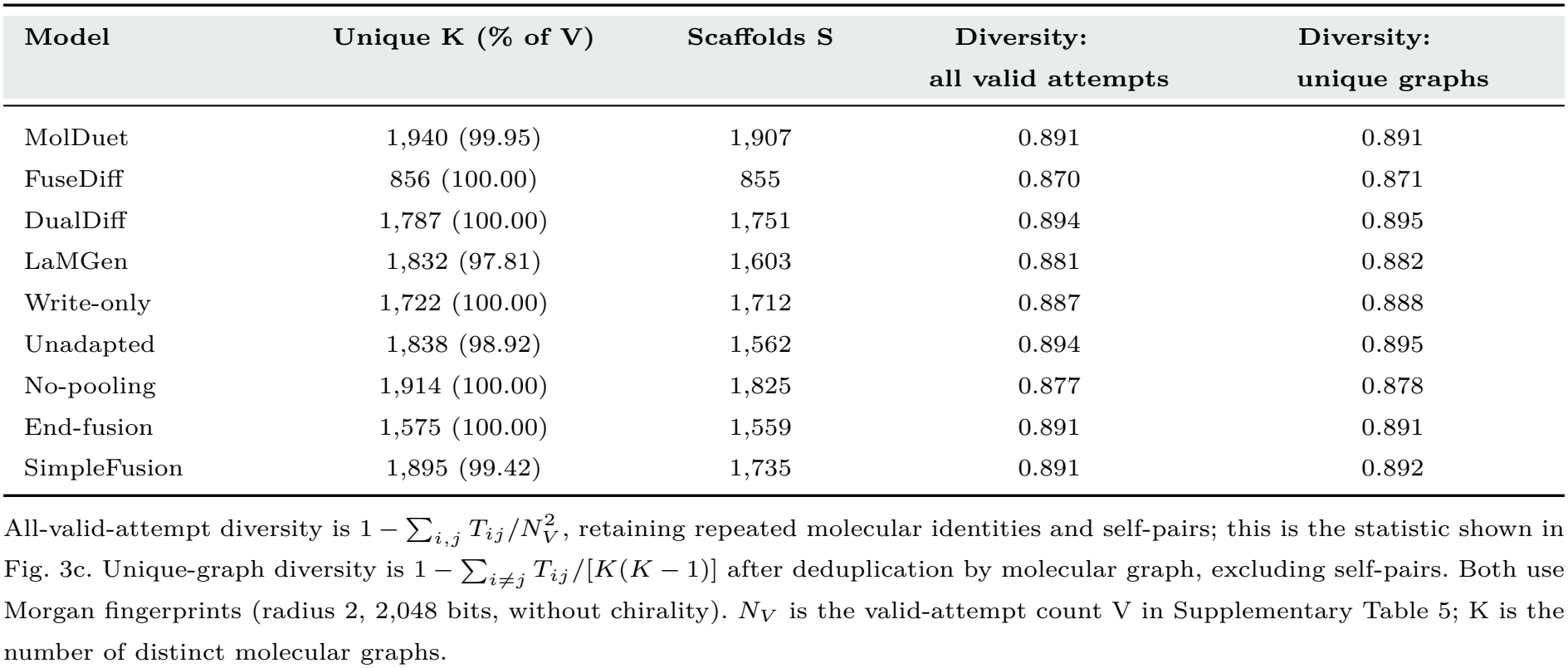
DP-M chemical-space coverage.

| **Model** | **Unique K (% of V)** | **Scaffolds S** | **Diversity:<br>all valid attempts** | **Diversity:<br>unique graphs** |
|---|---|---|---|---|
| MolDuet | 1,940 (99.95) | 1,907 | 0.891 | 0.891 |
| FuseDiff | 856 (100.00) | 855 | 0.870 | 0.871 |
| DualDiff | 1,787 (100.00) | 1,751 | 0.894 | 0.895 |
| LaMGen | 1,832 (97.81) | 1,603 | 0.881 | 0.882 |
| Write-only | 1,722 (100.00) | 1,712 | 0.887 | 0.888 |
| Unadapted | 1,838 (98.92) | 1,562 | 0.894 | 0.895 |
| No-pooling | 1,914 (100.00) | 1,825 | 0.877 | 0.878 |
| End-fusion | 1,575 (100.00) | 1,559 | 0.891 | 0.891 |
| SimpleFusion | 1,895 (99.42) | 1,735 | 0.891 | 0.892 |

All-valid-attempt diversity is 1 − ∑<sub>*i*,*j*</sub> *T*<sub>*ij*</sub>/*N*<sub>*V*</sub><sup>2</sup>, retaining repeated molecular identities and self-pairs; this is the statistic shown in Fig. 3c. Unique-graph diversity is 1 − ∑<sub>*i*≠*j*</sub> *T*<sub>*ij*</sub>/[*K*(*K* − 1)] after deduplication by molecular graph, excluding self-pairs. Both use Morgan fingerprints (radius 2, 2,048 bits, without chirality). *N*<sub>*V*</sub> is the valid-attempt count V in Supplementary Table 5; K is the number of distinct molecular graphs.

**Supplementary Table 8b.** DP-M properties and qualified coverage.

| **Model** | **MW** | **cLogP** | **Rot. bonds** | **SA** | **QED** | **(d) scaffolds** | **Property (d)** |
|---|---|---|---|---|---|---|---|
| MolDuet | 429.2 | 3.659 | 3.70 | 3.995 | 0.541 | 701 | 440 |
| FuseDiff | 442.4 | 3.128 | 5.27 | 4.221 | 0.531 | 10 | 10 |
| DualDiff | 420.5 | 2.625 | 5.36 | 5.096 | 0.475 | — | — |
| LaMGen | 428.5 | 3.709 | 6.57 | 2.980 | 0.519 | N/A | N/A |
| Write-only | 419.4 | 4.199 | 4.39 | 3.336 | 0.518 | 324 | 229 |
| Unadapted | 435.7 | 2.084 | 5.74 | 4.308 | 0.480 | — | — |
| No-pooling | 434.6 | 3.962 | 5.49 | 2.974 | 0.520 | 584 | 375 |
| End-fusion | 419.1 | 4.016 | 4.27 | 3.544 | 0.519 | 267 | 208 |
| SimpleFusion | 430.0 | 2.034 | 4.17 | 4.289 | 0.483 | — | — |

Definitions and denominators follow the molecular-pool rule above. Properties are arithmetic means over all chemically valid attempts. K is reported as a percentage of the valid count V in Supplementary Table 5. Scaffold counts are panel-wide, without recounting scaffolds shared across target pairs; property-qualified (d) candidates remain pair-deduplicated. On DP-M, MolDuet candidates satisfying criterion (c) span 1,256 stereo-agnostic Bemis–Murcko scaffolds, deduplicated across the panel. Source data additionally provide property quantiles.

**Supplementary Table 8c.** DP-E chemical-space coverage.

| **Model** | **Unique K (% of V)** | **Scaffolds S** | **Diversity** |
|---|---|---|---|
| MolDuet | 310 (100.00) | 308 | 0.882 |
| FuseDiff | 156 (100.00) | 156 | 0.870 |
| DualDiff | 293 (100.00) | 290 | 0.894 |
| LaMGen | 290 (99.66) | 268 | 0.885 |
| Graph-GA | 317 (99.06) | 271 | 0.859 |
| Write-only | 275 (100.00) | 273 | 0.884 |
| Unadapted | 311 (99.68) | 291 | 0.892 |
| No-pooling | 310 (100.00) | 302 | 0.873 |
| End-fusion | 236 (100.00) | 235 | 0.886 |
| SimpleFusion | 294 (94.84) | 264 | 0.889 |

**Supplementary Table 8d.**
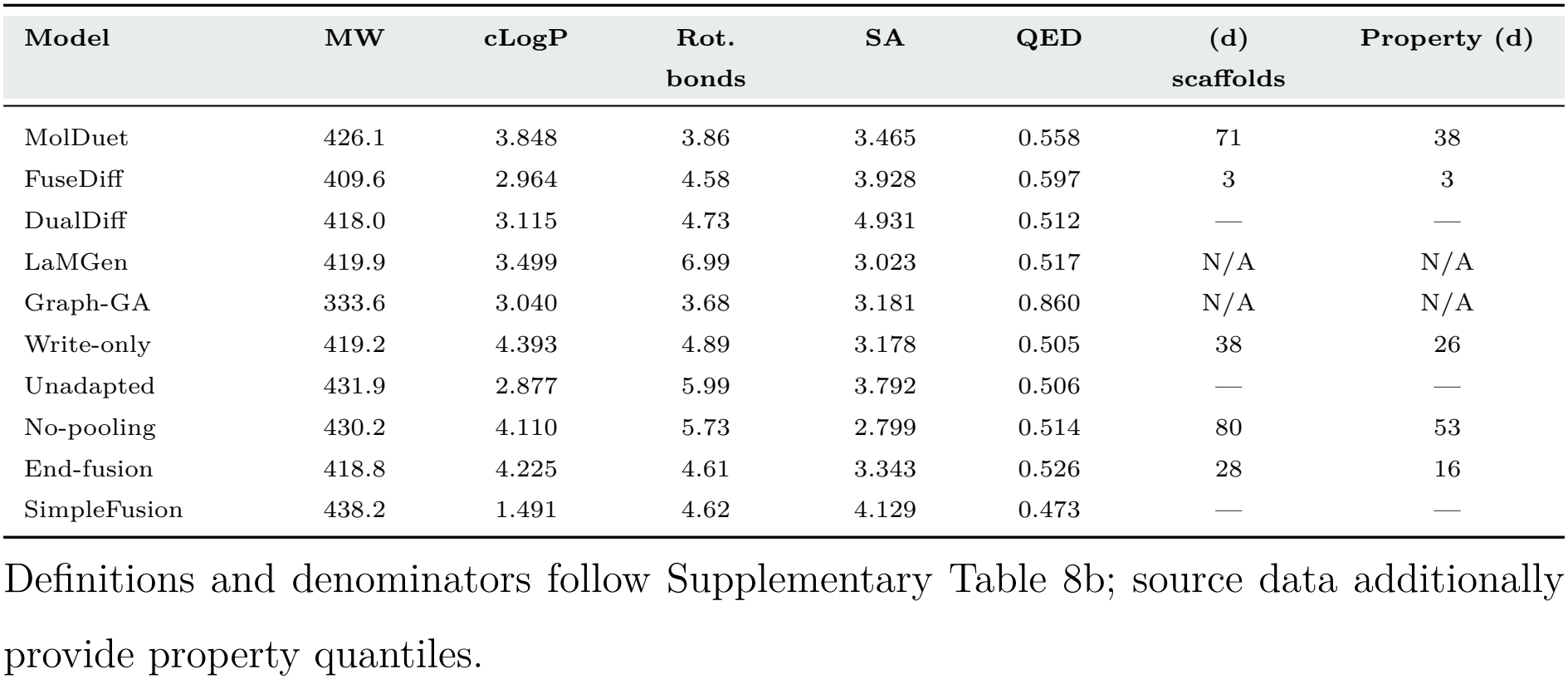
DP-E properties and qualified coverage.

**Supplementary Table 8e.** Additional summaries for LaMGen and Graph-GA.

| **Metric** | **LaMGen, DP-M** | **LaMGen, DP-E** | **Graph-GA, DP-E** |
|---|---|---|---|
| Valid outputs with a reconstructed conformer | 1,868 | 290 | 320 |
| Hit rate per attempt, 95% CI (%) | 19.85–29.20 | 3.13–27.50 | 3.44–40.63 |
| Hit rate per valid molecule, 95% CI (%) | 21.21–31.14 | 3.50–30.14 | 3.44–40.63 |
| Mean MaxVina, 95% CI | −7.448 to −6.809 | −8.006 to −6.959 | −8.651 to −7.799 |
| Median MaxVina | −7.594 | −7.749 | −8.227 |
| Mean TPSA (Å<sup>2</sup>) | 89.02 | 90.79 | 59.88 |
| Mean heavy-atom count | 30.38 | 29.74 | 23.93 |
| Novel molecular graphs | 1,801/1,832 (98.31%) | 288/290 (99.31%) | 317/317 (100.00%) |
| Novel scaffolds | 1,517/1,603 (94.64%) | 252/268 (94.03%) | 266/271 (98.15%) |
| Mean nearest-training similarity | 0.348 | 0.322 | 0.271 |
| Internal diversity, all valid outputs | 0.8813 | 0.8815 | 0.8555 |

Point estimates for validity, dual redocking success, dual hits, hit rates, mean MaxVina, molecular-property means, unique counts and the unique-identity diversity are given in Supplementary Tables 5 and 8a–8d; for Graph-GA, the valid outputs are the 320 selected candidates. The confidence intervals are percentile 95% intervals from 20,000 whole-target-pair bootstrap draws (seed 20261017; 100 DP-M pairs or ten DP-E pairs). MaxVina is in kcal mol<sup>−1</sup> and is summarized over accepted dual redocking results. Molecular properties retain every chemically valid output. Molecular graphs and Bemis–Murcko scaffolds are deduplicated across each panel. Novelty and nearest-training similarity use the MolDuet paired-training ligand reference set; novelty denominators are the unique molecular graphs or unique scaffolds. Diversity definitions follow the Supplementary Methods.

#### Native-pose geometry checks

Geometry checks use RDKit 2024.03.4 and the same evaluation-copy procedure for every method: sanitize, remove stereo annotations, assign stereochemistry from unchanged 3D coordinates with replacement, clean and force stereochemical assignment, and sanitize again. Atom inventory, indexing and coordinates are preserved. G01–G03 use RDKit bounds with 1–5 bounds, van der Waals scaling and triangle smoothing enabled, and macrocycle 1–4 configuration disabled. Bonded distances (G01) and 1–3 distances (G02) must lie in [0.75*L,* 1.25*U*]; remaining heavy-atom distances (G03) must be at least 0.70*L*. G04 aromatic rings and G05 double-bond neighbourhoods require a maximum absolute distance to the least-squares plane of at most 0.25 Å. G05 includes the specified double-bond SMARTS groups and both endpoints plus all adjacent heavy atoms of every supported non-cumulated potential E/Z bond. Unassessable groups have unavailable checks. G06 requires at least one ligand–receptor heavy-atom distance ≤ 5 Å. G07 examines receptor atoms within 6 Å and requires distance divided by the sum of van der Waals radii to be ≥ 0.75. G08 uses the 4.8 Å receptor neighbourhood and requires ShapeTverskyIndex ≤ 0.075 with *α* = 1, *β* = 0, vdwScale=0.8 and ignoreHs=True. Receptor selection retains organic HETATM atoms with PDB residue metadata. It excludes H, Li, Be, Na, Mg, Cl, K, Ca, Mn, Fe, Co, Ni, Cu, Zn, Br, Rb, Mo and Cd; residues HOH, FES, MOS, PO3, PO4, PPK, SO3, SO4 and VO4; and atoms without PDB residue metadata. Validly empty neighbourhoods satisfy the no-clash predicates G07/G08; absence of receptor proximity fails G06. G requires all eight checks on both poses of the same attempt.

**Supplementary Table 9a.** DP-M native geometry failure decomposition.

| **Check** | **FuseDiff** | **MolDuet** |
|---|---|---|
| Bond lengths | 539/856 | 11/1941 |
| Bond angles | 689/856 | 26/1941 |
| Internal clash | 155/856 | 65/1941 |
| Aromatic planarity | 6/856 | 38/1941 |
| Double-bond planarity | 11/852 | 105/1939 |
| Pocket proximity | 0/856 | 0/1941 |
| Minimum receptor distance | 415/856 | 85/1941 |
| Receptor volume overlap | 25/856 | 1/1941 |

Values are attempts failing on either side / attempts with that check assessable on both sides. Failure categories overlap and cannot be added. Invalid or unassessable attempts are not counted as geometry passes and remain recorded in Source Data. This diagnostic is attempt-based; Supplementary Table 5 separately deduplicates qualified candidates.

**Supplementary Table 9b.** DP-E native geometry failure decomposition.

| **Check** | **FuseDiff** | **MolDuet** |
|---|---|---|
| Bond lengths | 87/156 | 4/310 |
| Bond angles | 116/156 | 7/310 |
| Internal clash | 18/156 | 8/310 |
| Aromatic planarity | 1/156 | 7/310 |
| Double-bond planarity | 2/156 | 20/310 |
| Pocket proximity | 0/156 | 0/310 |
| Minimum receptor distance | 80/156 | 5/310 |
| Receptor volume overlap | 1/156 | 0/310 |

Values are attempts failing on either side / attempts with that check assessable on both sides; definitions and conventions as in Supplementary Table 9a.

#### Second DP-E case

Supplementary Fig. 8 shows the TAS2R43/CSR1 case that is described in the main text next to the HAT1/TAS2R46 case of Fig. 5g–j, with the same panel layout; the contact details and stage scores of both cases are shown in Supplementary Fig. 4.

**Supplementary Fig. 8.**
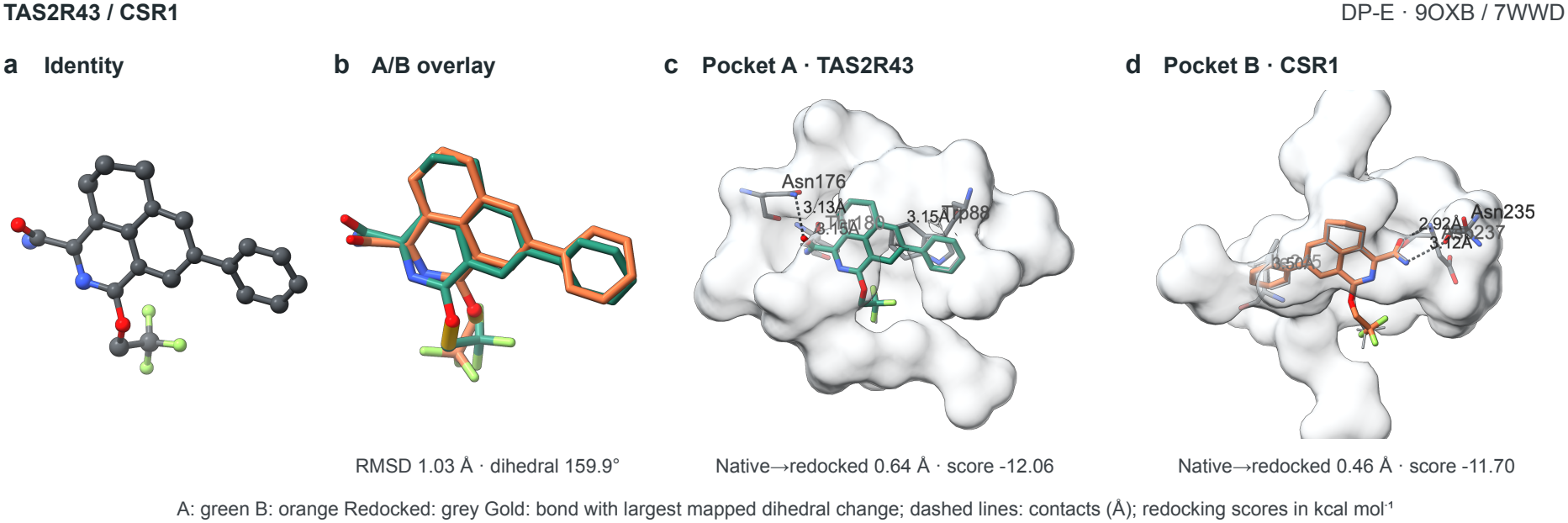
Second DP-E case, TAS2R43/CSR1. a–d, Three-dimensional renderings of the DP-E TAS2R43/CSR1 case (PDB 9OXB/7WWD): the ligand as generated for pocket A (a), the two native conformations superimposed (b; A green, B orange; gold, bond with the largest mapped dihedral change), and each native conformation in its own pocket (c, d). Pockets show the receptor surface of residues within 4 Å of the ligand (translucent), contact residues as sticks, the redocked pose in grey and dashed contact lines with distances in Å. Native-to-redocked RMSD is measured in each receptor frame, and redocking scores are in kcal mol^−1^. The case satisfies the predefined pose-retention and complementary-conformation criteria and illustrates mechanism only.

#### Attempt outcomes, yield versus cost and redocking scores

Supplementary Fig. 9 gives the outcome of all DP-M attempts, the yield per unit cost, the MaxVina distribution and the redocking-score quadrants that define a dual hit, which support the hit rates in Fig. 4b. Per-attempt times are listed in Supplementary Table 3.

**Supplementary Fig. 9.**
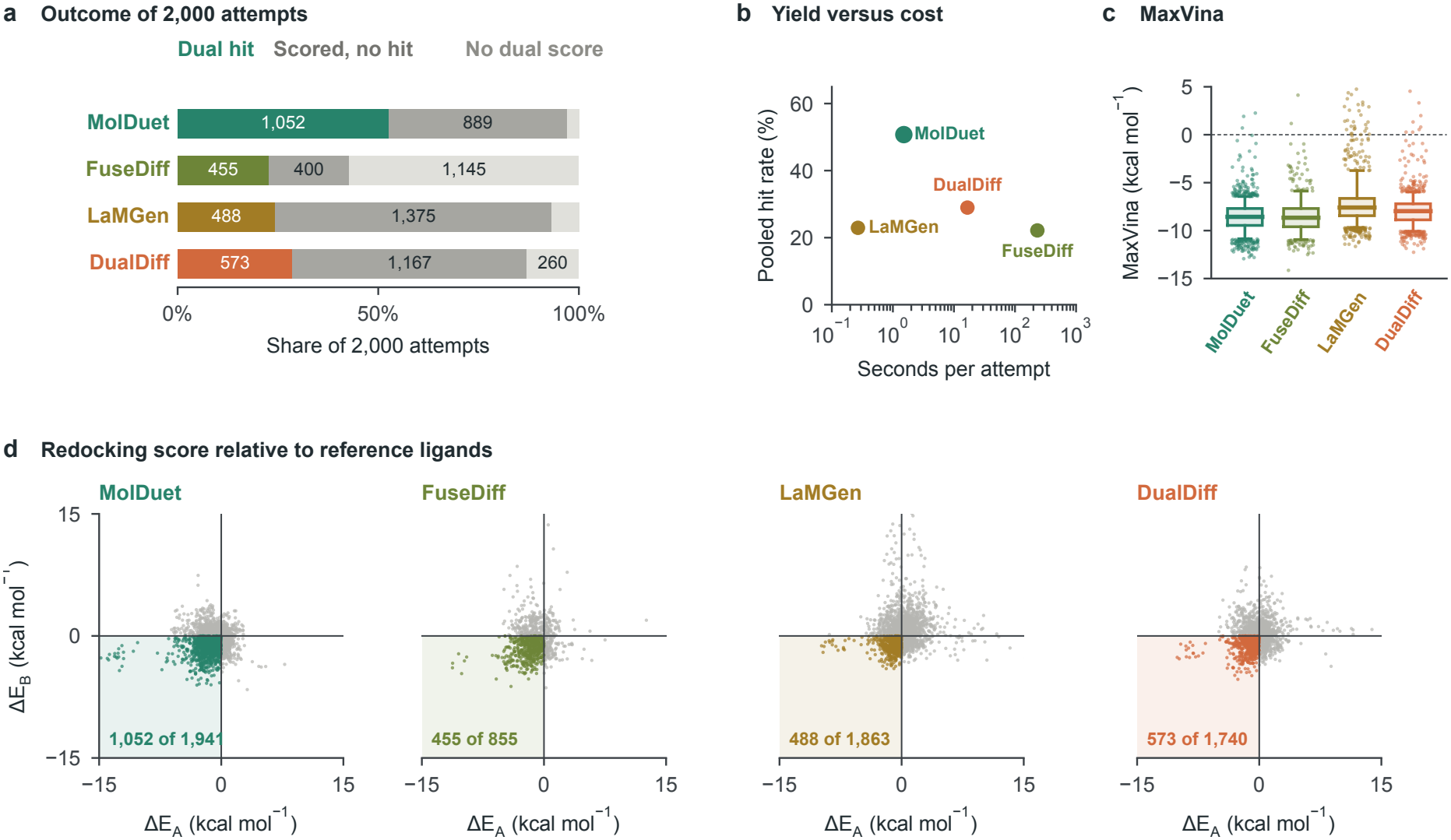
Attempt outcomes, yield versus cost, MaxVina and redocking scores on DP-M. a, Mutually exclusive outcomes of all 2,000 attempts per method (counts shown): dual hits, scored attempts that are not hits, and attempts without an accepted dual redocking score (reconstruction, preparation or docking failures, or MaxVina above +20 kcal mol^−1^). b, Pooled hit rate per attempt across all 2,320 attempts per method (2,000 DP-M and 320 DP-E) against mean generation time per attempt on one RTX 4090 (logarithmic axis). c, Box plots of MaxVina on DP-M for accepted paired redocking scores (MaxVina ≤ +20 kcal mol^−1^); MaxVina is the larger, less favourable, of the two target scores. Twenty-six values outside −15 to +5 kcal mol^−1^ are not displayed. d, Per-attempt redocking differences to the reference ligands, Δ*E_A_* and Δ*E_B_*, for the four methods with identical axes. Shading marks improvement at both targets, and coloured points are dual hits; labels give dual hits out of accepted dual redocking results (1,941, 855, 1,863 and 1,740 for MolDuet, FuseDiff, LaMGen and DualDiff). Axes show −15 to +15 kcal mol^−1^; points outside this range are not displayed.

#### Generated-conformer intramolecular relaxation energy

**Supplementary Table 10a.** DP-M fixed-parameter MMFF94s relaxation.

| **Model** | **Valid<br>poses** | **Retained<br>n** | **Median** | **95th pct.** | **Unconv.<br>H/all** | **Labels<br>U/X/D** |
|---|---|---|---|---|---|---|
| MolDuet | 3,882 | 3,776 | 1.133 | 2.450 | 10/31 | 37/3/20 |
| FuseDiff | 1,712 | 568 | 15.141 | 27.725 | 17/144 | 673/22/389 |
| DualDiff | 3,574 | 732 | 7.445 | 17.566 | 102/308 | 1618/230/819 |
| LaMGen | 1,868 | 1,670 | 2.131 | 22.841 | 22/141 | 41/1/23 |
| Write-only | 3,444 | 3,208 | 1.564 | 451.501 | 9/129 | 39/6/57 |
| Unadapted | 1,858 | 1,752 | 0.987 | 2.678 | 19/57 | 15/2/3 |
| No-pooling | 3,828 | 3,657 | 1.103 | 2.637 | 8/123 | 9/9/12 |
| End-fusion | 3,150 | 2,907 | 1.764 | 591.388 | 8/104 | 43/6/84 |
| SimpleFusion | 3,812 | 3,643 | 0.978 | 2.361 | 25/80 | 30/4/12 |

**Supplementary Table 10b.**
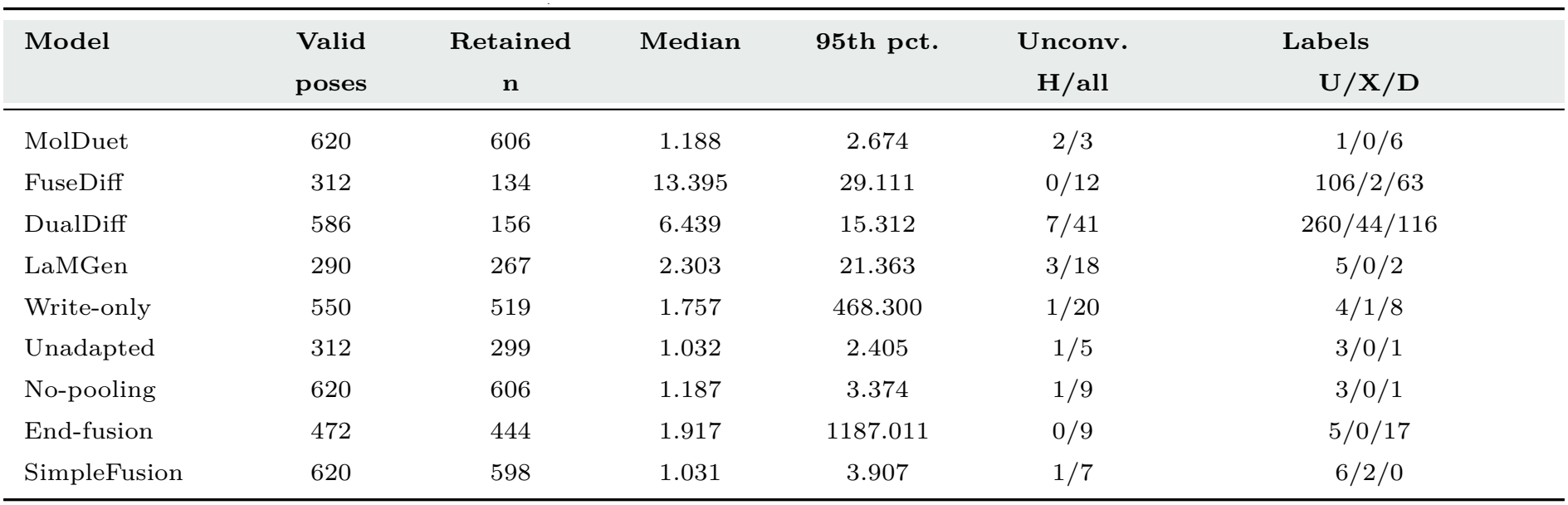
DP-E fixed-parameter MMFF94s relaxation.

| **Model** | **Valid** | **Retained** | **Median** | **95th pct.** | **Unconv.** | **Labels** |
|  | **poses** | **n** |  |  | **H/all** | **U/X/D** |
|---|---|---|---|---|---|---|
| MolDuet | 620 | 606 | 1.188 | 2.674 | 2/3 | 1/0/6 |
| FuseDiff | 312 | 134 | 13.395 | 29.111 | 0/12 | 106/2/63 |
| DualDiff | 586 | 156 | 6.439 | 15.312 | 7/41 | 260/44/116 |
| LaMGen | 290 | 267 | 2.303 | 21.363 | 3/18 | 5/0/2 |
| Write-only | 550 | 519 | 1.757 | 468.300 | 1/20 | 4/1/8 |
| Unadapted | 312 | 299 | 1.032 | 2.405 | 1/5 | 3/0/1 |
| No-pooling | 620 | 606 | 1.187 | 3.374 | 1/9 | 3/0/1 |
| End-fusion | 472 | 444 | 1.917 | 1187.011 | 0/9 | 5/0/17 |
| SimpleFusion | 620 | 598 | 1.031 | 3.907 | 1/7 | 6/2/0 |

Energies are kcal mol^−1^ per heavy atom. LaMGen contributes one generated free conformer per chemically valid, successfully reconstructed attempt (1,868 on DP-M and 290 on DP-E); 1,670 and 267 conformers meet the energy endpoint. Graph-GA selects identities and receives evaluator-prepared conformers, so generated-conformer energy is N/A. LaMGen has three parameter-unavailable conformers on DP-M and none on DP-E. Hydrogens are added without changing native heavy-atom coordinates, followed by at most 200 minimization iterations with heavy atoms fixed and 500 all-atom relaxation iterations. MMFF94s atom types, parameters and indexing remain fixed; the two compared energies are evaluated using the same unrestricted force-field instance. The endpoint is (*E*_H−relaxed_ − *E*_local_)*/N*_HA_. Retention requires convergence of both optimizations, matching complete supported stereo labels and an energy drop ≥ −10^−6^ kcal mol^−1^. The tabulated U/X/D counts distinguish unresolved incomplete labels (U), unsupported stereo classes (X), and complete supported label differences (D). They describe native/local label evidence; non-convergence can overlap these categories. Calculation-unavailable counts for MolDuet, FuseDiff, DualDiff, Write-only, Unadapted, No-pooling, End-fusion and SimpleFusion are 6, 18, 100, 2, 12, 16, 6 and 24 on DP-M, and 2, 0, 6, 0, 3, 0, 0 and 6 on DP-E. Retained/valid poses reports the endpoint’s coverage.

All operations use molecule copies, preserving the native coordinates.

#### Graph-GA baseline settings on DP-E

Graph-GA performs non-neural molecular optimization through graph crossover and mutation. Its initial pool comprises the public ZINC_first_1000.smi molecules distributed with Jensen’s implementation. We sampled 128 distinct prepared identities uniformly without replacement (seed 40000000), using the same initial population across the ten DP-E pairs. Population size was 128, offspring size 25 and mutation probability 0.01. The search minimized

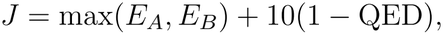

where *E_A_, E_B_* are the two search redocking scores. Each pair received a budget of 512 newly evaluated identities: 128 initial and at most 384 evolved candidates. Initialization or scoring failures consumed a slot; duplicate identities and chemically invalid proposals were resolved before an additional scoring call.

Final selection comprised successfully scored evolved candidates whose canonical non-isomeric SMILES were absent from the entire 1,000-molecule initial pool. Candidates were ordered by ascending *J*, then canonical isomeric SMILES and evaluation index; the first 32 per pair were retained. Search duplicate detection used the retained canonical isomeric identity. Specified stereochemistry was preserved; unspecified units received at most one deterministic seeded assignment, and partially specified identities were retained. The run evaluated 5,120 identities; 3,839 evolved candidates entered the selection pool and 320 were selected.

Selected identities underwent independent final evaluation with ETKDGv3 embedding, MMFF94s minimization (up to 200 iterations), Meeko 0.5.1 preparation with rigid macrocycles, and AutoDock Vina 1.2.7. Embedding and redocking seeds differed from the search seeds. Receptors, box centres and reference-ligand scores matched the DP-E comparison; redocking otherwise followed the Supplementary Methods. Evaluated endpoints were final-output validity, redocking affinity and molecular properties, with the hit-rate denominators defined under “Evaluation metrics”; property means retain all selected valid outputs. Supplementary Table 8e reports the remaining summaries not given in Supplementary Tables 5b, 8c and 8d; Source Data also provide per-pair and candidate-level results.

#### LaMGen baseline settings on DP-M and DP-E

LaMGen conditions autoregressive molecular generation on the two protein sequences. We used its released dual-target checkpoint and tokenizer, with 20 attempts for each of the 100 DP-M pairs and 32 attempts for each of the ten DP-E pairs. Canonical UniProt sequences of at most 1,536 residues were used in full. Longer sequences were represented by the fixed contiguous functional-domain intervals in Supplementary Table 11. These intervals span the indicated catalytic or motor modules, or the L0-containing ABC core, with boundaries mapped to the canonical sequence. This input rule applies to 21 DP-M pairs; all DP-E pairs use full-length sequences. The intervals were fixed before generation. Each protein sequence was encoded separately with ESM-C 6B. The final normalized representations have 2,560 features per position and retain the beginning- and end-of-sequence tokens. The encoder used BF16 computation with FP32 final layer normalization; the resulting features were stored in FP32. For a target pair, the shorter representation was padded with zeros to the length of the longer representation. LaMGen generation used FP32 arithmetic, batch size 1 and full-vocabulary sampling at temperature 1, stopping at the first end token or after 195 new tokens. With zero-based pair index *p* and within-pair attempt index *r*, the generation seeds were 31,000,000 + 100*p* + *r* for DP-M and 32,000,000 + 100*p* + *r* for DP-E. Every scheduled attempt contributes to the attempt denominator. Molecular atom counts follow the generated SMILES.

A single conformer was embedded from each parsed SMILES using RDKit’s EmbedMultipleConfs and the attempt seed. Predicted torsions, in radians, were applied in the rotatable-bond order used by the released LaMGen redocking reconstruction function. The torsion list was padded with zeros when shorter than that order and truncated when longer; molecules with no rotatable bonds retained the embedded conformer. This reconstruction produces one free molecular conformer. Its SDF representation was converted to MOL2 with Open Babel and prepared with AutoDockTools `prepare_ligand4.py -A hydrogens`. The two receptor-specific searches used this conformer with the redocking parameters in the Supplementary Methods. Receptors, box centres, reference-ligand scores and per-side redocking seeds matched the corresponding DP-M or DP-E comparison. Validity, redocking acceptance and the hit-rate denominators follow “Evaluation metrics”. Molecular-property statistics use all chemically valid generated graphs, retaining repeated identities; successful conformer reconstruction and dual redocking evaluation are counted separately. Supplementary Table 8e reports the remaining summaries not given in the Supplementary Methods or Supplementary Tables 5 and 8. Stereochemical agreement, strict dual hit and qualified dual hit are evaluated on pairs of conformations generated before docking. LaMGen reconstructs one conformer per molecule for docking to both targets, so these endpoints are reported as N/A.

**Supplementary Table 11.** Contiguous sequence inputs for the six long DP-M proteins.

| **Target / UniProt** | **Full length** | **Residue interval** | **Input length** | **Retained region** |
|---|---|---|---|---|
| MGAM / O43451 | 2,753 | 87–954 | 868 | N-terminal catalytic subunit |
| CENPE / Q02224 | 2,701 | 1–342 | 342 | Motor-domain construct |
| MTOR / P42345 | 2,549 | 1,376–2,549 | 1,174 | FAT, FRB, kinase and FATC |
| TOP2B / Q02880 | 1,626 | 450–1,206 | 757 | DNA-cleavage core |
| ABCC8 / Q09428 | 1,581 | 196–1,581 | 1,386 | L0 and complete ABC core |
| ABCC9 / O60706 | 1,549 | 194–1,549 | 1,356 | L0 and complete ABC core |

Lengths are amino-acid residue counts; intervals use one-based inclusive canonical UniProt positions. MGAM and TOP2B use canonical intervals mapped from the experimental constructs in PDB 2QMJ and PDB 5GWI. CENPE uses the PDB 1T5C motor construct with the native initiator methionine. MTOR follows the characterized mTOR Δ*N* construct. ABCC8 and ABCC9 retain L0 and the ABC core using the conserved TMD0/L0 boundaries of SUR1 and SUR2, respectively, mapped to the human canonical sequences. The same input interval is used wherever the protein appears in DP-M.

#### Dataset construction

##### DP-M structure sources and pair selection

DP-M structural conditions were extracted from the DualDiff release, with each endpoint identified by its canonical UniProt accession, receptor structure and associated reference ligand. Eligibility required a sanitizable, single-component reference molecule with 20–50 heavy atoms, supported elements, no radicals and finite coordinates, together with compatible source chemistry and specified stereochemistry. Pockets contained complete standard-amino-acid residues with at least one atom strictly within 7 Å of a reference-ligand atom; hydrogens were removed. Eligible pockets contained 140–660 atoms, at least three C*α* atoms and unique native residue identifiers. Ligand–protein contacts within 5 Å were required. The structural checks also assessed reference geometry, severe covalent-scale overlaps and nearby unmodelled non-water hetero components. Protein-chain identity was checked against the assigned UniProt sequence, requiring local identity of at least 90% and at least 80% coverage of the structural chain, a chain length of at least 30 residues and an alignment length of at least min(50, chain length); at least 80% of pocket C*α* atoms had to belong to identity-supported chains.

Training target references comprised 819 targets from the prepared native TRAIN partition and 801 from official FuseDiff TRAIN, giving 998 unique targets. A sequence-graph edge connected two proteins if global identity was at least 30% with at least 80% coverage of both sequences, or local identity was at least 30% over at least 40 aligned residue pairs with at least 50% coverage of the shorter sequence. Candidate–candidate connections were included when identifying components connected to training references. A DP-M pair required at least one endpoint outside every training-connected component. Six pairs satisfied this criterion on both sides and 94 on one side.

After structural and pair-level exclusions, 1,191 structural conditions representing 955 distinct target pairs remained; 329 of these pairs met the sequence-component criterion. Pair selection prioritized additional target coverage, additional sequence-component coverage, reduced reuse of individual targets and reduced reuse of neutral reference-ligand parent identities, in that order. Random ranks generated with seed 20260922 resolved ties. From the full pool of 955 eligible pairs, the construction first selected a 256-pair coverage panel using successive sequence-component, reference-ligand/scaffold, target and pair coverage objectives. Its 98 qualifying sequence-component-unseen pairs were retained, and two further qualifying pairs were selected from the same eligible pool with the same coverage priority. The resulting fixed manifest contains 100 distinct pairs, 93 targets and 101 structural endpoints. Each pair is represented by one structural condition.

#### DP-E endpoint selection and pairing

DP-E endpoints were identified from experimentally resolved protein–ligand structures and retained using target-identity, sequence, structure, receptor-context and pocket checks. The reference material comprised the prepared native TRAIN partition, official FuseDiff TRAIN and the published SPINDR TRAIN snapshot; BindingNet model and template accessions were additionally used for conservative identifier and alias exclusion. Both the canonical sequence and the actual experimental construct were checked. Sequence alignments used BLOSUM62 with gap-open and gap-extension penalties of −10 and −0.5. An endpoint was excluded for global identity ≥30% and coverage ≥80% on both sides, or local identity ≥30%, at least 40 aligned residue pairs and coverage ≥50% of the shorter sequence. Sequence identity included gap columns in its denominator, and coverage used the original sequence lengths.

The retained 7-Å pockets were compared with the training-pocket reference collection. A pocket match required sequence identity ≥50%, query coverage ≥80%, at least three matched C*α* atoms and proper-rotation Kabsch RMSD ≤2 Å. The first 20 distinct canonical targets satisfying the full retention procedure formed the endpoint set. A fixed deterministic endpoint ordering followed by adjacent pairing yielded ten disjoint pairs; A/B order within a pair followed ascending canonical UniProt accession. This assignment was fixed before generation or docking. The deposited ligand instance supplied the reference chemical identity and pocket definition, with reference redocking scores obtained using the common reference-preparation and docking protocol. Supplementary Table 12 lists the resulting structures and reference ligands.

**Supplementary Table 12.** Experimental structures and reference ligands in DP-E.

| **Pair / side** | **Target / UniProt** | **Organism** | **PDB / pocket chains** | **Reference ligand (CCD)** | **Source** |
|---|---|---|---|---|---|
| 00/A | KCNC1 (Kv3.1)<br>P48547 | *H. sapiens* | 8QUD<br>A, B | AUT5<br>(WY0) | [36] |
| 00/B | PORCN<br>Q9H237 | *H. sapiens* | 7URD<br>A | LGK974<br>(O50) | [37] |
| 01/A | HAT1<br>O14929 | *H. sapiens* | 9MJG<br>A | XS380871<br>(A1BLX) | [38] |
| 01/B | TAS2R46<br>P59540 | *H. sapiens* | 9W0U<br>R | Tangeretin<br>(A1EUI) | [39] |
| 02/A | TAS2R43<br>P59537 | *H. sapiens* | 9OXB<br>R | Aristolochic acid I<br>(GOQ) | [40] |
| 02/B | CSR1 (Sfh2)<br>Q06705 | *S. cerevisiae* | 7WWD<br>A | Squalene<br>(SQL) | [41] |
| 03/A | THS2<br>A0A2U9GGW3 | *P. somniferum* | 6KA2<br>A | Thebaine<br>(D4R) | [42] |
| 03/B | Chalcone isomerase<br>B7FJK3 | *M. truncatula* | 38KF<br>A | Phloretin<br>(G50) | [43] |
| 04/A | URE2<br>P23202 | *S. cerevisiae* | 1K0C<br>A, B | S-p-nitrobenzylglutathione<br>(GTB) | [44] |
| 04/B | PYL1<br>Q8VZS8 | *A. thaliana* | 9J6I<br>A, B | DBSA<br>(H9X) | [45] |
| 05/A | UNC119B<br>Q8C4B4 | *M. musculus* | 9ODX<br>A | N-acetyl-S-geranylgeranyl-L-cysteine<br>(A1CA2) | [46] |
| 05/B | KLHDC2<br>Q9Y2U9 | *H. sapiens* | 8SGE<br>A | KDRLKZ-1<br>(ZWS) | [47] |
| 06/A | PYR1<br>O49686 | *A. thaliana* | 5UR6<br>A | Cyanabactin<br>(8KM) | [48] |
| 06/B | THI4<br>P32318 | *S. cerevisiae* | 4Y4L<br>A | Glycine-imine intermediate<br>(48N) | [49] |
| 07/A | aCRY<br>A8J8W0 | *C. reinhardtii* | 6FN2<br>A | 8-Hydroxydeazaflavin<br>(HDF) | [50] |
| 07/B | NUDT7<br>P0C024 | *H. sapiens* | 5QHF<br>A | NUOOA000301a<br>(H1G) | [51] |
| 08/A | CTPS2<br>P70303 | *M. musculus* | 7MIU<br>D | R80<br>(ZG4) | [52] |
| 08/B | METTL9<br>Q9H1A3 | *H. sapiens* | 9VPQ<br>A | Compound 15k<br>(A1ES7) | [53] |
| 09/A | GSY2<br>P27472 | *S. cerevisiae* | 6U77<br>A | H23<br>(VMC) | [54] |
| 09/B | AgmNAT<br>Q9W469 | *D. melanogaster* | 7CIX<br>A | Coenzyme A<br>(COA) | [55] |

Each row identifies one experimental endpoint. Pocket chains are the author chain identifiers contributing atoms to the retained 7-Å pocket. Organisms are H. sapiens, Homo sapiens; M. musculus, Mus musculus; S. cerevisiae, Saccharomyces cerevisiae; A. thaliana, Arabidopsis thaliana; P. somniferum, Papaver somniferum; M. truncatula, Medicago truncatula; C. reinhardtii, Chlamydomonas reinhardtii; and D. melanogaster, Drosophila melanogaster. Structures were used as deposited experimental constructs, including THI4 C205S (4Y4L) and AgmNAT S171A (7CIX). The selected 7MIU structure contains mouse CTPS2. The panel composition and resolution range are given in the main Methods. Bound reference ligands include modulators, inhibitors, products, intermediates, cofactors and cargo analogues. They define the corresponding pocket and reference chemical identity for the common redocking evaluation. Structure-deposition records are cited for 5QHF and 7CIX; the NUDT7 Target Enabling Package provides additional experimental context for 5QHF.[56]
**Selected ligand instances.** Each entry gives PDB, CCD, author chain/residue and mmCIF label\_asym\_id, respectively.
8QUD: WY0, A/601, E; 7URD: O50, A/501, E; 9MJG: A1BLX, A/401, I; 9W0U: A1EUI, R/401, E; 9OXB: GOQ, R/501, F; 7WWD: SQL, A/501, B; 6KA2: D4R, A/200, E; 38KF: G50, A/301, I; 1K0C: GTB, A/355, E; 9J6I: H9X, B/201, C; 9ODX: A1CA2, A/301, B; 8SGE: ZWS, A/406, H; 5UR6: 8KM, A/207, H; 4Y4L: 48N, A/401, E; 6FN2: HDF, A/602, C; 5QHF: H1G, A/305, F; 7MIU: ZG4, D/602, F; 9VPQ: A1ES7, A/401, E; 6U77: VMC, A/902, F; 7CIX: COA, A/301, B.

**Supplementary Table 13.** Model architecture and training settings.

| **Architecture** |  |
|---|---|
| Pretrained backbone | FLOWR.ROOT, 12 decoder layers |
| Native feature widths (node / edge) | 384 / 128 |
| Shared-state widths (node / edge) | 128 / 64 |
| Categorical vocabulary (atom / charge / bond) | 15 / 8 / 5 tokens; padding excluded from admissible active-atom and charge support |
| Node initializer | Atom and charge features plus 16 sinusoidal time features (sin/cos, *j* = 0–7); 39 → 128 → 128 MLP |
| Edge initializer | Five bond channels plus the sum and absolute difference of endpoint states; 261 → 128 → 64 MLP |
| MLP activation | SiLU |
| Adapter insertion | After decoder layers 3, 6 and 9; final write after layer 12 |
| Adapter parameters | 510,850 per depth; 1,532,550 across the three depths |
| Added modules (adapters, state initialization, final write, graph head) | 2,530,402 (2.53 M), 7.85% of the pretrained backbone |
| Read and gate initialization | Read output layers zero; gate weights and biases zero (initial gate 0.5); zero net exchange |
| Weight sharing | A/B share adapter weights within each depth; depths are separate |
| Output heads | Common graph head (atom, charge and bond logits); branch-specific coordinate heads |
| Head initialization | Fusion output layers zero; final node normalization and classification heads copied from the pretrained decoder and then learned independently |
| Shared-state reset | Reinitialized for each forward evaluation; carried across decoder depth, not across sampler steps |
| **Training and sampling** |  |
| Paired alignment | Shared Hungarian permutation |
| Time sampling | Beta(1.8, 1) |
| Interpolation | Linear coordinates; native categorical unmasking |
| Coordinate noise scale | 0.3 |
| Self-conditioning probability | 0.5 |
| Validation | *t* = 0.9, without added coordinate noise |
| Loss weights | Atom, charge and bond cross-entropy 1, 2 and 3; coordinates 3; bond lengths 5; bond angles 10 (Huber *δ* = 0.5); ligand–pocket distances 10 |
| Initial optimization | 12,000 steps; added modules only |
| Joint fine-tuning | 18,000 steps; added modules and decoder layers 10–12 with the final normalization, coordinate and chemical readout and bond-refinement modules; initialized from the initial-phase EMA; lower learning rate for pretrained parameters |
| Optimizer | AdamW; gradient clipping; warm-up followed by cosine learning-rate decay; EMA |
| Sampling | 100 Euler updates followed by a final endpoint prediction |

Values specify the evaluated FLOWR.ROOT implementation. Complete optimization settings, random seeds and validation schedules are provided in the reproducibility materials.

## Notes

### Competing Interest Statement

The authors have declared no competing interest.

## References

[1] Engelman, J. et al. MET amplification leads to gefitinib resistance in lung cancer by activating ERBB3 signaling. Science 316, 1039–1043 (2007). 10.1126/science.1141478.

[2] Geyer, C. et al. Lapatinib plus capecitabine for HER2-positive advanced breast cancer. N. Engl. J. Med. 355, 2733–2743 (2006). 10.1056/NEJMoa064320.

[3] Brunst, S. et al. Systematic assessment of fragment identification for multitarget drug design. ChemMedChem 16, 1088–1092 (2021). 10.1002/cmdc.202000858.

[4] Lembo, V. & Bottegoni, G. Systematic investigation of dual-target-directed ligands. J. Med. Chem. 67, 10374–10385 (2024). 10.1021/acs.jmedchem.4c00838.

[5] Munson, B. et al. De novo generation of multi-target compounds using deep generative chemistry. Nat. Commun. 15, 3636 (2024). 10.1038/s41467-024-47120-y.

[6] Hoogeboom, E., Satorras, V., Vignac, C. & Welling, M. Equivariant diffusion for molecule generation in 3D. Proc. 39th Int. Conf. Mach. Learn. 162, 8867–8887 (2022). https://proceedings.mlr.press/v162/hoogeboom22a.html.

[7] Guan, J., et al. 3D equivariant diffusion for target-aware molecule generation and affinity prediction. Proc. Int. Conf. Learn. Represent. (2023). https://arxiv.org/abs/2303.03543.

[8] Guan, J., et al. DecompDiff: Diffusion models with decomposed priors for structure-based drug design. Proc. 40th Int. Conf. Mach. Learn. 202, 11827–11846 (2023). https://proceedings.mlr.press/v202/guan23a.html.

[9] Cremer, J. et al. FLOWR: flow matching for structure-aware de novo, interaction- and fragment-based ligand generation. Nat. Comput. Sci. 6, 565–574 (2026). 10.1038/s43588-026-00998-8.

[10] Zhou, X. et al. Reprogramming pretrained target-specific diffusion models for dual-target drug design. Adv. Neural Inf. Process. Syst. 37, 87255–87281 (2024). https://arxiv.org/abs/2410.20688.

[11] Zhou, J., Tu, S. & Xu, L. Fused Bayesian flow networks for dual-target molecular design. Preprint at https://arxiv.org/abs/2608.01007 (2026).

[12] Wu, J., Qiao, A., Wang, Z., Wei, Z. & Chen, S. FuseDiff: Symmetry-preserving joint diffusion for dual-target structure-based drug design. Proc. 32nd ACM SIGKDD Conf. Knowl. Discov. Data Min. 12432–12443 (2026). 10.1145/3770855.3819050.

[13] Cremer, J. et al. FLOWR.ROOT – a flow matching-based foundation model for joint multi-purpose structure-aware 3D ligand generation and affinity prediction. Nat. Commun. 17, 5883 (2026). 10.1038/s41467-026-74130-9.

[14] Su, Q. et al. LaMGen: LLM-based 3D molecular generation for multi-target drug design. Nat. Commun. 17, 5091 (2026). 10.1038/s41467-026-71737-w.

[15] Jensen, J. A graph-based genetic algorithm and generative model/Monte Carlo tree search for the exploration of chemical space. Chem. Sci. 10, 3567–3572 (2019). 10.1039/C8SC05372C.

[16] Zhu, H., Li, X., Chen, B. & Huang, N. Augmented BindingNet dataset for enhanced ligand binding pose predictions using deep learning. npj Drug Discov. 2, 1 (2025). 10.1038/s44386-024-00003-0.

[17] Berman, H. et al. The Protein Data Bank. Nucleic Acids Res. 28, 235–242 (2000). 10.1093/nar/28.1.235.

[18] Irwin, R., Tibo, A., Janet, J. & Olsson, S. SemlaFlow – efficient 3D molecular generation with latent attention and equivariant flow matching. Proc. 28th Int. Conf. Artif. Intell. Stat. 258, 3772–3780 (2025). https://proceedings.mlr.press/v258/irwin25a.html.

[19] Lipman, Y., Chen, R., Ben-Hamu, H., Nickel, M. & Le, M. Flow matching for generative modeling. Proc. Int. Conf. Learn. Represent. (2023). https://openreview.net/forum?id=PqvMRDCJT9t.

[20] Houlsby, N., et al. Parameter-efficient transfer learning for NLP. Proc. 36th Int. Conf. Mach. Learn. 97, 2790–2799 (2019). https://proceedings.mlr.press/v97/houlsby19a.html.

[21] Kuhn, H. The Hungarian method for the assignment problem. Nav. Res. Logist. Q. 2, 83–97 (1955). 10.1002/nav.3800020109.

[22] Loshchilov, I. & Hutter, F. Decoupled weight decay regularization. Proc. Int. Conf. Learn. Represent. (2019). https://arxiv.org/abs/1711.05101.

[23] ESM Team. ESM Cambrian: Revealing the mysteries of proteins with unsupervised learning. EvolutionaryScale website (4 December 2024). https://www.evolutionaryscale.ai/blog/esm-cambrian.

[24] Trott, O. & Olson, A. AutoDock Vina: Improving the speed and accuracy of docking with a new scoring function, efficient optimization, and multithreading. J. Comput. Chem. 31, 455–461 (2010). 10.1002/jcc.21334.

[25] Eberhardt, J., Santos-Martins, D., Tillack, A. & Forli, S. AutoDock Vina 1.2.0: New docking methods, expanded force field, and Python bindings. J. Chem. Inf. Model. 61, 3891–3898 (2021). 10.1021/acs.jcim.1c00203.

[26] Wang, S., Witek, J., Landrum, G. & Riniker, S. Improving conformer generation for small rings and macrocycles based on distance geometry and experimental torsional-angle preferences. J. Chem. Inf. Model. 60, 2044–2058 (2020). 10.1021/acs.jcim.0c00025.

[27] Halgren, T. MMFF VII. Characterization of MMFF94, MMFF94s, and other widely available force fields for conformational energies and for intermolecular-interaction energies and geometries. J. Comput. Chem. 20, 730–748 (1999). 10.1002/(SICI)1096-987X(199905)20:7<730::AID-JCC8>3.0.CO;2-T.

[28] O’Boyle, N. et al. Open Babel: An open chemical toolbox. J. Cheminform. 3, 33 (2011). 10.1186/1758-2946-3-33.

[29] Morris, G. et al. AutoDock4 and AutoDockTools4: Automated docking with selective receptor flexibility. J. Comput. Chem. 30, 2785–2791 (2009). 10.1002/jcc.21256.

[30] RDKit. RDKit: Open-source cheminformatics. Version 2024.03.4 (2024). https://www.rdkit.org.

[31] Buttenschoen, M., Morris, G. & Deane, C. PoseBusters: AI-based docking methods fail to generate physically valid poses or generalise to novel sequences. Chem. Sci. 15, 3130–3139 (2024). 10.1039/D3SC04185A.

[32] Bemis, G. & Murcko, M. The properties of known drugs. 1. Molecular frameworks. J. Med. Chem. 39, 2887–2893 (1996). 10.1021/jm9602928.

[33] RDKit. rdkit.Chem.rdFingerprintGenerator module. RDKit documentation. https://www.rdkit.org/docs/source/rdkit.Chem.rdFingerprintGenerator.html. Accessed 13 November 2026.

[34] Ertl, P. & Schuffenhauer, A. Estimation of synthetic accessibility score of drug-like molecules based on molecular complexity and fragment contributions. J. Cheminform. 1, 8 (2009). 10.1186/1758-2946-1-8.

[35] Santos-Martins, D. et al. Meeko: Molecule parametrization and software interoperability for docking and beyond. J. Chem. Inf. Model. 65, 13045–13050 (2025). 10.1021/acs.jcim.5c02271.

[36] Liang, Q. et al. The binding and mechanism of a positive allosteric modulator of Kv3 channels. Nat. Commun. 15, 2533 (2024). 10.1038/s41467-024-46813-8.

[37] Liu, Y. et al. Mechanisms and inhibition of porcupine-mediated Wnt acylation. Nature 607, 816–822 (2022). 10.1038/s41586-022-04952-2.

[38] Wang, X. et al. Enantioselective protein affinity selection mass spectrometry (E-ASMS). Nat. Commun. 17, 651 (2026). 10.1038/s41467-025-67403-2.

[39] Tan, Q. et al. Ligand binding modes of the bitter taste receptor T2R14 and T2R46. Nat. Struct. Mol. Biol. 33, 691–700 (2026). 10.1038/s41594-026-01786-8.

[40] Kim, Y., Gumpper, R., Zhuang, Y., Dror, R. & Roth, B. Structural insights into coffee bitter taste perception by TAS2R43 receptor. Nat. Struct. Mol. Biol. 33, 701–710 (2026). 10.1038/s41594-026-01776-w.

[41] Chen, L., Tan, L. & Im, Y. Structural basis of ligand recognition and transport by Sfh2, a yeast phosphatidylinositol transfer protein of the Sec14 superfamily. Acta Crystallogr. D Struct. Biol. 78, 853–864 (2022). 10.1107/S2059798322005666.

[42] Chen, C. et al. Structural insights into thebaine synthase 2 catalysis. Biochem. Biophys. Res. Commun. 529, 156–161 (2020). 10.1016/j.bbrc.2020.05.199.

[43] Burke, J. et al. Snapshots from the catalytic landscape of chalcone isomerase. Plant Direct 10, e70200 (2026). 10.1002/pld3.70200.

[44] Bousset, L., Belrhali, H., Melki, R. & Morera, S. Crystal structures of the yeast prion Ure2p functional region in complex with glutathione and related compounds. Biochemistry 40, 13564–13573 (2001). 10.1021/bi011007b.

[45] Wang, Z. et al. Stabilization of dimeric PYR/PYL/RCAR family members relieves abscisic acid-induced inhibition of seed germination. Nat. Commun. 15, 8077 (2024). 10.1038/s41467-024-52426-y.

[46] Mittal, A., Buscaglia, P., Srivastava, D., Artemyev, N. & Sebag, J. Inhibition of Unc119b improves insulin sensitivity through potentiation of Rac1 activation in skeletal muscle and brown adipose tissue. Mol. Metab. 100, 102230 (2025). 10.1016/j.molmet.2025.102230.

[47] Hickey, C. et al. Co-opting the E3 ligase KLHDC2 for targeted protein degradation by small molecules. Nat. Struct. Mol. Biol. 31, 311–322 (2024). 10.1038/s41594-023-01146-w.

[48] Vaidya, A. et al. A rationally designed agonist defines subfamily IIIA abscisic acid receptors as critical targets for manipulating transpiration. ACS Chem. Biol. 12, 2842–2848 (2017). 10.1021/acschembio.7b00650.

[49] Zhang, X., Eser, B., Chanani, P., Begley, T. & Ealick, S. Structural basis for iron-mediated sulfur transfer in archael and yeast thiazole synthases. Biochemistry 55, 1826–1838 (2016). 10.1021/acs.biochem.6b00030.

[50] Franz, S. et al. Structure of the bifunctional cryptochrome aCRY from *Chlamydomonas reinhardtii*. Nucleic Acids Res. 46, 8010–8022 (2018). 10.1093/nar/gky621.

[51] Krojer, T. et al. Crystal structure of NUDT7 in complex with NUOOA000301a. Protein Data Bank, entry 5QHF (2019). 10.2210/pdb5QHF/pdb.

[52] Lynch, E., et al. Structural basis for isoform-specific inhibition of human CTPS1. Proc. Natl Acad. Sci. USA 118, e2107968118 (2021). 10.1073/pnas. 2107968118.

[53] Yao, R., et al. Discovery of a potent and selective cell-active inhibitor of histidine-N1 methyltransferase METTL9. Angew. Chem. Int. Ed. 65, e3642560 (2026). 10.1002/anie.3642560.

[54] Tang, B. et al. Discovery and development of small-molecule inhibitors of glycogen synthase. J. Med. Chem. 63, 3538–3551 (2020). 10.1021/acs.jmedchem.9b01851.

[55] Chen, J., Hu, I., Wu, C. & Lyu, P. Crystal structure of agmatine N-acetyltransferase mutant S171A in complex with CoA. Protein Data Bank, entry 7CIX (2021). 10.2210/pdb7CIX/pdb.

[56] Velupillai, S. et al. Human peroxisomal coenzyme A diphosphatase (NUDT7): A target enabling package. Zenodo (2018). 10.5281/zenodo.1343363.

